# Species tree imbalance can influence the relative performance of reconstruction methods

**DOI:** 10.64898/2026.12.19.775517

**Authors:** Yunzhuo Liu, Wesley C. Demontigny, Seyed Mohammad Saleh Ghaemi, Stratis Aloimonos, Jenan El-Hifnawi, Erin K. Molloy

## Abstract

Incomplete lineage sorting is a hallmark of rapid radiations and has motivated the development of coalescent-based methods for species tree estimation. Simulations are the gold standard for evaluating new methods, as the ground truth is unknown for biological datasets, and it can be difficult to disentangle incomplete lineage sorting from gene tree estimation error. Although most prior studies have relied on species trees generated under the Yule model, we show that this model fails to capture the extent of species tree imbalance observed in recent phylogenomic studies. To address this limitation, we develop a simulation protocol for systematically varying species tree imbalance and use it to benchmark state-of-the-art reconstruction methods, including weighted ASTRAL, CASTER, and partitioned concatenation with IQ-TREE2. Under baseline simulation conditions, in which all simulation parameters other than tree imbalance were held constant, greater species tree imbalance led to shorter internal branches, increasing both incomplete lineage sorting and gene tree estimation error and, consequently, species tree estimation error. To disentangle these effects, we modified the simulation parameters to reverse the correlation between tree imbalance with incomplete lineage sorting and gene tree estimation error; as a result, species tree estimation error decreased with increasing tree imbalance for all methods except CASTER. Under the most imbalanced model condition, CASTER exhibited the highest error and was biased towards more balanced trees, whereas concatenation achieved the lowest error, although this trend was less pronounced in the absence of substitution rate variation. On multi-locus datasets, CASTER produced trees that were more balanced than the concatenation reference, consistent with simulations. Moreover, the CASTER-trees were more topologically discordant with the concatenation reference than those produced by summary methods. Overall, our study demonstrates the importance of accounting for tree shape in method benchmarking and provides a simulation protocol and data resource to support such efforts.

## Background

Much of what we know about the strengths and weaknesses of phylogenetic methods comes from simulation studies, which have guided both their development and use. Landmark simulation studies demonstrated fundamental limitations of concatenated maximum likelihood analyses in the presence of incomplete lineage sorting (ILS) nearly two decades ago (Edwards et al., 2007; Kubatko and Degnan, 2007). The wave of method development that followed led to diverse techniques from gene tree summary methods (Kubatko et al., 2009; Liu et al., 2010; Mirarab et al., 2014) to site-based coalescent methods (Bryant et al., 2012; Chifman and Kubatko, 2014), in addition to methods for joint estimation of gene trees and species trees (Liu, 2008; Heled and Drummond, 2010). Subsequent simulation studies revealed the impact of gene tree estimation error (GTEE) on the relative performance of summary methods and concatenation (Mirarab and Warnow, 2015; Molloy and Warnow, 2017), motivating further advances, such as weighted ASTRAL (Zhang and Mirarab, 2022) and CASTER (Zhang et al., 2025b). Despite extensive efforts to characterize the performance of phylogenomic methods across a broad range of conditions (e.g., Leaché and Rannala, 2011; Chou et al., 2015; Xi et al., 2015, 2016; Nute et al., 2018), one dimension of benchmarking has received little attention: the *shape* of species trees.

Tree shape describes the branching structure of a rooted phylogeny independent of its taxon labels. In highly balanced trees, branching events divide taxa into clades of similar size, whereas in highly imbalanced trees, repeated asymmetric splits produce a ladder-like structure (Rohlf and Fisher, 1968). Tree imbalance has long been studied in the context of macroevolution, particularly in assessing the adequacy of evolutionary models (Mooers and Heard, 1997) and understanding diversification dynamics (Blum and François, 2006) (also see Steel, 2025 for implications for phylogenetic diversity). Numerous indices, recently reviewed by Fischer et al. (2023), have been developed to quantify tree shape, including the widely used Sackin and Colless imbalance indices (Sackin, 1972; Colless, 1982).

The relationship between tree shape and the accuracy of phylogenetic methods has been studied for decades (e.g., Rohlf et al., 1990). Huelsenbeck and Kirkpatrick (1996), in particular, investigated whether phylogenetic methods produced systematically biased estimates of tree shape, finding that maximum parsimony, maximum likelihood, and distance-based methods tended to produce *more imbalanced* trees in simulations than the ground truth. More recently, Pouyet et al. (2026) studied a related question in the context of ancestral recombination graphs, finding that the accuracy of reconstructed gene genealogies decreased with increasing tree imbalance.

The transition from phylogenetics to phylogenomics introduces additional complexities in the relationship between tree shape and reconstruction accuracy. Under the multispecies coalescent (MSC) (Pamilo and Nei, 1988), which models ILS, species tree shape and branch lengths in coalescent units jointly influence the timing of coalescent events, with implications for both the extent of gene tree discordance (Degnan and Rosenberg, 2006) as well as the timing between coalescent events, which, in turn, affects the amount of phylogenetic signal available per locus. Thus, tree imbalance is expected to make species tree reconstruction more difficult, although the extent to which species tree shape influences the absolute and relative performance of modern species tree estimation methods has yet to be characterized.

One issue is that the Yule model remains a common choice for generating species trees in simulation studies, in part because of its implementation in the widely used software SimPhy (Mallo et al., 2015). The primary benchmarks used in presenting ASTRAL-II (Mirarab and Warnow, 2015), ASTRAL-III (Zhang et al., 2018), weighted ASTRAL/ASTER (Zhang and Mirarab, 2022), and CASTER (Zhang et al., 2025b) are all based on Yule-generated species trees. However, the Yule model, under which all extant lineages have the same instantaneous speciation rate, generates more balanced trees than other models of diversification (Kersting et al., 2025). Imbalanced species trees may occur in rapid radiations, for example gallopheasants (Meiklejohn et al., 2016). Moreover, prior studies have shown that empirical phylogenies tend to be substantially more imbalanced than expected under the Yule model (Mooers and Heard, 1997; Blum and François, 2006; Stadler et al., 2016).

Here, we revisit the longstanding question of how tree shape affects phylogenetic inference in the context of multilocus data. We first show that species trees generated under the Yule model tend to be substantially more balanced than those reported in recent phylogenomic studies. To investigate the implications of this discrepancy on our understanding of method performance, we introduce a tree simulation protocol in which rooted tree topologies are generated under the Ford’s *α* model and binned based on tree imbalance. Branch lengths are subsequently sampled under the Yule model conditioned on the fixed topology and height to ensure comparable divergence times across tree shape model conditions. Through extensive coalescent simulations, we demonstrate that species tree imbalance can alter both the absolute and relative performance of state-of-the-art species tree reconstruction methods, in part through its effects on ILS and GTEE but also seemingly independently of these factors. Overall, our study highlights the importance and utility of accounting for species tree shape during method benchmarking and supports such efforts with a simulation protocol and accompanying datasets.

## Methods

### Evaluating imbalance of recently published phylogenies and Yule-generated trees

We first evaluated whether recently published phylogenies exhibit similar levels of tree imbalance to those generated under the Yule model. We identified studies presenting empirical datasets published within the last 10 years, covering a range of taxonomic systems: plants (1KP consortium) (Leebens-Mack et al., 2019), insects (Lepidoptera) (Kawahara et al., 2019), and vertebrates: Frogs (Feng et al., 2017), Characoid fish (Melo et al., 2022), Birds (Bird10K consortium) (Stiller et al., 2024). We required datasets to have greater than 100 taxa, multiple loci (with gene alignments individually deposited), a species tree estimated using concatenated maximum likelihood analysis (with the newick string deposited), and information about the root placement (Table S1).

To quantify tree imbalance, we used the corrected Colless index (CCI), as implemented in the treebalance R package (Fischer et al., 2023). CCI is an imbalance index for rooted binary trees, normalized so that values fall between 0 and 1, with 1 corresponding to the rooted caterpillar tree and 0 corresponding to perfectly balanced tree. However, the distribution of CCI values is not invariant to tree size under diversification models. For a tree with *n* taxa generated under the Yule model, in the limit, the expected CCI value grows as (1/*n*) ln *n* (Fischer et al., 2023); in other words, the distribution of CCI values for Yule-generated trees becomes concentrated around 0, as the number *n* of leaves goes to infinity. To ensure that CCI was comparable across empirical and simulated trees, all published phylogenies were subsampled to 100 taxa in a clade-proportional manner. The imbalance (CCIs) of subsampled phylogenies were compared with the distribution obtained from simulating ten thousand 100-taxon trees under the Yule model with SimPhy (Mallo et al., 2015). Tree simulation was repeated using the Ford’s *α* model, implemented in the poweRbal R package (Kersting et al., 2025), setting *α* = 0.3 and *α* = 0.4 (Ford, 2005). See Supplementary Methods (Section S1.1) for details.

### Simulation Study and Method Benchmarking

To evaluate whether tree imbalance could impact the conclusions of prior benchmarking studies, we simulated datasets varying tree imbalance while fixing the other model parameters to be consistent with those used in prior benchmarking studies. Details, including software version and commands, are available as Supplemental Methods (Section 1.2) and described briefly below.

#### Species tree topology and branch length simulation

To produce species trees with varied shapes, rooted topologies with 100 tips were simulated under the Ford’s *α* model with poweRbal. Topologies were binned according to their CCI values, producing four tree shape model conditions: the CCI of **Balanced (B)** trees were in range [0.0, 0.15) (mean= 0.128; std= 0.014), **Imbalanced (I)** trees were in range [0.15, 0.3) (mean= 0.227; std= 0.049), **Highly Imbalanced (HI)** trees were in range [0.3, 0.45) (mean= 0.359; std= 0.042), and **Extremely Imbalanced (EI)** trees were in range [0.45, 0.6) (mean= 0.496; std= 0.036). Of the subsampled empirical phylogenies, four fell within the imbalanced range; one fell just outside, putting it within the highly imbalanced range.

The Ford’s *α* model generates a rooted tree topology without any branch lengths, which are needed for simulating gene trees under the MSC. To ensure diversification rates were comparable to those used in previous benchmarking studies, we introduced the following protocol (Fig. 1). First, branch lengths were initialized so that the tree was ultrametric with fixed species tree height in generations. Second, node ages were sampled under the Yule model conditioned on the fixed topology and tree height via Markov Chain Monte Carlo (MCMC), as implemented in RevBayes (Höhna et al., 2016). Species tree height was set to 2 million (2M) generations, and birth rate was set to *λ* = 1*e −* 6, following the ASTRAL-II study. Lastly, a single taxon outgroup was added to the tree with an ingroup/outgroup ratio of 0.25 (this ratio was lower than the one used in the ASTRAL-II study so the outgroup was more closely related to the ingroup).

**Fig. 1.**
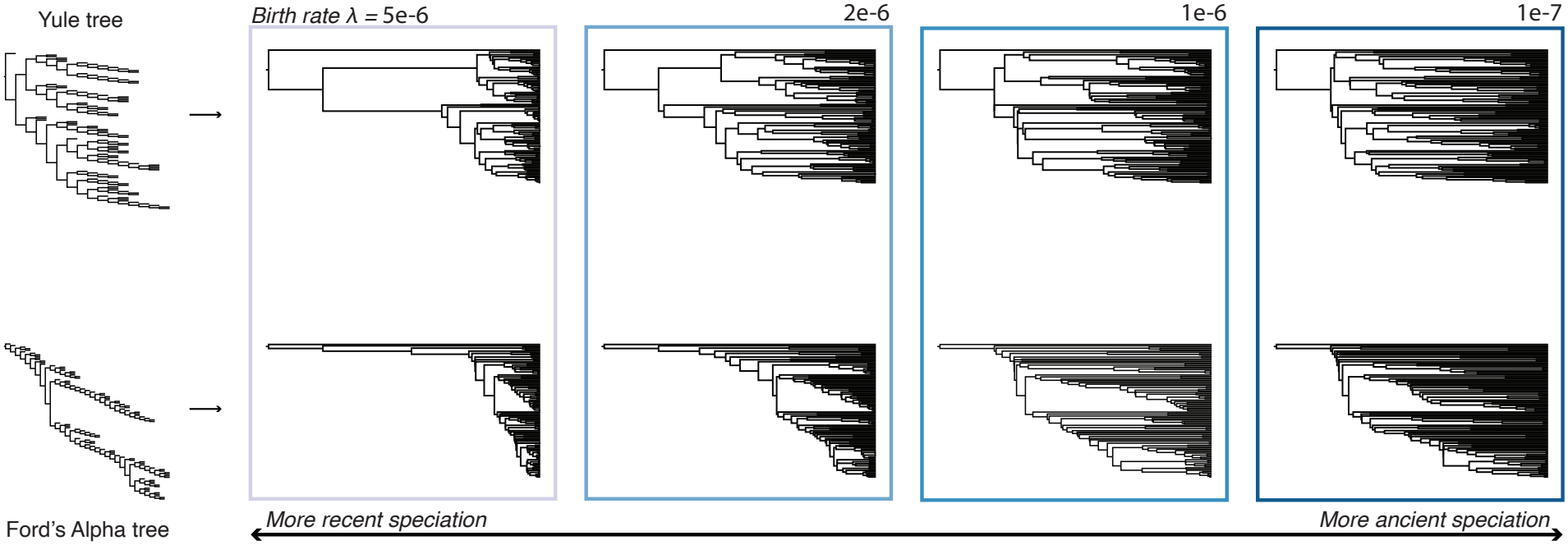
Overview of Species Tree Simulation Protocol. First, rooted tree topologies were simulated under the Ford’s alpha model (bottom). Second, branch lengths are drawn from Yule model, with birth rate *λ*, conditioned on the fixed topology and tree height via MCMC. Simulations were also conducted under the Yule model, which produces both rooted topologies and branch lengths. Higher birth rates result in more recent speciation (left), and lower birth rates result in more ancient speciation (right).

As a control, trees, both topologies and branch lengths, were simulated under the Yule model with SimPhy (Mallo et al., 2015) with the exact same parameter specifications as described above; this model condition is referred as **SimPhy Balanced (SB)**. The mean CCI value of the SB model condition (mean = 0.067; std = 0.013) was half that of the balanced model condition (note that CCI was always computed on the 100 ingroup taxa only). Overall, this process resulted in five tree shape model conditions, each with 20 replicates.

#### Gene tree simulation

For each replicate, 5,000 gene trees were simulated under the MSC model using SimPhy, with a fixed effective population size of 200,000, following the setting used in the ASTRAL-II study, which is appropriate for vertebrates (Mirarab and Warnow, 2015). The tree-wide substitution rate and branch length modifier settings from the ASTRAL-II study were also used. Branch length modifiers vary the gene tree branch lengths (in expected number of substitutions per site) to create substitution rate variation across genes and species lineages. ILS level was empirically evaluated as the average normalized Robinson-Foulds (RF) distance (Robinson and Foulds, 1981) between the true species tree and the true gene trees, averaged across all gene trees.

#### DNA sequence simulation

DNA sequences of length 2000 were simulated under the GTR+Γ model using INDELible (Fletcher and Yang, 2009) for each of the first 3000 gene trees of each replicate. Numerical parameters were drawn from the same distributions as the ASTRAL-II study. The first 125 sites of each gene alignment were used in most experiments (so the concatenated alignment was 375,000 sites). In contrast, the ASTRAL-II study used longer gene alignments, from 300 to 1500 sites, and a smaller number of genes, at most 1000 genes. The deviation in these parameter settings from the ASTRAL-II study for was done to reflect (1) the larger numbers of loci available in recent phylogenomic datasets and (2) the shortening of sequences due to recombination across generations (Springer and Gatesy, 2016). State-of-the-art coalescent site-based methods, such as the newly developed CASTER, are expected to have an advantage over summary methods under such conditions.

#### Gene tree estimation

Gene trees were estimated via maximum likelihood under the GTR+F+G4 model and with aBayes branch support (Anisimova et al., 2011) using IQ-TREE2 (Minh et al., 2020). The level of gene tree estimation error (GTEE) was empirically evaluated as the mean normalized RF distance between each true gene tree and its maximum likelihood estimate, averaged across all 3,000 gene trees for the replicate.

#### Disentangling the impact of species tree imbalance, ILS, and GTEE

The simulation protocol described above effectively controlled the diversification rate across tree imbalance model conditions (Figs. S1–S2 in the Supplementary Materials); however, the mean time between speciation events decreased with tree imbalance (Fig. S3, left panel). Shorter internal branches, combined with more imbalanced topologies, led to increasing ILS levels across the five imbalance model conditions, as expected (Fig. S4). Relatedly, the mean gene tree internal branch length in expected number of subsitutions per site decreased (Fig. S3, right panel), led to increased GTEE levels (Fig. S5). To disentangle the impact of tree imbalance, ILS, and GTEE, we repeated our experiment, modifying the parameters for each tree imbalance model condition to reverse the levels of ILS and GTEE. First, we reversed the ILS level so that imbalanced trees had the lowest ILS levels rather than the highest by varying the population size: 800K, 400K, 200K (default), 95K, 40K; this approach was previously utilized in the CASTER study. Second, we reversed the GTEE level so that imbalanced trees had the lowest GTEE level rather than the highest by varying the number of sites (bp) used for gene tree estimation: 50, 85, 125 (default), 200, 400; thus, the concatenated alignment ranged from 150,000 to 1,200,000 sites. Finally, we repeated our baseline experiment, holding parameters constant across tree imbalance conditions but disabling the branch length modifiers to *eliminate substitution rate variation* both within and across gene trees.

#### Species tree estimation

We evaluated five core methods for species tree estimation: ASTRAL-III (Zhang et al., 2018), ASTRAL-IV (Zhang and Mirarab, 2022), TREE-QMC (Han and Molloy, 2023, 2025), CASTER (Zhang et al., 2025b), and concatenation with IQ-TREE2 (Minh et al., 2020).

The first four methods are summary methods, which estimate the species tree from estimated gene trees, although they differ in their approach. ASTRAL-III is a dynamic programming algorithm that returns a species tree that maximizes the number of quartets also displayed by the input gene trees and that lies within a constrained search space of bipartitions formed from the input gene trees; this same technique was employed by ASTRAL-I and ASTRAL-II and is likely the most widely used approach of the past decade. ASTRAL-III was run after contracting branches with aBayes support less than 0.4 (*∼*10%), as recommended (Zhang et al., 2018; Simmons and Gatesy, 2021).

ASTRAL-IV implements an entirely different heuristic from the previous ASTRAL methods. TREE-QMC is a quartet-based method, similar to ASTRAL, but rather than optimizing the raw quartet score, it uses divide-and-conquer to recursively find bipartitions in the species tree, with the goal of keeping siblings together and separating non-siblings. Both ASTRAL-IV and TREE-QMC were run with quartets weighted by aBayes branch support in the estimated gene trees, in addition to their unweighted modes.

The final two methods estimate the species tree from a concatenated alignment. CASTER is a recently introduced site-based coalescent method, with two versions: CASTER-pair and CASTER-site. A partitioned concatenated maximum likelihood analysis was run with IQ-TREE-2. The molecular sequence model was specified to GTR+F+G4+MERGE, where the MERGE option automates the merging of partitions that are evolving similarly. An underlying assumption of this analysis is that sequences evolve down a single tree topology, although the rate matrix, branch lengths, and other numerical parameters can vary across partitions. Individual gene alignments, and thus the true partitions, were given as input to both CASTER and IQ-TREE2.

#### Evaluation metrics

Species tree reconstruction methods were evaluated based on their ability to recover the true species tree, both its topology and shape. Topological error was evaluated as the normalized RF distance between the true and estimated species tree. To investigate whether the observed trends could be explained by the CASTER scoring functions, species trees estimated by each method were re-scored using both CASTER-site and CASTER-pair.

After rooting at and removing the outgroup, shape differences were evaluated as the percent difference in CCI values between the estimated and true species tree. Thus, *positive* values indicate the estimated species tree is *more imbalanced* than the true species tree, whereas negative values indicate the estimated species tree is *more balanced* than the true species tree. We similarly compared the shapes of the true and estimated gene trees against each other as well as against the true species trees, following Stadler et al. (2016). Any locus with a true gene tree that was not rooted at the single taxon outgroup was discarded from this analysis because the root may not be possible to place correctly in the estimated gene tree.

### Analysis of subsampled phylogenomic datasets

To evaluate whether trends observed in simulations occurred on biological datasets, we analyzed four of the 100-taxon subsampled empirical datasets described above (note that Lepidoptera (Kawahara et al., 2019) was excluded because only the amino acid gene alignments were available so CASTER could not be run). For each dataset, we obtained the published gene sequence alignments and estimated gene trees (if available), restricting them to the same 100 taxa. If estimated gene trees were available, aBayes support was estimated for each branch using IQ-TREE2 (Minh et al., 2020). Otherwise, trees were re-estimated from the gene sequence alignments, with aBayes support. Datasets properties are summarized in Tables S5–S6.

Species trees were estimated using all methods listed above except ASTRAL-III and concatenation. Estimated species trees were compared with the published concatenation tree, subsampled to 100 species, using the normalized RF distance as well as three imbalance indices: CCI, Sackin and symmetry nodes (Kersting and Fischer, 2021), as recommended by Fischer et al. (2023); Shao and Sokal (1990). Branch support on each of the six estimated trees as well as the concatenation reference was estimated with IQ-TREE (abayes support), ASTRAL-III (local posterior probability), and both CASTER methods. See Supplemental Methods (Section 1.3) for details.

## Results

### Recently published phylogenies exhibit greater imbalance than Yule-generated trees

The ten thousand 100-taxon trees generated under the Yule model, with SimPhy, concentrated within a relatively narrow range of balanced tree shapes, with median CCI of 0.09 and maximum CCI of 0.17 (Fig. 2). In contrast, the empirical phylogenies subsampled to 100 taxa exhibited substantially greater imbalance, with CCI values falling outside the range of the Yule trees. Among the five empirical datasets, the fish had the most balanced topology with CCI value of 0.19, whereas butterflies and moths had the most imbalanced topology with CCI value of 0.32, which was 256% greater than the Yule median and 88% greater than the Yule maximum. The ten thousand 100-taxon trees simulated under Ford’s *α* model spanned the range of CCI values observed for the empirical phylogenies.

**Fig. 2.**
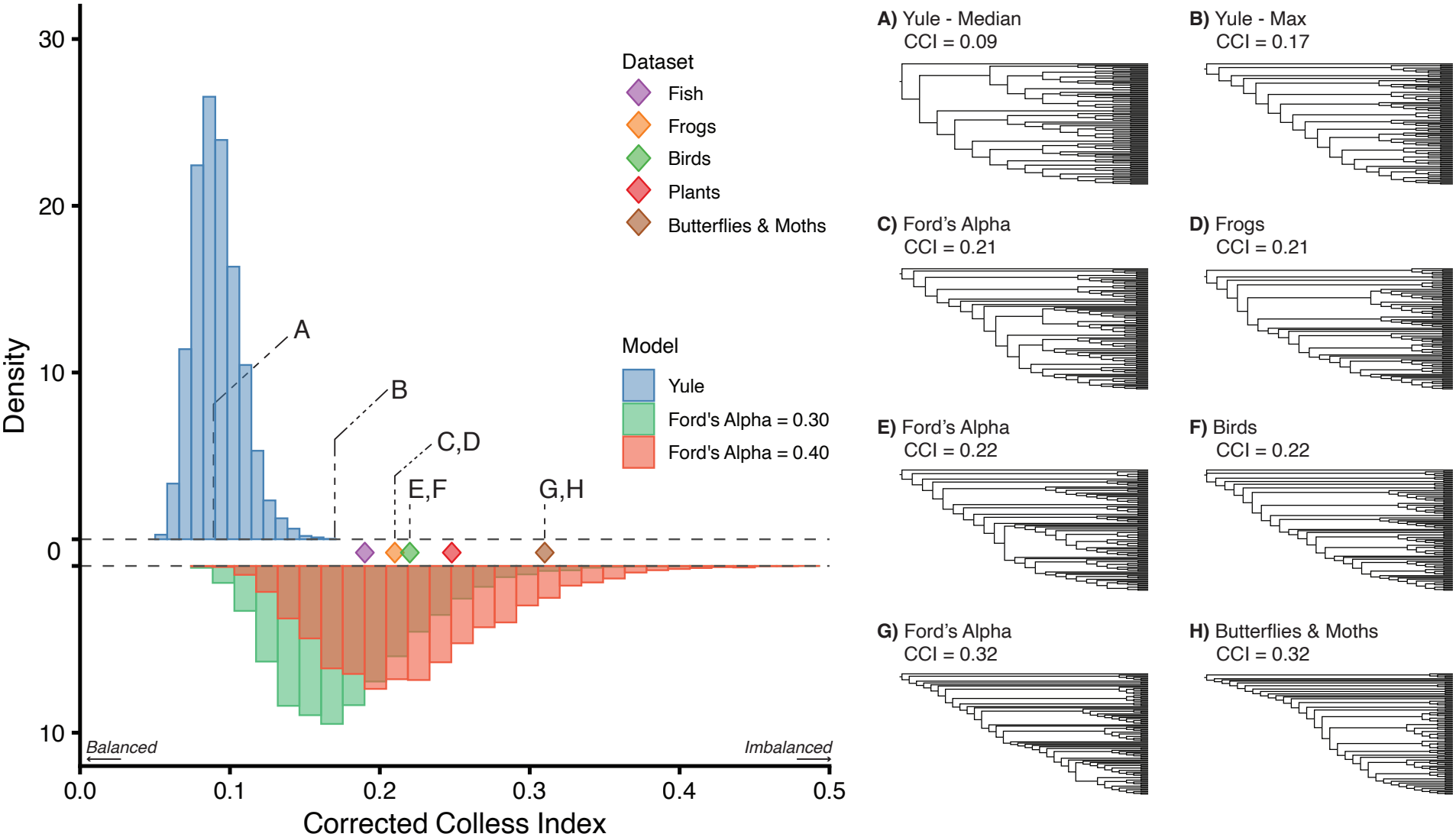
Comparison of tree shape for simulated species trees versus published phylogenies. Left panel shows simulated species tree binned according to shape (CCI). Each density plot (colored by model) is based on 10,000 simulated trees, each with 100 taxa. Diamonds indicate the CCI of five published phylogenies, subsampled to 100 taxa. Lower CCI indicate greater balance (minimum: 0), and higher CCI indicate greater imbalance (maximum: 1). Right panel shows cladeograms for five randomly selected simulated trees and three of the subsampled published phylogenies. Cladeograms shown in subfigures A and B were selected to have the median and maximum CCI found through simulations under Yule model, respectively. Cladeograms shown in subfigures C, E, and G were selected to have the CCIs of the three subsampled published phylogeneies shown in subfigures D, F, and H, respectively.

### Results on simulated datasets

#### ILS, GTEE, and species tree estimation error increase with species tree imbalance

In our baseline simulation, in which parameters were held constant across tree shape bins, increasing species tree imbalance resulted in greater ILS and GTEE (Fig. 3A). The median ILS level increased from 0.32 (Q1-Q3: 0.31-0.33) for the SimPhy balanced condition to 0.69 (Q1-Q3: 0.66-0.71) for the extremely imbalanced condition; similarly, the median GTEE level increased from 0.51 (Q1-Q3: 0.48-0.55) to 0.72 (Q1-Q3: 0.69-0.76). Species tree estimation error likewise increased for all methods. For CASTER-pair, median error rose from 4.1% (Q1-Q3: 2.8-6.4%) to 13.8% (Q1-Q3: 11.0-15.3%), an increase of 9.5%, whereas for IQ-TREE, median error increased from 1.0% (Q1-Q3: 1.0-2.0%) to 6.1% (Q1-Q3: 5.9-8.2%), an increase of 5.1%. Thus, the performance gap between CASTER-pair and IQ-TREE grew from 3.1% for the SimPhy balanced condition to 7.7% for extremely imbalanced condition. Similar trends were observed for CASTER-site versus IQ-TREE, although the performance gap from concatenation was smaller than CASTER-pair. Across all tree shape bins, partitioned concatenation was typically the most accurate method, followed by weighted TREE-QMC, weighted ASTRAL, and then the other methods, and then the CASTER methods (Fig. S6A).

**Fig. 3.**
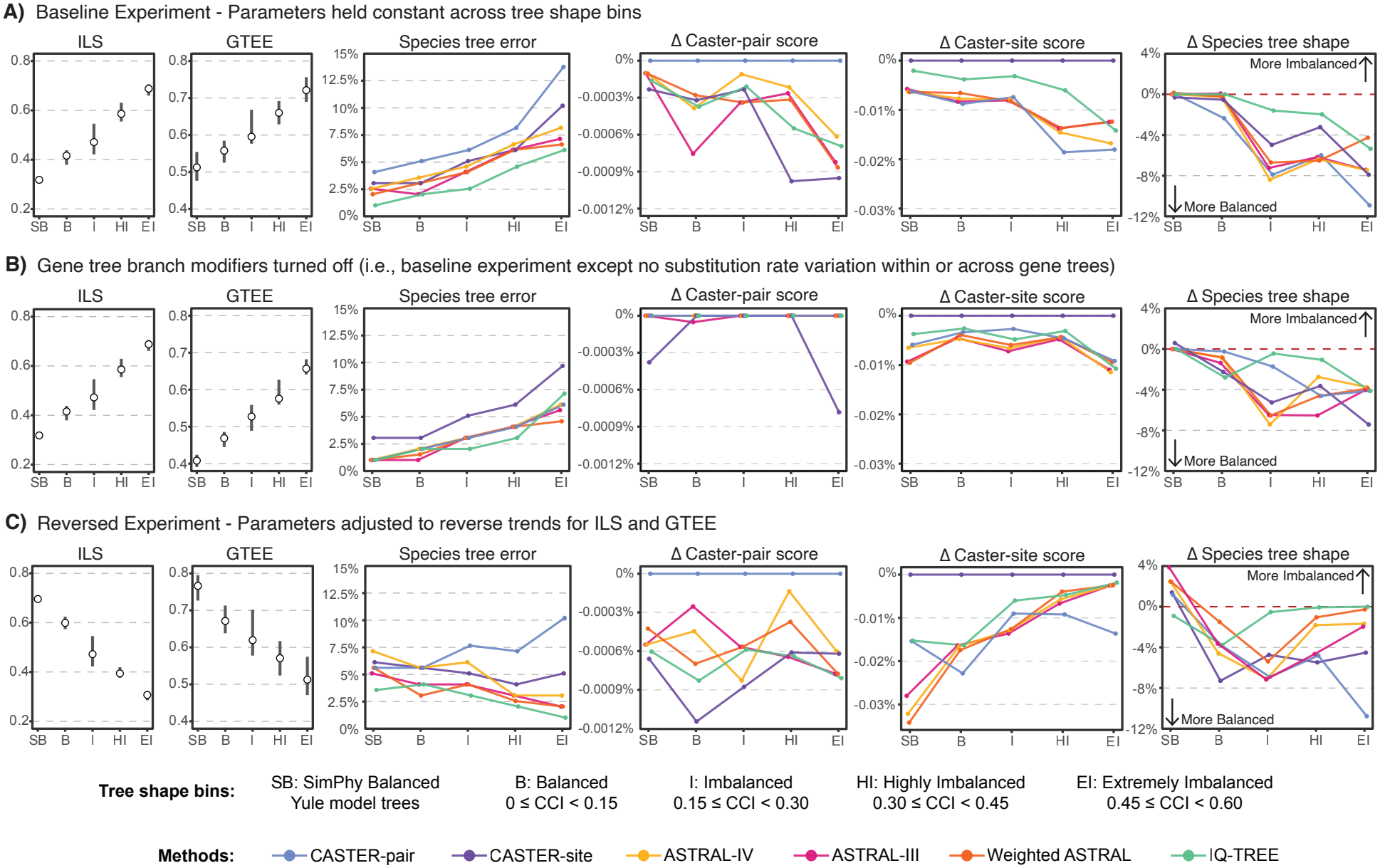
Results of simulation study. The *x*-axis corresponds to the five tree shape model conditions, ranging from SimPhy balanced (SB) to extremely imbalanced (EI). The *y*-axis is indicated in the plot title. Dots indicate median across the 20 replicates for the same tree shape bin; bars for ILS and GTEE indicate interquartile range (Q1-Q3). Delta CASTER-pair score is the difference between the score of an estimated tree and that of the tree estimated with CASTER-pair; thus, negative values indicate the estimated tree has a lower score than the tree found by CASTER-pair (and similarly for CASTER-site). Delta tree shape is computed as the percent CCI difference between estimated and true species tree, divided by the CCI of the true tree, so negative values indicate the estimated species tree is more balanced than the true species tree.

#### Eliminating substitution rate variation improves species tree accuracy, especially for CASTER-pair

Turning off the branch rate modifiers, thereby eliminating substitution rate variation within and across gene trees, typically improved method performance, with CASTER-pair benefiting the most (Fig. 3B, S6B). Under the extremely imbalanced condition, eliminating substitution rate variation reduced the median error of CASTER-pair from 13.8% to 6.1% (Q1–Q3: 4.1–7.1%), reversing the relative performance of CASTER-site and CASTER-pair across all tree shape conditions. Moreover, the performance gap between CASTER-pair and IQ-TREE narrowed across all tree shape bins, with CASTER-pair even outperforming IQ-TREE under the extremely imbalanced condition, for which IQ-TREE exhibited median error of 7.1% (Q1–Q3: 4.8–8.2%).

#### Species tree imbalance affects species tree estimation error primarily through ILS and GTEE, except for CASTER-pair

To disentangle the effects of species tree imbalance from those of ILS and GTEE, we modified the simulation parameters so that both ILS and GTEE decreased with increasing species tree imbalance (Fig. 3C). In this reversed experiment, median ILS level decreased from 0.70 (Q1–Q3: 0.69–0.71) to 0.31 (Q1–Q3: 0.29–0.32), whereas it increase from 0.32 to 0.69 for the baseline experiment. Similarly, the median GTEE level decreased from 0.77 (Q1–Q3: 0.73–0.80) to 0.51 (Q1–Q3: 0.47–0.58), compared to an increase from 0.51 to 0.72 for the baseline experiment.

With ILS and GTEE levels reversed, species tree estimation error decreased with increasing tree imbalance for all methods except CASTER-pair. For IQ-TREE, median error decreased from 3.6% (Q1–Q3: 2.0–5.1%) to 1.0% (Q1–Q3: 1.0–2.0%), a reduction of 2.6%. In contrast, median error for CASTER-pair increased with tree imbalance, rising from 5.6% (Q1–Q3: 4.9–7.1%) to 10.2% (Q1–Q3: 7.1–15.6%), an increase of 4.6%. Consequently, the performance gap between CASTER-pair and IQ-TREE widened from 2.0% under the Simphy balanced condition to 9.2% under the extremely imbalanced condition, where IQ-TREE had a clear advantage. The performance gap between CASTER-site and IQ-TREE also widened from 2.0% to 4.0%. Again, across all tree shape bins, partitioned concatenation was typically the most accurate method, followed by weighted TREE-QMC, weighted ASTRAL, and then the other methods (Fig. S6C,D).

#### Unsuccessful optimization of CASTER objective functions does not explain the observed trends

To determine whether the trends above reflected CASTER’s success in optimizing its objective functions, estimated species trees were scored with CASTER-pair and CASTER-site. The optimization heuristics appeared successful, as CASTER-pair and CASTER-site found higher scoring trees under their respective objective functions than all other methods (Fig. 3). Notably, the gap in CASTER-site scores between trees estimated by CASTER-site and those estimated by other methods widened with increasing ILS and GTEE for both the baseline and reversed experiments, in conjunction with the gap in method performance (i.e., species tree estimation error).

#### Species tree reconstruction methods tend to be biased towards balanced trees

Across nearly all tree shape model conditions, estimated species trees tended to be more balanced than the true species trees when species tree estimation error was sufficiently high (greater than 5%) (Fig. 3, S7). The one exception occurred under the most balanced SimPhy Yule model condition, for which estimated species trees tended to be more imbalanced than the true species trees. This trend was most pronounced in the reversed experiment, for which species tree estimation error exceeded 5%; however, the magnitude of the bias was small: the mean CCI for the SimPhy balanced condition was just 0.067, so a relative increase of 2–4% corresponds to the estimated species tree having a CCI of approximately 0.068–0.070. Under the extremely imbalanced condition, CASTER-pair exhibited the strongest bias towards balanced trees in the reversed experiment, where its performance gap with IQ-TREE was also greatest; however, when substitution rate variation was eliminated, both the performance gap and the magnitude of shape bias decreased.

#### Gene trees are more imbalanced for balanced species trees and vice versa

The relationship between true gene tree shape and species tree shape varied depending on the imbalance bin (Fig. 4). In the baseline experiment, true gene trees tended to be slightly *more imbalanced* than true species trees (CCI increase of 11%) under the SimPhy Balanced condition, but under the extremely imbalanced condition, which also had the highest ILS level, the true gene trees were *more balanced* than the true species tree (CCI reduction of 49%). In the reversed experiment, the shape difference between true gene trees and true species tree decreased (CCI reduction of 21%) for the extremely imbalanced condition, consistent lower ILS.

**Fig. 4.**
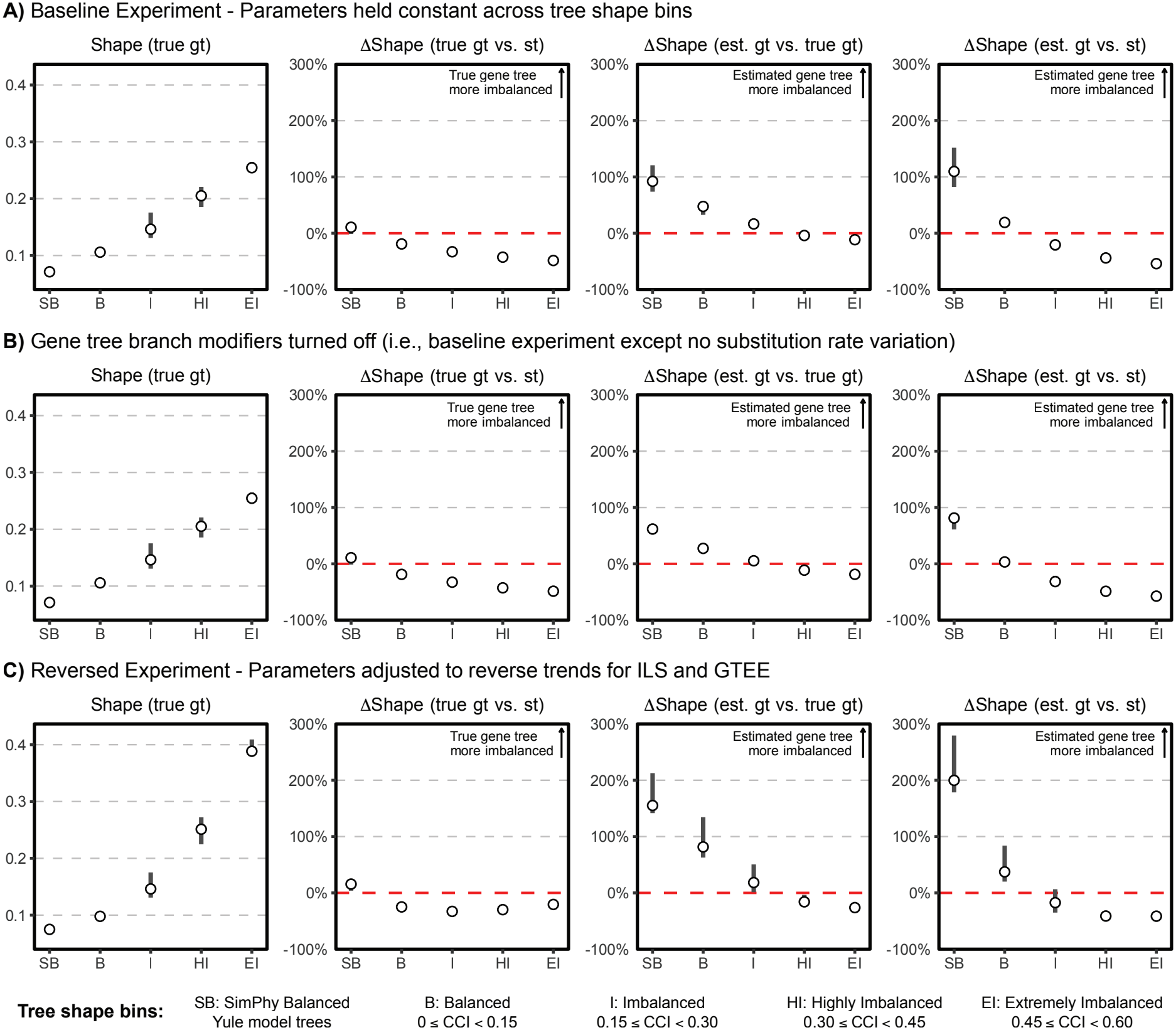
Gene tree shape for simulated datasets. *Column 1:* CCI of true gene trees, after discarding loci where ingroup does not coalesce prior to outgroup. *Column 2:* Percent difference between CCI of true gene tree and true species tree, normalized by CCI of true species tree. *Column 3:* Percent difference between CCI of estimated gene tree and true gene tree, normalized by CCI of true gene tree. *Column 4:* Percent difference between CCI of estimated gene tree and true species tree, normalized by CCI of true species tree. CCIs and percents are averaged across gene trees for each replicate. Points are medians across 20 replicates. Bars represent the interquartile range.

#### Estimation error intensified differences in shape

The most striking differences occurred under the SimPhy balance condition for which estimated gene trees were substantially more imbalanced than both the true gene trees and the true species trees, with increases in CCI of approximately 80-200%. A 150% increase corresponds to a substantial shift in CCI from 0.067 to 0.1675, placing the estimated gene trees within the imbalanced range despite both the true gene trees and the true species trees falling within the SimPhy Balanced range.

### Results on phylogenomic datasets

#### CASTER trees were the most topologically discordant with concatenation reference trees

We estimated species trees on four published phylogenomic datasets, subsampled to 100 taxa, and then compared them to the subsampled concatenation reference tree, which always fell within the imbalanced tree shape bin. For all estimated species trees, at least 70% of branches had high support regardless of the support estimation technique (Table S7). However, the CASTER trees stood out as being the most topologically discordant with the concatenation reference trees (Fig. 5). In the least discordant case (birds dataset), CASTER-pair and CASTER-site differed from the concatenation tree by 12 and 13 branches, respectively, compared to just 5 branches for weighted ASTRAL-IV and 6 branches for weighted TREE-QMC. In the most discordant case (frogs dataset), CASTER-site and CASTER-pair differed from the concatenation tree by 21 and 29 branches, respectively, compared to just 7 branches for weighted ASTRAL and 5 branches for weighted TREE-QMC. The unique branches recovered by CASTER had a range of support values. Some branches had high support (e.g., branch 120 in the CASTER-pair birds analysis had ASTRAL’s local PP support of 1 and CASTER-pair support of 100), whereas other branches had low support (e.g., branch 118 in the CASTER-pair birds analysis had local PP of 0 and CASTER-pair support of 68). See Figures S8–S15 and Tables S8–S11 for complete results.

**Fig. 5.**
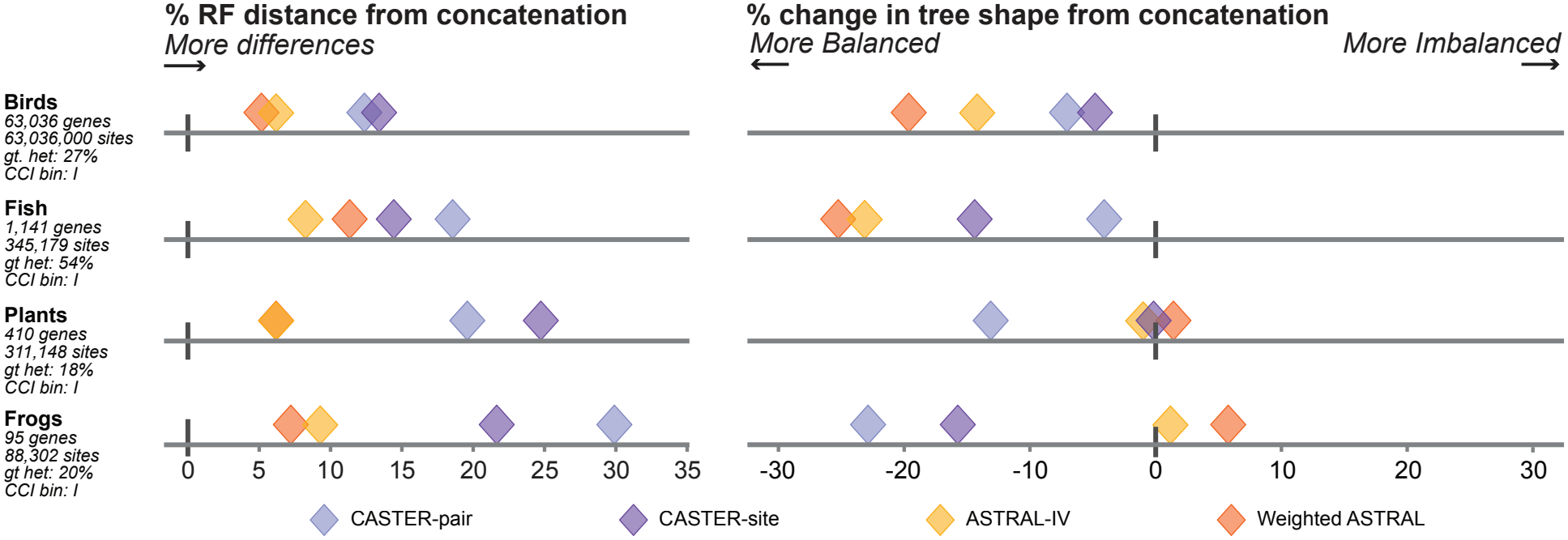
Comparison of estimated species trees to concatenation reference on empirical datasets. Rows represent an empirical dataset with species trees estimated with different methods, each represented by a colored diamond. *Left:* Percent RF distance between the estimated species tree and the concatenation reference tree. *Right:* Percent change in tree shape (CCI) between the estimated species tree and the concatenation reference tree. Negative values indicate the estimated tree was more balanced than the concatenation reference; positive values indicate greater imbalanced.

#### CASTER trees tended to be more balanced than the concatenation reference trees

Systematic differences in tree imbalance were observed between some method pairs, although it is worth noting that all estimated species trees fell within the imbalanced bin (Tables S12–S13). CASTER-pair consistently produced more balanced trees than the concatenation reference, with reductions in CCI ranging from 4.08% for fish to 22.90% for frogs; this tendency was less pronounced for CASTER-site, with reductions in CCI ranging from just 0.16% for plants to 15.74% for frogs. Notably, branch 109 in the CASTER-site frogs tree and branch 126 in the CASTER-pair frogs tree yielded a more balanced topology than the alternative resolution found in all other trees, and moreover, these two branches had low support based on values computed with the CASTER method itself as well as with local PP (Fig. S15; Table S11).

In contrast, no consistent pattern in tree shape emerged for gene tree summary methods. For birds and fish, summary methods produced trees that were even more balanced than those estimated by CASTER, whereas for frogs, they produced trees that were more imbalanced than the concatenation reference. For plants, summary methods and concatenation produced trees with comparable shapes. These differences in relative tree imbalance coincided with differences in dataset characteristics: the frog and plant datasets contained fewer genes (95 and 410 vs. 1,141 and 63,036) and exhibited lower levels of gene tree heterogeneity relative to the concatenation reference (0.20/0.32 and 0.18/0.32 vs. 0.54/0.72 and 0.27/0.46) than the fish and bird datasets (see Tables S5–S6 for details).

Similar trends in tree imbalance were observed using the Sackin index rather than CCI (Tables S12–S13). No clear differences among methods emerged when using the symmetry nodes index, which counts the number of internal nodes whose two descendant subtrees contain unequal numbers of taxa.

## Discussion

### Prior findings on the relative performance of summary methods and concatenation are likely robust to species tree shape

Our results suggest that species tree shape influences the accuracy of gene tree summary methods and concatenation primarily through its relationship with ILS and GTEE, both of which increase with species tree imbalance in the baseline experiment with fixed parameters. Prior simulation studies have established that increasing ILS and GTEE makes species tree estimation more challenging and that summary methods can perform worse than concatenation when GTEE is high, even in the presence of extensive ILS (Fig. 1 in Molloy and Warnow, 2017). Our results are consistent with these findings: concatenation generally outperformed summary methods across tree shape conditions for which GTEE levels were high, exceeding 0.5. When substitution rate variation was eliminated, the GTEE level dropped to 0.4 for the SimPhy balanced (SB) condition, and the performance gap between summary methods and concatenation closed.

Prior simulation studies have varied ILS by increasing the effective population size, as in the CASTER study (Zhang et al., 2025b), or by decreasing the species tree height (in generations), as in the ASTRAL-II study (Mirarab and Warnow, 2015). A potential drawback of varying species tree height is that it simultaneously alters gene tree heights and, consequently, sequence divergence can change with ILS level. Varying the effective population size to increase ILS, on the other hand, may require parameter values that are unrealistic for a particular taxonomic system (e.g., up to 1,000,000 for the CASTER study). Moreover, increasing effective population size can increase deep coalescence to the point where the ingroup has not coalesced prior to joining with the outgroup (Table S6); this can challenge accurate placement of the root and may introduce challenges for summary methods that rely on rooted gene trees, such as MP-EST (Liu et al., 2010). Our study demonstrates the utility modulating ILS via species tree shape, as effective population size can be held constant and at a value appropriate for the study system, and gene tree heights remain largely unaffected (Fig. S3).

### Varying species tree shape in simulations reveals potential limitations of CASTER

For some method pairs, absolute and relative performance depended on species tree shape in ways that could not be explained by ILS and GTEE alone. Differences in accuracy between CASTER and other methods were relatively small under the SimPhy Balanced condition, but the performance gap became more pronounced with increasing species tree imbalance, with concatenation and summary methods having a clear advantage over CASTER, particularly CASTER-pair for the highly and extremely imbalanced bins. Our results further suggest that the performance gap cannot be readily attributed to difficulties optimizing the CASTER objective functions, although we did not consider the precision of score computation or related numerical issues (e.g., overflow) and further investigation is needed. Overall, our findings demonstrate that varying ILS and GTEE alone may not be sufficient to characterize the relative performance of new phylogenomic methods. Future simulation studies should therefore incorporate a broader range of species tree shapes to capture the extent of tree imbalance observed in recent phylogenomic studies (Fig. 2). Our tree simulation protocol and accompanying datasets provide a resource for realizing this goal.

### Trends observed on empirical datasets were consistent with simulations

Consistent with our simulation results, CASTER-pair produced more balanced trees than the concatenation reference across all four empirical datasets, whereas the patterns for summary methods were less consistent. Interestingly, CASTER-pair produced more balanced trees than both concatenation and summary methods for the two datasets (frogs and plants) with fewer genes and lower levels of gene tree heterogeneity. These observations may parallel our findings under the reversed simulation conditions, where differences in accuracy and tree imbalance between CASTER-pair and concatenation became more pronounced with increasing species tree imbalance despite lower levels of ILS. However, it is difficult to disentangle the contributions of ILS, GTEE, and other features of empirical datasets to differences among *estimated* species trees. Another important caveat is that, to reduce computational costs, we subsampled the concatenation reference trees from published analyses with greater taxonomic sampling rather than repeating the concatenation analyses on the reduced datasets. Therefore, our results should be viewed as motivating more extensive investigations into the relationships between dataset characteristics and differences among trees estimated by state-of-the-art phylogenomic methods. Of particular concern is the extent to which conflicting evolutionary relationships received strong support under different estimation techniques. Future benchmarking studies are needed to evaluate the calibration of branch support across methods under realistic simulation conditions, including a range of species tree shapes representative of empirical phylogenies.

### Our simulations corroborate and extend prior findings on phylogenetic tree shape

Our study also provides an opportunity to revisit earlier findings on the relationship between phylogenetic tree shape and reconstruction error. Using trees simulated under the Yule model and sequences simulated under the Jukes-Cantor model, Huelsenbeck and Kirkpatrick (1996) showed that several phylogenetic methods, including maximum likelihood, tended to produce more imbalanced trees than the true trees. Our findings for gene trees estimated using IQ-TREE are consistent with this result when species trees were simulated under the Yule model (i.e., the SimPhy balanced condition). By exploring a broader range of species tree shapes and ILS levels, we also observed the opposite pattern: estimated gene trees tended to be more balanced than the true gene trees for the extremely imbalanced bin.

Stadler et al. (2016) investigated the relationship between gene tree and species tree shape under the MSC, simulating species trees with a birth–death model of diversification. They found that gene trees tended to be more imbalanced than their respective species trees, consistent with our findings when species trees were simulated under the Yule model (i.e., the SimPhy balanced condition). However, our simulations also revealed the reverse pattern: true gene trees tended to be more balanced than their respective species trees for the extremely imbalanced bin. Taken together, our findings illustrate how exploring a broader range of species tree shapes and ILS levels can extend our understanding of longstanding questions in phylogenetics.

### Substitution rate variation also influences absolute and relative method performance

Prior work by Zhang et al. (2025a) identified substitution rate heterogeneity as a potential limitation of CASTER-pair. Our study is the first to our knowledge that benchmarks CASTER-pair and competitor methods, both with and without substitution rate variation, demonstrating the extent to which it can influence their relative performance. We found the impact to be substantial: eliminating substitution rate variation substantially narrowed the performance gaps between CASTER-pair and the other methods across all tree shape bins, whereas the performance gap for CASTER-site persisted and continued to widen with increasing species tree imbalance. Moreover, the relative performance of CASTER-site and CASTER-pair swapped when substitution rate variation was allowed, with CASTER-site outperforming CASTER-pair.

An important question is how best to model substitution rate variation in simulation studies. The CASTER study incorporated lineage-specific rate variation by modifying species tree branch lengths (in generations) to deviate from ultrametricity. In contrast, the modifiers implemented in SimPhy operate directly on the gene tree branches (in the expected number of substitutions per site) to create *gene-specific rates*, which vary across loci; *lineage-specific rates*, which vary across lineages consistently across loci; and *residual rates*, which vary across lineages in a locus-specific manner, as named by Carruthers et al. (2020). Although these forms of substitution rate variation are documented (e.g., Smith and Eyre-Walker, 2003; Vankan et al., 2022), incorporating them into simulations through branch length modifiers does not guarantee the resulting variation reflects recent phylogenomic datasets. Because our goal was to understand how accounting for species tree shape might have influenced the findings of prior benchmarking studies, we adopted the distributions used to sample rate modifiers in the ASTRAL-II study. Our findings highlight the importance of substitution rate variation and motivate future research to evaluate how well simulated datasets capture key features of empirical datasets with respect to substitution rate variation.

### Our species tree simulation framework opens new avenues for realistic phylogenomic method benchmarking

Lastly, other features of simulation protocols, beyond tree shape and substitution rate variation, can influence relative method performance. One caveat of our study is that our simulation protocol builds on those developed to benchmark early coalescent-based methods, including gene tree summary methods. Under these protocols, gene trees are simulated independently under the MSC model, and sequences are subsequently simulated down each gene tree, such that loci are independent and free of intralocus recombination. These assumptions may be reasonable approximations for some taxonomic system and data generation protocols, such as target capture studies of ultraconserved elements (UCEs) (Faircloth et al., 2012; Van Dam et al., 2021) or studies based on whole-genome alignments, depending on the selection of loci. We emphasize that our goal was to evaluate the influence of species tree shape within a widely used simulation framework, while mitigating the advantage of gene tree summary methods. Specifically, we increased the number of loci to 3,000 up from 1,000 typically used in earlier benchmarks and reduced the sequence length per locus to 125bp, creating conditions with high gene tree estimation error that may have favored site-based methods such as CASTER. Nevertheless, the absence of intralocus recombination and the availability of known locus boundaries may favor gene tree summary methods and partitioned concatenation relative to CASTER.

An important direction for future work is to investigate how species tree shape influences relative method performance in the presence of recombination, building on prior studies (Lanier and Knowles, 2012; Wang and Liu, 2016; Zhu et al., 2022; Yan et al., 2023). The CASTER study, in particular, incorporated recombination by using msprime (Baumdicker et al., 2022) to simulate ancestral recombination graphs (ARGs) and subsequently simulating sequences along the resulting gene genealogies. However, the species trees given to msprime were generated under the Yule model with SimPhy and thus tended to be substantially more balanced than recent empirical phylogenies. Integrating msprime into our simulation framework would enable investigations into the interplay between recombination and species tree shape, which is critical given the potential of tree shape to alter relative method performance.

## Acknowledgements

This work originated as a course project in CMSC 702 Algorithmic Evolutionary Biology at the University of Maryland, College Park. We thank the other students on the project team, Laoaron Tanapoom, Chenrui Fan, Michael Gill and Emma Griffith, for their contributions during the very early stages of this study. We thank Dr. Siavash Mirarab and Dr. Tandy Warnow for constructive feedback on this work. We acknowledge the use of AI tools for writing scripts and editing text; the authors examined everything produced via AI tools and take responsibility for its correctness.

## References

Anisimova, M., M. Gil, J.-F. Dufayard, C. Dessimoz, and O. Gascuel. 2011. Survey of Branch Support Methods Demonstrates Accuracy, Power, and Robustness of Fast Likelihood-based Approximation Schemes. Systematic Biology 60:685–699.

Baumdicker, F., G. Bisschop, D. Goldstein, G. Gower, A. P. Ragsdale, G. Tsambos, S. Zhu, B. Eldon, E. C. Ellerman, J. G. Galloway, A. L. Gladstein, G. Gorjanc, B. Guo, B. Jeffery, W. W. Kretzschumar, K. Lohse, M. Matschiner, D. Nelson, N. S. Pope, C. D. Quinto-Cortés, M. F. Rodrigues, K. Saunack, T. Sellinger, K. Thornton, H. van Kemenade, A. W. Wohns, Y. Wong, S. Gravel, A. D. Kern, J. Koskela, P. L. Ralph, and J. Kelleher. 2022. Efficient ancestry and mutation simulation with msprime 1.0. Genetics 220:iyab229.

Blum, M. G. B. and O. François. 2006. Which random processes describe the tree of life? a large-scale study of phylogenetic tree imbalance. Systematic Biology 55:685–691.

Bryant, D., R. Bouckaert, J. Felsenstein, N. A. Rosenberg, and A. RoyChoudhury. 2012. Inferring species trees directly from biallelic genetic markers: Bypassing gene trees in a full coalescent analysis. Molecular Biology and Evolution 29:1917–1932.

Carruthers, T., M. J. Sanderson, and R. W. Scotland. 2020. The implications of lineage-specific rates for divergence time estimation. Systematic Biology 69:660–670.

Chifman, J. and L. Kubatko. 2014. Quartet Inference from SNP Data Under the Coalescent Model. Bioinformatics 30:3317–3324.

Chou, J., A. Gupta, S. Yaduvanshi, R. Davidson, M. Nute, S. Mirarab, and T. Warnow. 2015. A comparative study of SVDquartets and other coalescent-based species tree estimation methods. BMC Genomics 16:S2.

Colless, D. 1982. Review of phylogenetics: the theory and practice of phylogenetic systematics. Systematic Zoology 31:100–104.

Degnan, J. H. and N. A. Rosenberg. 2006. Discordance of species trees with their most likely gene trees. PLOS Genetics 2:1–7.

Edwards, S. V., L. Liu, and D. K. Pearl. 2007. High-resolution species trees without concatenation. Proceedings of the National Academy of Sciences 104:5936–5941.

Faircloth, B. C., J. E. McCormack, N. G. Crawford, M. G. Harvey, R. T. Brumfield, and T. C. Glenn. 2012. Ultraconserved elements anchor thousands of genetic markers spanning multiple evolutionary timescales. Systematic Biology 61:717–726.

Feng, Y.-J., D. C. Blackburn, D. Liang, D. M. Hillis, D. B. Wake, D. C. Cannatella, and P. Zhang. 2017. Phylogenomics reveals rapid, simultaneous diversification of three major clades of Gondwanan frogs at the Cretaceous–Paleogene boundary. Proceedings of the National Academy of Sciences 114:E5864–E5870 publisher: Proceedings of the National Academy of Sciences.

Fischer, M., L. Herbst, S. Kersting, L. Kühn, and K. Wicke. 2023. Tree balance indices - a comprehensive survey. Springer, Berlin.

Fletcher, W. and Z. Yang. 2009. Indelible: A flexible simulator of biological sequence evolution. Molecular Biology and Evolution 26:1879–1888.

Ford, D. J. 2005. Probabilities on cladograms: introduction to the alpha model.

Han, Y. and E. K. Molloy. 2023. Improving quartet graph construction for scalable and accurate species tree estimation from gene trees. Genome Research 33:1042–1052.

Han, Y. and E. K. Molloy. 2025. Improved robustness to gene tree incompleteness, estimation errors, and systematic homology errors with weighted tree-qmc. Systematic Biology Page syaf009.

Heled, J. and A. J. Drummond. 2010. Bayesian inference of species trees from multilocus data. Molecular Biology and Evolution 27:570–580.

Höhna, S., M. J. Landis, T. A. Heath, B. Boussau, N. Lartillot, B. R. Moore, J. P. Huelsenbeck, and F. Ronquist. 2016. Revbayes: Bayesian phylogenetic inference using graphical models and an interactive model-specification language. Systematic Biology 65:726–736.

Huelsenbeck, J. P. and M. Kirkpatrick. 1996. Do phylogenetic methods produce trees with biased shapes? Evolution 50:1418–1424.

Kawahara, A. Y., D. Plotkin, M. Espeland, K. Meusemann, E. F. A. Toussaint, A. Donath, F. Gimnich, P. B. Frandsen, A. Zwick, M. dos Reis, J. R. Barber, R. S. Peters, S. Liu, X. Zhou, C. Mayer, L. Podsiadlowski, C. Storer, J. E. Yack, B. Misof, and J. W. Breinholt. 2019. Phylogenomics reveals the evolutionary timing and pattern of butterflies and moths. Proceedings of the National Academy of Sciences 116:22657–22663 publisher: Proceedings of the National Academy of Sciences.

Kersting, S. J. and M. Fischer. 2021. Measuring tree balance using symmetry nodes — a new balance index and its extremal properties. Mathematical Biosciences 341:108690.

Kersting, S. J., K. Wicke, and M. Fischer. 2025. Tree balance in phylogenetic models. Philosophical Transactions of the Royal Society B: Biological Sciences 380:20230303.

Kubatko, L. S., B. C. Carstens, and L. L. Knowles. 2009. STEM: species tree estimation using maximum likelihood for gene trees under coalescence. Bioinformatics 25:971–973.

Kubatko, L. S. and J. H. Degnan. 2007. Inconsistency of phylogenetic estimates from concatenated data under coalescence. Systematic Biology 56:17–24.

Lanier, H. C. and L. L. Knowles. 2012. Is recombination a problem for species-tree analyses? Systematic Biology 61:691–701.

Leaché, A. D. and B. Rannala. 2011. The accuracy of species tree estimation under simulation: A comparison of methods. Systematic Biology 60:126–137.

Leebens-Mack, J. H., M. S. Barker, E. J. Carpenter, M. K. Deyholos, M. A. Gitzendanner, S. W. Graham, I. Grosse, Z. Li, M. Melkonian, S. Mirarab, M. Porsch, M. Quint, S. A. Rensing, D. E. Soltis, P. S. Soltis, D. W. Stevenson, K. K. Ullrich, N. J. Wickett, L. DeGironimo, P. P. Edger, I. E. Jordon-Thaden, S. Joya, T. Liu, B. Melkonian, N. W. Miles, L. Pokorny, C. Quigley, P. Thomas, J. C. Villarreal, M. M. Augustin, M. D. Barrett, R. S. Baucom, D. J. Beerling, R. M. Benstein, E. Biffin, S. F. Brockington, D. O. Burge, J. N. Burris, K. P. Burris, V. Burtet-Sarramegna, A. L. Caicedo, S. B. Cannon, Z. Çebi, Y. Chang, C. Chater, J. M. Cheeseman, T. Chen, N. D. Clarke, H. Clayton, S. Covshoff, B. J. Crandall-Stotler, H. Cross, C. W. dePamphilis, J. P. Der, R. Determann, R. C. Dickson, V. S. Di Stilio, S. Ellis, E. Fast, N. Feja, K. J. Field, D. A. Filatov, P. M. Finnegan, S. K. Floyd, B. Fogliani, N. García, G. Gâteblé, G. T. Godden, F. Q. Y. Goh, S. Greiner, A. Harkess, J. M. Heaney, K. E. Helliwell, K. Heyduk, J. M. Hibberd, R. G. J. Hodel, P. M. Hollingsworth, M. T. J. Johnson, R. Jost, B. Joyce, M. V. Kapralov, E. Kazamia, E. A. Kellogg, M. A. Koch, M. Von Konrat, K. Könyves, T. M. Kutchan, V. Lam, A. Larsson, A. R. Leitch, R. Lentz, F.-W. Li, A. J. Lowe, M. Ludwig, P. S. Manos, E. Mavrodiev, M. K. McCormick, M. McKain, T. McLellan, J. R. McNeal, R. E. Miller, M. N. Nelson, Y. Peng, P. Ralph, D. Real, C. W. Riggins, M. Ruhsam, R. F. Sage, A. K. Sakai, M. Scascitella, E. E. Schilling, E.-M. Schlösser, H. Sederoff, S. Servick, E. B. Sessa, A. J. Shaw, S. W. Shaw, E. M. Sigel, C. Skema, A. G. Smith, A. Smithson, C. N. Stewart, J. R. Stinchcombe, P. Szövényi, J. A. Tate, H. Tiebel, D. Trapnell, M. Villegente, C.-N. Wang, S. G. Weller, M. Wenzel, S. Weststrand, J. H. Westwood, D. F. Whigham, S. Wu, A. S. Wulff, Y. Yang, D. Zhu, C. Zhuang, J. Zuidof, M. W. Chase, J. C. Pires, C. J. Rothfels, J. Yu, C. Chen, L. Chen, S. Cheng, J. Li, R. Li, X. Li, H. Lu, Y. Ou, X. Sun, X. Tan, J. Tang, Z. Tian, F. Wang, J. Wang, X. Wei, X. Xu, Z. Yan, F. Yang, X. Zhong, F. Zhou, Y. Zhu, Y. Zhang, S. Ayyampalayam, T. J. Barkman, N.-p. Nguyen, N. Matasci, D. R. Nelson, E. Sayyari, E. K. Wafula, R. L. Walls, T. Warnow, H. An, N. Arrigo, A. E. Baniaga, S. Galuska, S. A. Jorgensen, T. I. Kidder, H. Kong, P. Lu-Irving, H. E. Marx, X. Qi, C. R. Reardon, B. L. Sutherland, G. P. Tiley, S. R. Welles, R. Yu, S. Zhan, L. Gramzow, G. Theißen, G. K.-S. Wong, and One Thousand Plant Transcriptomes Initiative. 2019. One thousand plant transcriptomes and the phylogenomics of green plants. Nature 574:679–685 publisher: Nature Publishing Group.

Liu, L. 2008. BEST: Bayesian estimation of species trees under the coalescent model. Bioinformatics 24:2542–2543.

Liu, L., L. Yu, and S. V. Edwards. 2010. A maximum pseudo-likelihood approach for estimating species trees under the coalescent model. BMC Evolutionary Biology 10:302.

Mallo, D., L. De Oliveira Martins, and D. Posada. 2015. SimPhy: Phylogenomic simulation of gene, locus, and species trees. Systematic Biology 65:334–344.

Meiklejohn, K. A., B. C. Faircloth, T. C. Glenn, R. T. Kimball, and E. L. Braun. 2016. Analysis of a Rapid Evolutionary Radiation Using Ultraconserved Elements: Evidence for a Bias in Some Multispecies Coalescent Methods. Systematic Biology 65:612–627.

Melo, B. F., B. L. Sidlauskas, T. J. Near, F. F. Roxo, A. Ghezelayagh, L. E. Ochoa, M. L. J. Stiassny, J. Arroyave, J. Chang, B. C. Faircloth, D. J. MacGuigan, R. C. Harrington, R. C. Benine, M. D. Burns, K. Hoekzema, N. C. Sanches, J. A. Maldonado-Ocampo, R. M. C. Castro, F. Foresti, M. E. Alfaro, and C. Oliveira. 2022. Accelerated Diversification Explains the Exceptional Species Richness of Tropical Characoid Fishes. Systematic Biology 71:78–92.

Minh, B. Q., H. A. Schmidt, O. Chernomor, D. Schrempf, M. D. Woodhams, A. von Haeseler, and R. Lanfear. 2020. IQ-TREE 2: New Models and Efficient Methods for Phylogenetic Inference in the Genomic Era. Molecular Biology and Evolution 37:1530–1534.

Mirarab, S., R. Reaz, M. S. Bayzid, T. Zimmermann, M. S. Swenson, and T. Warnow. 2014. ASTRAL: genome-scale coalescent-based species tree estimation. Bioinformatics 30:i541–i548.

Mirarab, S. and T. Warnow. 2015. Astral-ii: coalescent-based species tree estimation with many hundreds of taxa and thousands of genes. Bioinformatics 31:i44–i52.

Molloy, E. K. and T. Warnow. 2017. To include or not to include: The impact of gene filtering on species tree estimation methods. Systematic Biology 67:285–303.

Mooers, A. O. and S. B. Heard. 1997. Inferring evolutionary processes from tree shape. The Quarterly Review of Biology 72.

Nute, M., J. Chou, E. K. Molloy, and T. Warnow. 2018. The performance of coalescent-based species tree estimation methods under models of missing data. BMC Genomics 19:286.

Pamilo, P. and M. Nei. 1988. Relationships between gene trees and species trees. Molecular Biology and Evolution 5:568–583.

Pouyet, F., F. Petit, J. Guez, L. Planche, E. Heyer, B. Toupance, F. Jay, and F. Austerlitz. 2026. Comparing ARG Inference Methods Under Transmission of Reproductive Success: Tree Imbalance Matters. Genome Biology and Evolution 18:evag215.

Robinson, D. and L. Foulds. 1981. Comparison of phylogenetic trees. Mathematical Biosciences 53:131–147.

Rohlf, F. J., W. S. Chang, R. R. Sokal, and J. Kim. 1990. Accuracy of estimated phylogenies: Effects of tree topology and evolutionary model. Evolution 44:1671–1684.

Rohlf, F. J. and D. R. Fisher. 1968. Tests for hierarchical structure in random data sets. Systematic Biology 17:407–412.

Sackin, M. J. 1972. “good”’ and “Bad” phenograms. Systematic Biology 21:225–226.

Shao, K.-T. and R. R. Sokal. 1990. Tree balance. Systematic Biology 39:266–276.

Simmons, M. P. and J. Gatesy. 2021. Collapsing dubiously resolved gene-tree branches in phylogenomic coalescent analyses. Molecular Phylogenetics and Evolution 158:107092.

Smith, N. G. C. and A. Eyre-Walker. 2003. Partitioning the variation in mammalian substitution rates. Molecular Biology and Evolution 20:10–17.

Springer, M. S. and J. Gatesy. 2016. The gene tree delusion. Molecular Phylogenetics and Evolution 94:1–33.

Stadler, T., J. H. Degnan, and N. A. Rosenberg. 2016. Does gene tree discordance explain the mismatch between macroevolutionary models and empirical patterns of tree shape and branching times? Systematic Biology 65:628–639.

Steel, M. 2025. Neutral phylogenetic models and their role in tree-based biodiversity measures. Philosophical Transactions of the Royal Society B: Biological Sciences 380:20230308.

Stiller, J., S. Feng, A.-A. Chowdhury, I. Rivas-González, D. A. Duchêne, Q. Fang, Y. Deng, A. Kozlov, A. Stamatakis, S. Claramunt, J. M. T. Nguyen, S. Y. W. Ho, B. C. Faircloth, J. Haag, P. Houde, J. Cracraft, M. Balaban, U. Mai, G. Chen, R. Gao, C. Zhou, Y. Xie, Z. Huang, Z. Cao, Z. Yan, H. A. Ogilvie, L. Nakhleh, B. Lindow, B. Morel, J. Fjeldså, P. A. Hosner, R. R. da Fonseca, B. Petersen, J. A. Tobias, T. Székely, J. D. Kennedy, A. H. Reeve, A. Liker, M. Stervander, A. Antunes, D. T. Tietze, M. F. Bertelsen, F. Lei, C. Rahbek, G. R. Graves, M. H. Schierup, T. Warnow, E. L. Braun, M. T. P. Gilbert, E. D. Jarvis, S. Mirarab, and G. Zhang. 2024. Complexity of avian evolution revealed by family-level genomes. Nature 629:851–860 publisher: Nature Publishing Group.

Van Dam, M. H., J. B. Henderson, L. Esposito, and M. Trautwein. 2021. Genomic characterization and curation of uces improves species tree reconstruction. Systematic Biology 70:307–321.

Vankan, M., S. Y. W. Ho, and D. A. Duchêne. 2022. Evolutionary rate variation among lineages in gene trees has a negative impact on species-tree inference. Systematic Biology 71:490–500.

Wang, Z. and K. J. Liu. 2016. A performance study of the impact of recombination on species tree analysis. BMC Genomics 17:785.

Xi, Z., L. Liu, and C. C. Davis. 2015. Genes with minimal phylogenetic information are problematic for coalescent analyses when gene tree estimation is biased. Molecular Phylogenetics and Evolution 92:63–71.

Xi, Z., L. Liu, and C. C. Davis. 2016. The Impact of Missing Data on Species Tree Estimation. Molecular Biology and Evolution 33:838–860.

Yan, Z., H. A. Ogilvie, and L. Nakhleh. 2023. Comparing inference under the multispecies coalescent with and without recombination. Molecular Phylogenetics and Evolution 181:107724.

Zhang, C. and S. Mirarab. 2022. Weighting by gene tree uncertainty improves accuracy of quartet-based species trees. Molecular Biology and Evolution 39:msac215.

Zhang, C., R. Nielsen, and S. Mirarab. 2025a. Aster: A package for large-scale phylogenomic reconstructions. Molecular Biology and Evolution Page msaf172.

Zhang, C., R. Nielsen, and S. Mirarab. 2025b. Caster: Direct species tree inference from whole-genome alignments. Science 387:eadk9688.

Zhang, C., M. Rabiee, E. Sayyari, and S. Mirarab. 2018. ASTRAL-III: polynomial time species tree reconstruction from partially resolved gene trees. BMC Bioinformatics 19:153.

Zhu, T., T. Flouri, and Z. Yang. 2022. A simulation study to examine the impact of recombination on phylogenomic inferences under the multispecies coalescent model. Molecular Ecology 31:2814–2829.

