## supplementary materials for "Species tree imbalance can influence the relative performance of reconstruction methods"

December 19, 2026

#### Contents

**List of Tables** **1**

**List of Figures** **2**

**1 Supplemental Methods** **2**

- 1.1 Tree shape comparison of between recently published phylogenies and Yule-generated trees . 2
  - 1.2.2 Simulation of species trees under the Yule model with SimPhy (SB model condition) . 6

**2 Supplemental Results** **17**

**References** **51**

| | | |
|---|---|---|
| S5 | Dataset properties for subsampled empirical phylogenomic datasets | 16 |
| S6 | Gene tree properties for subsampled empirical phylogenomic datasets | 16 |
| S7 | Number of high supported branches across methods for empirical datasets | 20 |
| S8 | Birds branch support | 23 |
| S9 | Fish branch support | 28 |
| S10 | Plants branch support | 35 |
| S11 | Frogs branch support | 42 |
| S12 | Tree imbalance of species trees estimated from biological datasets | 49 |
| S13 | Comparison of species trees estimated from biological datasets to concatenation reference | 50 |

### List of Figures

| | | |
|---|---|---|
| S1 | Representative species trees across species tree shape model conditions. | 9 |
| S2 | Lineage-through-time (LTT) plots for simulated species trees. | 10 |
| S3 | Branch lengths of simulated species trees and true gene trees. | 10 |
| S4 | ILS versus species tree imbalance model condition. | 11 |
| S5 | GTEE versus species tree imbalance model condition. | 11 |
| S6 | Species tree error for simulated datasets. | 17 |
| S7 | Species tree shape differences for simulated datasets. | 19 |
| S8 | Published concatenation and TREE-QMC trees on birds dataset. | 21 |
| S9 | ASTRAL-IV and CASTER trees on birds dataset. | 22 |
| S10 | Published concatenation and TREE-QMC trees on fish dataset. | 26 |
| S11 | ASTRAL-IV and CASTER trees on fish dataset. | 27 |
| S12 | Published concatenation and TREE-QMC trees on plants dataset. | 33 |
| S13 | ASTRAL-IV and CASTER trees on plants dataset. | 34 |
| S14 | Published concatenation and TREE-QMC trees on frogs dataset. | 40 |
| S15 | ASTRAL-IV and CASTER trees on frogs dataset. | 41 |

### 1 Supplemental Methods

#### 1.1 Tree shape comparison of between recently published phylogenies and Yule-generated trees

##### 1.1.1 Subsampling published phylogenies to 100 taxa

For each study, we obtained the published concatenation tree from the associated data repository and treated this tree as the reference topology. We verified that the downloaded newick strings were binary and that the root placement agreed with the figure(s) presented in the paper; if not, the root was placed after subsampling (Table S1).

The selected datasets varied substantially in size, ranging from $n =164$ taxa for Frogs dataset to $n =1178$ taxa for the 1KP plants dataset. To enable a fair comparison of CCI with our $n = 100$ simulations, we restricted each rooted empirical tree down to 100 taxa with proportional sampling protocol to preserve the overall taxon diversity.

For subsampling, let $n$ be the total number of taxa present in the original tree, and let $n_o$ be the number of taxa in some order $o$ or another taxonomic rank; see dataset specific details below. For a target size of $X = 100$, we computed the proportional allocation for the order: $q_o = \frac{n_o}{n} \times X$. Each order was assigned an initial quota $\lfloor q_o \rfloor$. To preserve broad taxonomic coverage, we enforced a minimum quota of 1 for any order that would otherwise receive 0. The remaining taxa were distributed among orders with the largest fractional remainders $(q_o - \lfloor q_o \rfloor)$. If this minimum-quota adjustment caused the total to exceed $X$, we reduced quotas one at a time from orders with the largest quotas until the total quota sum returned to $X = 100$. Taxa were randomly selected at the established frequencies using seed=42. Subsampled trees were output in rooted NEXUS format. Importantly this procedure depends on the taxonomic classification; it does not depend on the rooted reference tree, although the two may be related.

**Bird 10K.** The reference tree was built from the 363-taxon concatenation phylogeny in NEXUS format from [25]. Taxa were classified by order using the supplementary table file `41586_2024_7323_MOESM4_ESM.txt` provided by authors (column “order”). The tree was then proportionally subsampled to 100 taxa at the order level (37 orders in total). Lastly, the subsampled tree was rooted at the remaining species in the Palaeognath outgroup: `Struthio_camelus`, `Casuarius_casuarius`, `Apteryx_owenii`, `Rhea_americana`, `Nothoprocta_ornata`, and `Nothoprocta_pentlandii`.

**Characoid fish.** The reference tree was built from the 356-taxon phylogeny in NEXUS format from [15]. Genera were extracted from the tree leaf labels by using the first underscore-delimited field of each taxon label in the tree (e.g., `acestrocephalus_sardina` yields `acestrocephalus`). Genera were queried against the NCBI Taxonomy database using the Entrez E-utilities API to obtain family-level assignments. The resulting mapping was saved in `characoid-genus-to-family.tsv` (note that Rhamdia was reassigned from Pimelodidae to Heptapteridae). Thirty-one outgroup taxa from 12 non-characoid families were merged into a single “Outgroup” category: two Citharinoidei families (Citharinidae and Distichodontidae), eight Siluriformes families (Astroblepidae, Callichthyidae, Heptapteridae, Loricariidae, Pimelodidae, Pseudopimelodidae, Scoloplacidae, and Trichomycteridae), one Gymnotiformes family (Rhamphichthyidae), and one Cypriniformes family (Cyprinidae). The tree was then proportionally subsampled to 100 taxa at the family level (25 families + outgroup).

**1kp plants.** The reference tree was built from the 1,178-taxon rooted concatenation phylogeny from [13]. Taxa were classified using the 21 group broader clade-based classification provided in the supplementary file `clade -dictionary-edit.tsv` (column 3). The tree was then proportionally subsampled to 100 taxa at this clade level (21 clades in total). Lastly, the subsampled tree was rooted at the 3 remaining species in the Chromista outgroup, labeled `ASZK`, `DBYD`, and `IRZA`.

**Frogs.** The reference tree was built from the 164-taxon dated tree in Newick format from [3]. Taxa were classified by family, extracted from the *last* underscore-delimited field of each taxon label in the tree (e.g., `Acris_crepitans_Hylidae` yields `Hylidae`). Eight non-anura outgroup families (Latimeriidae, Protopteridae, Hominidae, Crocodylidae, Phasianidae, Ichthyophiidae, Hynobiidae, and Cryptobranchidae) were merged into a single “Outgroup” category. The tree was then proportionally subsampled to 100 taxa at the family level (45 families + outgroup).

**Lepidoptera (Butterflies and moths).** The reference tree was built from the 195-taxon rooted phylogeny in Newick format from [10]. Taxa were classified by superfamily, extracted from the first underscore-delimited field of each taxon label in the tree (e.g., `Papilionoidea_Lycaenidae_...` yields `Papilionoidea`). Five non-Lepidopteran outgroup orders (Coleoptera, Diptera, Trichoptera, Mecoptera, and Siphonaptera) were merged into a single “Outgroup” category. The tree was then proportionally subsampled to 100 taxa at the superfamily level (36 superfamilies + outgroup).

Table S1: Published phylogenies used in comparison against Yule-generated trees

| Dataset | Source study | Tree file used | File correctly rooted? / Placement | # Taxa ($n$) | CCI | |
| --- | --- | --- | --- | --- | --- | --- |
| | | | | | Rooted original Tree | Subsampled Tree |
| Bird 10K | [25] | 63K concatenation tree | NO – used Palaeognaths | 363 | 0.09 | 0.22 |
| Characoid fish | [15] | 75-Raxml.tree | YES | 356 | 0.07 | 0.19 |
| 1KP plants | [13] | Best concatenation tree | NO – used Chromista | 1178 | 0.04 | 0.25 |
| Frogs | [3] | Chronogram-164sp.tre | YES | 164 | 0.16 | 0.21 |
| Lepidoptera | [10] | Fig.S13.tre | YES | 195 | 0.18 | 0.32 |

##### 1.1.2 Simulated 100-taxon trees

We generated 10,000 rooted species trees under the Yule model using SimPhy [14] version v1.0.2, with the following command:

```
simphy \
    -rs 10000 \
    -rl f:1 \
    -rg 1 \
    -st f:2000000 \
    -si f:1 \
    -sl f:99 \
    -sb f:0.000001 \
    -sp f:200000 \
    -so f:0.25 \
    -sg f:1 \
    -hs ln:1.5,1 \
    -hl ln:1.2,1 \
    -hg ln:1.4,1 \
    -su e:10000000 \
    -cs 42
```

Each replicate of the 10,000 replicates had a single 100-taxon species tree, corresponding to 99 ingroup taxa plus one outgroup. Although the addition of the outgroup could make the trees slightly more imbalanced than the standard Yule model, it is consistent to (1) prior simulation studies benchmarking species tree reconstruction methods (e.g., 17, 28) and (2) subsampled empirical datasets which include outgroups.

Ten thousand trees were also simulated under Ford's alpha model using `poweRbal` v0.0.1.1 R package from [11], with the command:

```
set.seed(42)
tree <- genTrees(n = 99, Ntrees = 10000, tm = list("ford", alpha))
```

This process was repeated twice, first setting `alpha` to 0.30 and then setting `alpha` to 0.40. As trees were generated with 99 ingroup tips, one outgroup taxon was appended to produce 100-tip tree, consistent with the Yule-generated trees.

##### 1.1.3 CCI calculation

Lastly, the CCI of each simulated and empirical rooted tree was computed using the `treebalance` v1.2.0 R package [4], with command:

```
collessI(tree, method="corrected")
```

#### 1.2 Simulation study and method benchmarking

##### 1.2.1 Simulation of species trees varying tree imbalance (B, I, HI, EI model conditions)

**Simulating rooted topologies under Ford's $\alpha$.** To produce species trees with different levels of imbalance, we simulated rooted tree topologies under Ford's $\alpha$ model [6] using the R package `powerbal` v0.0.1.1 [12] with the following command:

```
set.seed(74937)
for (i in 1:250)
{
    tree <- genFordsAlpha(n = <number of leaves>, alpha = <alpha parameter>)
}
```

setting the number $n$ of taxa to 100 and the $\alpha$ parameter to 0.3, 0.6, and 0.75; this process resulted in 750 rooted topologies in total (250 trees per $\alpha$ parameter).

**Binning of rooted topologies into B, I, HI, and EI model conditions.** We evaluated the imbalance of each simulated rooted tree topology in terms of its Corrected Colless Index (CCI) [2] using the R package `treebalance` v1.2.0 [4], as described above. Trees were then classified into one of four CCI intervals:

**Balanced (B)** $[0, 0.15)$, **Imbalanced (I)** $[0.15, 0.3)$, **Highly Imbalanced (HI)** $[0.3, 0.45)$, and **Extremely Imbalanced (EI)** $[0.45, 0.6)$. For each of the five groups, 50 topologies were randomly selected using seed 74937. Branch lengths were fitted to each of the selected 200 topologies, as described next.

**Fitting branch lengths on a fixed topology under the Yule model to fixed topology.** Simulations under the Ford's $\alpha$ model produce tree topologies without branch lengths, unlike the Yule model; however, branch lengths (in generations) are required for coalescent simulations. We “fit” branch lengths to each (fixed) topology under the Yule model so that branch lengths were comparable across species trees. Specifically, we ran `RevBayes` v1.2.5 [9] with the commands:

```
T <- readTrees("{f}")[1]

n_taxa <- T.ntips()
taxa   <- T.taxa()

timetree ~ dnBirthDeath(lambda=<birth rate>,
                        mu=0,
                        rho=1,
                        rootAge=T.rootAge(),
                        samplingStrategy="uniform",
                        condition="time",
                        taxa=taxa)
timetree.setValue(T)

mymodel = model(timetree)

moves = VectorMoves()
moves.append( mvNodeTimeSlideUniform(timetree, weight=30.0) )

monitors = VectorMonitors()
monitors.append( mnFile(filename="{out_trees}", printgen=50000, timetree) )
monitors.append( mnModel(filename="{out_log}",   printgen=100) )

mymcmc = mcmc(mymodel, moves, monitors)
mymcmc.run(generations=50000)
```

The code above samples branch lengths (node times) under a Birth-Death model conditioning on a fixed rooted tree topology via MCMC. It requires the input starting tree to have ultrametric branch lengths and does not change the species tree height during the MCMC. We initialized the branch lengths of each rooted species tree topology so that it was ultrametric with a height of 2 million generations, described below. Next, we ran `RevBayes`, setting the birth/speciation rate $\lambda$ to $1e-6$, the death/extinction rate $\mu$ to 0, and the taxon sampling fraction $\rho$ to 1. Lastly, we added an outgroup taxa to the output of `RevBayes` using an ingroup/outgroup ratio of 0.25 so that the final species tree was ultrametric with a height of 2.5 million generations. Parameters were set to match the Yule model species tree simulations with SimPhy from previous studies, except that the ingroup/outgroup ratio was lowered from 1 to 0.25 so that the ingroup was more closely related to the outgroup.

**Initializing ultrametric branch lengths on a fixed rooted topology.** Ultrametric branch lengths were initialized on a fixed rooted topology with the following steps:

1. First, all internal edges of a tree were assigned unique IDs and initialized to have edge length zero. Terminal edges were assigned edge length one. The IDs of internal edges on the path from the root to each leaf were recorded as a “root-to-leaf path”.

2. Second, leaves were sorted in descending order by the number of internal edges on their root-to-leaf paths.

3. For each leaf in sorted order, if its distance from the root is less than the desired height of the species tree, then the remaining height was distributed evenly across all zero-valued internal edges on its root-to-leaf path.

4. For each leaf in any order, its terminal edge was extended so that the root-to-leaf path distance equals the desired species tree height, denoted $h_{st}$.

As an example, consider initializing branch lengths for a species tree with rooted topology $(((A, B), C), D)$;. After step 2, the list of sorted leaves is either $[A, B, C, D]$ or $[B, A, C, D]$. After processing leaf $A$ or $B$ in step 3, there are two internal edges each with length $\frac{h_{st}-1}{2}$. Nothing is done for step 3. In step 4, the lengths of the terminal edges incident to $C$ and $D$ must be extended so that their terminal edge length is $h_{st} - \frac{h_{st}-1}{2}$ and $h_{st}$ respectively; this ensures the final tree is ultrametric with the desired height.

##### 1.2.2 Simulation of species trees under the Yule model with SimPhy (SB model condition)

Many studies evaluate methods on datasets simulated from Yule model species trees. The ASTRAL family of methods [17, 28, 26, 27], in particular, bench mark methods on species trees simulated under the Yule model with SimPhy [14], which requires setting (1) the number of ingroup taxa, (2) the species tree height for the ingroup taxa (in generations), (3) the speciation (i.e., birth) rate, and (4) the ratio between the ingroup and added outgroup taxon. To facilitate comparisons between our results and those presented in prior studies, we simulated species trees based on the ASTRAL-II and CASTER studies. Specifically, we ran `SimPhy` v1.0.2 [14] with the following command:

```
simphy \
    -rs 200 \
    -rl f:5000 \
    -rg 1 \
    -st f:<species tree height for ingroup taxa in generations> \
    -si f:1 \
    -sl f:<number of ingroup taxa> \
    -sb f:<speciation rate> \
    -so f:<ingroup to outgroup ratio> \
    -sp f:200000 \
    -sg f:1 \
    -hs ln:1.5,1 \
    -hl ln:1.2,1 \
    -hg ln:1.4,1 \
    -su e:10000000 \
    -cs 74937
```

This command produced 200 replicate species trees, each with 5000 gene trees. In our experiment, the number of ingroup taxa was set to 100, the species tree height was set to 2 million generations, the birth rate was set to $1e - 6$, and the ingroup/outgroup ratio to 0.25. These parameter settings are identical to used in the ASTRAL-II study [17] for the model condition referred to as “100 taxa / 2M / 1e-06” except that ingroup/outgroup ratio was reduced from 1 to 0.25 so that the outgroup taxon was less divergent from the ingroup (the settings also match those from the Ford's *alpha* simulations described above). Simulated gene trees were discarded and 50 of the 200 replicate species trees were selected at random with seed 74937 to be carried forward in downstream analyses.

##### 1.2.3 Gene tree simulation and selection of 20 species trees per model condition

Next, the initial set of 250 species trees (50 per tree shape model condition) were used to simulate gene trees under the Multi-Species Coalescent (MSC) model. This was done using `SimPhy` v1.0.2 with the following command:

```
    simphy \
    -s <input species tree replicate> \
    -rl f:5000 \
    -rg 1 \
    -sp f:200000 \
    -hs ln:1.5,1 \
    -hl ln:1.2,1 \
    -hg ln:1.4,1 \
    -su e:10000000 \
    -cs <seed replicate>
    -o <output path>
```

which is the same command used for the simulations of Yule model species trees, except that the rooted species tree (both topology and branch lengths in generations) are provided using the `-s` option. The effective population size was set to 200,000, the tree wide substitution rate was drawn from an exponential distribution, parameterized by 10 million, and branch length modifiers were used; these settings are consistent with the ASTRAL-II study (see Table S4 in 17). The number of gene trees was set to 5,000. The seed for each of the 50 replicates per model condition was generated with the following Python code:

```
import random
random.seed(293745)
seedlist = []
for i in range(50):
    seed = random_number = random.randint(0,4294967295)
    seedlist.append(seed)
print(seedlist)
[4101001490, 739400717, 1152690129, 1706787942, 2476384550, 3649613600, 3720858913, 2905289116,
    2367000813, 3988768846, 2016607751, 1177032069, 3817353971, 2778236098, 1813091835,
    2799651389, 458373600, 2232413850, 1591854836, 3063099831, 776514689, 3072882181, 1812412324,
     4209987102, 1121081042, 590784655, 1897125381, 1118457663, 2880070944, 1704298417,
    3153455460, 1632255502, 2593301495, 1174796139, 2654137742, 1872616976, 2546837038, 26941714,
     3883565947, 4179852368, 1624422785, 4019094115, 808364857, 272279623, 324778423, 2048161442,
     1854654123, 4130444672, 1844179517, 2147360958]
```

Note that all tree shape model conditions were given the same seed for replicate one, two, and so on.

To avoided retaining species trees whose simulated gene trees had either excessively low or excessively high levels of evolutionary divergence among taxa, as discussed by [17], we computed the diameter of each gene tree (i.e., the maximum leaf-to-leaf distance, with branch lengths in the expected number of substitutions per site, between all pairs of leaves) and then discarded replicates if the average gene tree diameter was less than 0.5 or greater than 1.5. Of the remaining replicate species trees, 20 were selected at random for each tree shape model condition. Overall, our simulation protocol resulted in 100 replicate species trees, 20 per tree shape model condition, each with an associated with 5,000 gene trees.

##### 1.2.4 Simulation of DNA sequences from gene trees

For each gene tree, DNA sequences of length 1000 nucleotides were simulated under the GTR+GAMMA model using INDELible v1.03 [5] with the following command:

```
indelible control.txt
```

where a new control.txt is generated for each species tree replicate. A representative control.txt file is shown below.

```
[TYPE] NUCLEOTIDE 1
[MODEL] GTR0001
        [submodel]  GTR 0.220546 0.066431 0.078923 0.112907 0.208809
        [statefreq] 0.210259 0.199852 0.352637 0.237253
        [rates] 0 0.202207 0
...
[MODEL] GTR5000
        [submodel]  GTR 0.324941 0.018126 0.092986 0.161598 0.036271
        [statefreq] 0.216013 0.191973 0.413441 0.178574
        [rates] 0 0.616855 0
[SETTINGS]
[randomseed] 2478
[fileperrep] FALSE
[TREE] T0001 <gene tree 0001 in newick string format>
...
[TREE] T5000 <gene tree 5000 in newick string format>
[PARTITIONS] T0001 [T0001 GTR0001 2000]
...
[PARTITIONS] T5000 [T5000 GTR5000 2000]
[EVOLVE] T0001 1 0001
...
T5000 1 5000
```

The model parameters in each control file were randomly drawn from a distribution, following the protocol used in the ASTRAL-II study [17]. Specifically, base frequencies for A,C,G,T were sampled from a Dirchlet(36,26,28,32) distribution, and GTR substitution matrices were similarly drawn from a Dirchlet(16,3,5,5,6,15) distribution. The shape parameter $\alpha$ for the gamma-distributed rates across sites was drawn from an exponential distribution with rate 1.2, discarding values below 0.1. The same seed (2478) was used in all INDELible simulations, same as in the ASTRAL-II study. The output DNA sequences from INDELible were correctly aligned as the GTR+GAMMA model does not include insertions or deletions. Lastly, DNA sequences were **truncated to 125 bp**.

##### 1.2.5 Gene tree estimation

Gene trees were estimated under the GTR+GAMMA model using IQ-TREE2 v2.4.0 [16] with the following command:

```
iqtree2 -s [input gene alignment]  -m GTR+F+G4  -abayes -T 1
```

This command also estimates abayes branch support [1], which is a value between 0.333 and 1. Importantly, IQ-TREE2 refines polytomies due to identical DNA sequences, and the support value is missing from these branches. After setting missing support values to 0.333, we contracted branches with abayes support less than 0.4, which is close to 10% support after converting to a percentage with the following equation:

$$adjusted\_percent\_support = 100 \times \frac{abayes\_support - \frac{1}{3}}{1 - \frac{1}{3}} \tag{1}$$

Ultra-low supported branches (<10%) were contracted prior to running ASTRAL-III, as recommended by [28, 23]. This was done using the Python package treeswift v1.1.45 [18] with the following commands:

```
tree = treeswift.read_tree_newick(file path)
for node in tree.traverse_postorder():
    if not node.is_leaf() and node != tree.root:
        support = float(node.label)
        if support < threshold:
            node.contract()
```

All other summary methods were given the binary gene trees as input.

##### 1.2.6 Beyond the baseline simulation

The simulation described above is henceforth referred to as the **baseline** simulation or `base` for short because it was used as a starting point for exploring the impact of various parameter settings. The species trees, both topologies and branch lengths, for each replicate in the five tree shape model conditions are fixed across all of the experiments described below.

**Experiment `base_noMod`** is the same as the baseline but gene tree branch rate modifiers are disabled. Specifically, gene trees were re-simulated under the MSC using the SimPhy command as the baseline but removing options: `-hs ln:1.5,1 -hl ln:1.2,1 -hg ln:1.4,1`. After, the simulation proceeded as described for the baseline.

**Experiment `base_revILS`** modifies the population size setting relative to the baseline so that the level of ILS decreases with tree imbalance condition. Specifically, gene trees were re-simulated under the MSC using the same SimPhy command as the baseline but the option `-sp f:200000` was changed, replacing 200,000 with the population sizes from Table S2. After, the simulation proceeded as described for the baseline.

Table S2: Setting population size based on tree shape model condition to reverse ILS level

| | **SB** | **B** | **I** | **HI** | **EI** |
| --- | --- | --- | --- | --- | --- |
| Population size | 800,000 | 400,000 | 200,000 | 95,000 | 40,000 |

**Experiment `base_revILS_revGTEE`** reverses GTEE in addition to ILS by modifying the sequence length setting. Gene trees and DNA sequences were taken from the `base_revILS` experiment. However, instead of truncating DNA sequences to 125 bp per gene, 125 is replaced with the sequence lengths from Table S3.

Table S3: Setting DNA sequence length based on tree shape model condition to reverse GTEE level

| | **SB** | **B** | **I** | **HI** | **EI** |
|---|---|---|---|---|---|
| Sequence length (bp) | 50 | 85 | 125 | 200 | 400 |

##### 1.2.7 Assessment of simulated species trees

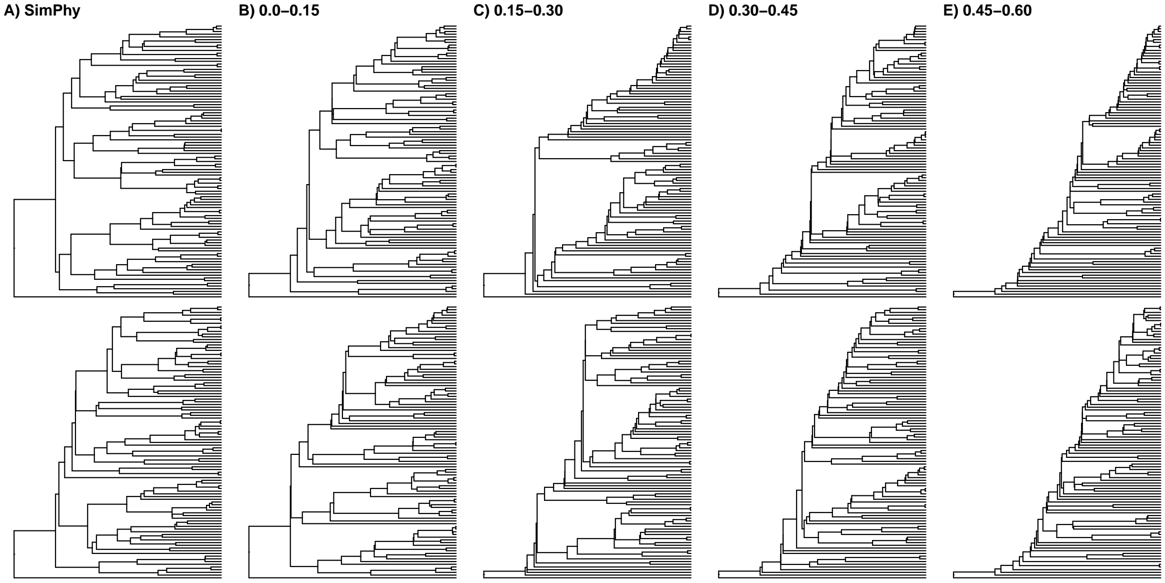

Figure S1: **Representative species trees across species tree shape model conditions.** Each panel (column) displays two species trees sampled from each of the five model conditions: SB, B, I, HI, and EI (going from left to right).

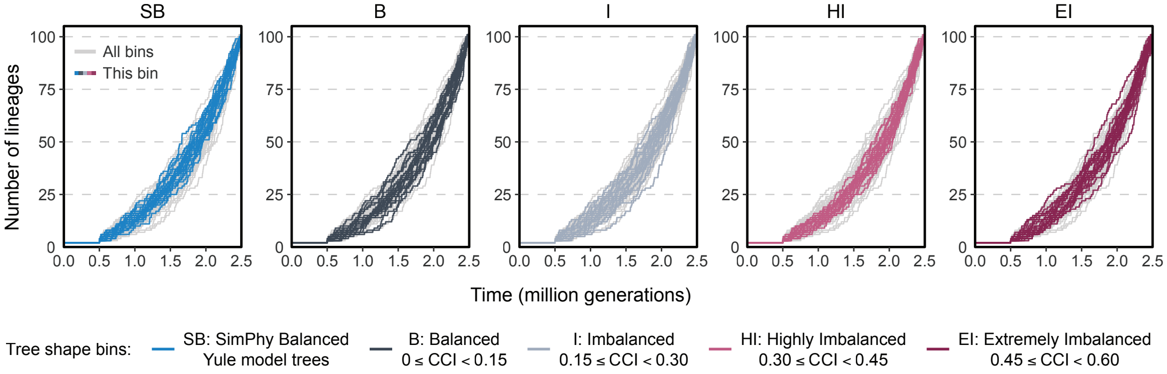

Figure S2: **Lineage-through-time (LTT) plots for simulated species trees.** Each curve represents the accumulation of lineages over time for a single simulated species tree and is colored by the tree shape model condition. The $x$-axis shows time (in generations), and the $y$-axis shows the number of extant lineages at each time point.

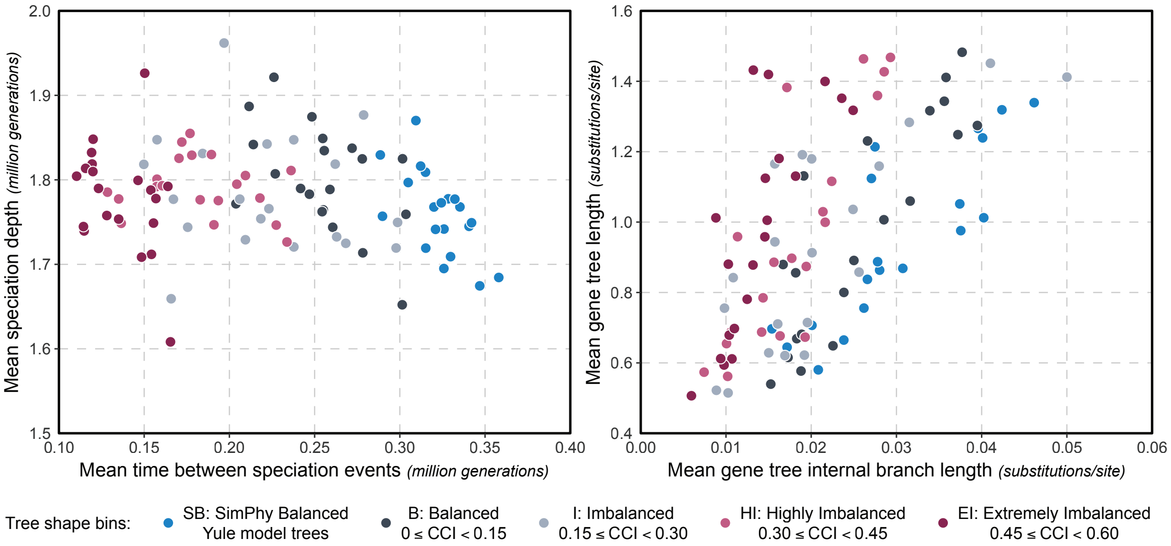

Figure S3: **Branch lengths of simulated species trees and true gene trees.** Each point represents a simulated species tree (replicate), colored by species tree shape model condition. All trees include the outgroup. *Left:* Mean speciation depth versus mean time between speciation events for the simulated species trees. Mean speciation depth ($y$-axis) is the average distance between the root and each speciation event (i.e., internal node) in the species tree. Mean time between speciation events ($x$-axis) is the average internal edge length in the species tree. This plot is based on Figure 1 in [20]. *Right:* Mean gene tree length versus mean internal branch length for the true gene trees of the `base` model condition. The $y$-axis shows the diameter of each true gene tree with branch lengths in expected number of substitutions per site (i.e., the maximum path distance between any pair of leaves). The $x$-axis shows the mean length of internal branches in a true gene tree. Both are averaged across the first 3000 gene trees.

##### 1.2.8 Assessment of ILS and GTEE across experiments

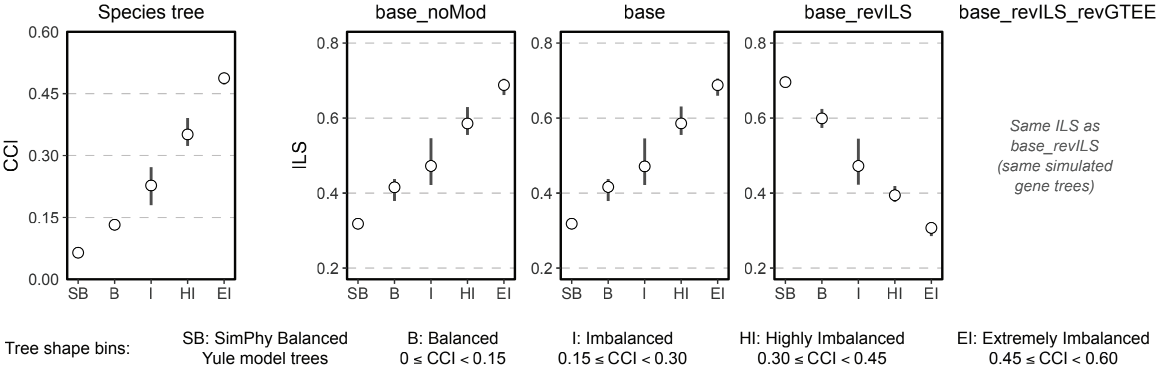

Figure S4: **ILS versus species tree imbalance model condition.** *Leftmost panel*: Corrected Colless Index (CCI) of the true species tree in each bin, computed without the single taxon outgroup. All experiments (`base`, `base_noMod`, `base_revILS`, and `base_revILS_revGTEE`) share the same set of true species trees. *Remaining*: ILS level for each experiment, computed using the normalized RF distance between each true gene tree and the species tree, averaged across 3,000 gene trees of a replicate. Points are medians across the 20 replicates in each bin. Bars represent the interquartile range (Q1-Q3).

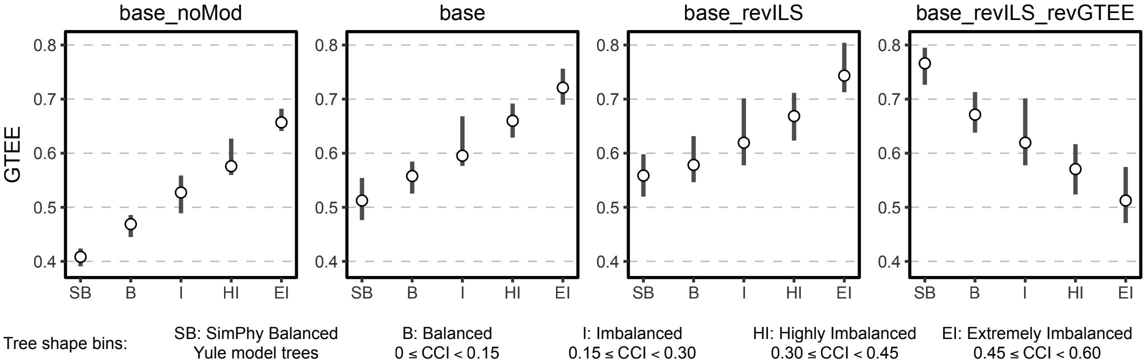

Figure S5: **GTEE versus species tree imbalance model condition.** All experiments (`base`, `base_noMod`, `base_revILS`, and `base_revILS_revGTEE`) share the same set of true species trees. GTEE is calculated using the normalized RF distance between each true gene tree and its corresponding estimated gene tree, averaged over 3,000 pairs of a replicate. Points are medians across the 20 replicates in each tree shape model condition. Bars represent the interquartile range (Q1-Q3).

##### 1.2.9 Species tree estimation

Species trees were estimated from the first 3000 loci.

**ASTRAL-III.** ASTRAL-III [28] was downloaded from `https://github.com/smirarab/ASTRAL` (commit 068a4b2) and built from source on an EPYC-7313 compute node. ASTRAL-III was run after contracting branches in gene trees with less than 0.4 abayes support with the following command:

```
java -jar astral.5.7.8.jar -t 0 \
     -i [input contracted gene trees] \
     -o [output species tree] \
     &> [output log file]
```

**ASTRAL-IV.** ASTRAL-IV [26] was downloaded from `https://github.com/chaoszhang/ASTER` (commit 7f16ddd) and built from source on an EPYC-7313 compute node. ASTRAL-IV (no weighting) v1.22.4.6 was run using the following command:

```
astral4 -u 0 \
        -t 16 \
        -i [input gene trees] \
        -o [output species tree] \
        &> [output log file]
```

The `-u 0` option turns of branch support calculations.

**Weighted ASTRAL-IV.** Weighted ASTRAL-IV (hybrid weighting) v1.22.3.7 was run using the following command:

```
astral-hybrid --bayes \
              -u 0  \
              -t 16 \
              -i [input gene trees] \
              -o [output species tree] \
              &> [output log file]
```

**TREE-QMC.** TREE-QMC [7] was downloaded from `https://github.com/molloy-lab/TREE-QMC` (commit da4c498) and built from source on an EPYC-7313 compute node. TREE-QMC v3.0.5 was run using the following command:

```
tree-qmc -w f \
         -i [input gene trees] \
         -o [output species tree] \
         &> [output log file]
```

**Weighted TREE-QMC.** Weighted TREE-QMC [8] version 3.0.5 (commit da4c498) was run using the following command:

```
tree-qmc -w h \
         --bayes \
         -i [input gene trees] \
         -o [output species tree] \
         &> [output log file]
```

**CASTER-SITE.** CASTER-SITE [27] was downloaded from `https://github.com/chaoszhang/ASTER` (commit 7f16ddd) and built from source on an EPYC-7313 compute node. CASTER-SITE v1.22.2.5 was run using the following command:

```
caster-site -u 0 \
            -t 16 \
            -i [path list of gene alignment files]
            -o [output species tree]
            &> [output log file]
```

**CASTER-PAIR.** CASTER-PAIR [27] was downloaded from `https://github.com/chaoszhang/ASTER` (commit 7f16ddd) and built from source on an EPYC-7313 compute node. CASTER-PAIR v1.22.0.6 was run using the following command:

```
caster-pair -u 0 \
            -t 16 \
            -i [path list of gene alignment files]
            -o [output species tree]
            &> [output log file]
```

**Partitioned Concatenation with IQ-TREE.** IQ-TREE-2[16] was downloaded from `https://github.com/iqtree/iqtree2/releases/download/v2.4.0/iqtree-2.4.0-Linux-intel.tar.gz` and built from source on an EPYC-7313 compute node. IQ-TREE v2.4.0 was run using the following command:

```
iqtree2 -p [path to folder containing gene alignments]
        -m [GTR+F+G4+MERGE]
        -T 16
```

##### 1.2.10 Evaluation of species tree error

Species tree error was quantified as the normalized Robinson-Foulds (RF) distance [21] between each (unrooted) true and (unrooted) estimated species tree using the `phangorn` package v2.12.1 in R [22] with following commands:

```
true_tree <- unroot(true_tree)
est_tree <- unroot(est_tree)
rf_dist <- RF.dist(true_tree, est_tree)
n_leaves <- length(true_tree$tip.label)
max_rf <- 2 * (n_leaves - 3)
```

##### 1.2.11 Evaluation of estimated species tree shape

Tree shape was quantified using CCI, after rooting estimated trees at the outgroup taxon and removing it (the outgroup taxon was also removed from the true trees). These calculations were performed using the `ape` R package v5.8.1 [19] and the `treebalance` R package v1.2.0 [4] with following commands:

```
est_tree <- root(est_tree, outgroup = [outgroup label], resolve.root = TRUE)
est_tree <- drop.tip(est_tree, [outgroup label])
true_tree <- drop.tip(true_tree, [outgroup label])
diff <- collessI(est_tree, method = "corrected") - collessI(true_tree, method = "corrected")
```

We report the percent difference:

$$100 \times \frac{CCI(T) - CCI(T^*)}{CCI(T^*)} \tag{2}$$

where $T$ is the estimated species tree and $T^*$ is the true species tree. Thus, positive percentages indicate the estimated tree has higher CCI and thus is more imbalanced than true tree.

##### 1.2.12 Tree scoring using CASTER-site and CASTER-pair

To investigate whether differences among estimated species trees reflected preferences of the methods' objective functions, we scored estimated species trees using the objective functions implemented in CASTER-pair and CASTER-site. For the latter, each tree was scored with the following command:

```
caster-site -t [THREADS] \
            -r 1 \
            -s 0 \
            -o [output tree file] \
            -c [input species tree input to be scored] \
            [input concatenated alignment file]
```

The same command was used for CASTER-pair but switching the method call. We report the percent difference:

$$100 \times \frac{s_M(T_M) - s_M(T)}{s_M(T_M)} \tag{3}$$

where $s_M$ is an objective function $s_M$, $M$ is a method that seeks a tree to optimize the objective function, $T_M$ is the tree returned by $M$, and $T$ is some other tree. Negative percentages indicate the the method $M$ is successful at optimizing its objective function at least relative to the trees found by other methods.

##### 1.2.13 Assessment of gene tree imbalance

We compared the shape of the true and estimated gene trees to each other and the true species tree, similar to [24]. An issue in performing this analysis is that estimated gene trees must be rooted. If the root of the true gene tree is the taxon outgroup, this is easy; otherwise, it may not be possible to root the estimated tree to match the tree gene tree. To simplify the analysis, we excluded a locus if its true gene tree was not rooted at the taxon outgroup. The rooting of the true gene tree was checked using the textttape v5.8.1 R package, with the following command:

```
ingroup <- setdiff(tree$tip.label, [outgroup])
passed  <- is.monophyletic([gene tree], ingroup)
```

The number and proportion of true gene trees that fail the rooting check are summarized in Table S4.

Table S4: **Summary of loci dropped from the gene tree shape analysis because the ingroup was not monophyletic in the tree gene tree.** Total failed is the number of true gene trees that failed the rooting check (out of 60,000 because each of the five tree model conditions contains 20 replicates and each replicate has 3,000 loci). Failed per replicate is the the number of failures (out of 3,000) per replicate, averaged across all 20 replicates per model condition (standard deviation is also given). Mean failed is the percentage of true failures (out of 3,000), average across all 20 replicates per model condition.

| Tree-shape bin | Total failed | Failed per replicate | Mean failed (%) |
| --- | ---: | ---: | ---: |
| *`Base` experiment* | | | |
| SB | 6,058 | $302.90 \pm 40.76$ | 10.097 |
| B | 5,788 | $289.40 \pm 39.57$ | 9.647 |
| I | 5,938 | $296.90 \pm 47.78$ | 9.897 |
| HI | 5,658 | $282.90 \pm 36.55$ | 9.430 |
| EI | 5,437 | $271.85 \pm 40.96$ | 9.062 |
| *`base_RevILS` and `base_revILS_revGTEE` experiments* | | | |
| SB | 44,654 | $2232.70 \pm 54.84$ | 74.423 |
| B | 23,041 | $1152.05 \pm 97.24$ | 38.402 |
| I | 5,738 | $286.90 \pm 46.10$ | 9.563 |
| HI | 323 | $16.15 \pm 3.96$ | 0.538 |
| EI | 1 | $0.05 \pm 0.22$ | 0.002 |
| *`base_noMod` experiment* | | | |
| SB | 6,168 | $308.40 \pm 35.80$ | 10.280 |
| B | 5,818 | $290.90 \pm 41.69$ | 9.697 |
| I | 5,825 | $291.25 \pm 45.05$ | 9.708 |
| HI | 5,769 | $288.45 \pm 34.61$ | 9.615 |
| EI | 5,325 | $266.25 \pm 36.71$ | 8.875 |

#### 1.3 Analysis of subsampled empirical phylogenomic datasets

We analyzed four of the five published phylogenomic datasets studied in Section S1 restricted to the same subsampled 100 taxa (note that Lepidoptera [10] was excluded as only the AA gene alignments were available and CASTER is designed for NT gene alignments).

**Bird 10k.** Gene trees and sequence alignments for the bird dataset were downloaded (link to alignments,link to gene trees) and restricted to 100 taxa. Any branch lengths and support values were removed and then re-estimated using IQ-TREE2 with command:

```
iqtree2 -s [input pruned gene alignment] \
        -te [input pruned gene tree topology] \
        -m MFP -keep-ident -abayes -T 1
```

Substitution models were selected using IQ-TREE's ModelFinder, consistent with the original study.

**Fish.** Gene sequence alignments were downloaded (link to alignments) and restricted to 100 taxa. Because gene trees were not provided by the original study, gene trees were estimated from the pruned alignments using IQ-TREE-2 with command:

```
iqtree2 -s [input pruned gene alignment] \
        -m GTR+G -abayes -T 1
```

The GTR+G model was used, consistent with the original study.

**1kp plants.** Gene trees and sequence alignments were downloaded (link to gene treeslink to sequences) and restricted to 100 taxa. Specifically, we used DNA alignments that were derived from amino acid sequence alignments with third codon positions removed. Any branch lengths and support values were removed and re-estimated using IQTREE2 with command:

```
iqtree2 -s [input pruned gene alignment] \
        -te [input pruned gene tree topology] \
        -m "GTR+G4" -keep-ident -abayes -T 1
```

The GTR+G model was used, consistent with the original study.

**Frogs.** Gene trees and sequence alignments were downloaded (link to both gene trees and alignments) and restricted to 100 taxa. We used the 164 species dataset, as in Section 1.1.1. Any branch lengths and support values were removed and re-estimated using IQTREE-2 with command:

```
iqtree2 -s [input pruned gene alignment] \
        -te [input pruned gene tree topology] \
        -m GTR+G+I -keep-ident -abayes -T 1
```

The GTR+G+I model was used consistent with the original study.

**Dataset properties.** The basic properties of each empirical dataset after taxon pruning are summarized in Table S5. Gene tree branch support is summarized in Table S6. We also reported how strongly gene trees disagree with the reference concatenation tree, created in Section S1, with two metrics: the normalized RF distance (nRF) and support-weighted false positive rate (swFPR). The goal of swFPR is to disentangle differences from low support branches by weighting each (internal) edge in the gene tree edge by its support value, normalized to the 0 to 1 interval via Equation 1. For a gene tree $g$ and the reference species tree $S$, both restricted to their shared taxa, the support-weighted FPR is

$$swFPR(g, S) = \frac{\sum_{e \in E(g): bip(e) \notin bip(S)} w(e)}{\sum_{e \in E(g)} w(e)}$$

where $E(g)$ is the set of internal edges of $g$, $w(e)$ is the weight of edge $e$ in $g$, $bip(t)$ is the bipartition induced by edge $t$. Note that nRF can be computed with the same formula but setting all weights to 1.

| | | | | Total | | Locus | | | Loci / |
|---|---|---|---|---|---|---|---|---|---|
| Dataset | Marker type | # taxa | # loci | Length | Length | # PI sites | Gap | Occupancy | taxon (min) |
| Birds | Intergenic | 100 | 63,036 | 63,036,000 | $1000 \pm 0$ | $752 \pm 117$ | 10% | 93% | 58,575 (46,813) |
| Fish | UCE | 100 | 1,141 | 345,179 | $303 \pm 124$ | $86 \pm 37$ | 22% | 83% | 942 (572) |
| Plants | Protein-coding | 100 | 410 | 311,148 | $759 \pm 407$ | $549 \pm 300$ | 22% | 77% | 315 (106) |
| Frogs | Protein-coding | 100 | 95 | 88,302 | $930 \pm 266$ | $481 \pm 162$ | 1% | 89% | 85 (14) |

Table S5: **Dataset properties for subsampled empirical phylogenomic datasets.** Total length is the number of sites in the concatenated alignment. Locus length is the number of columns in the locus alignment, averaged across all loci (standard deviation also shown). # of PI sites is the number of parsimony-informative sites in the locus alignment, averaged across all loci (standard deviation also shown). A site (column) was considered parsimony-informative if it included at least two distinct nucleic acid states, each appearing at least twice. Gaps is the percentage of missing (`N`) and gap (`-`) states in the locus alignment, averaged across all loci. Occupancy is the percentage of the 100 taxa that appear in each locus, averaged across all loci. Last column is the number of loci each taxon appeared in, averaged across all taxa (the minimum number of loci per taxa is in parentheses).

| Dataset | aBayes support | nRF to ref | swFPR to ref |
|---|---|---|---|
| Birds | $0.60 \pm 0.05$ | $0.462 \pm 0.057$ | $0.270 \pm 0.056$ |
| Fish | $0.43 \pm 0.11$ | $0.725 \pm 0.103$ | $0.542 \pm 0.119$ |
| Plants | $0.59 \pm 0.08$ | $0.319 \pm 0.119$ | $0.182 \pm 0.100$ |
| Frogs | $0.73 \pm 0.06$ | $0.324 \pm 0.073$ | $0.197 \pm 0.069$ |

Table S6: **Gene tree properties for subsampled empirical phylogenomic datasets.** Abayes support is averaged across all branches in the gene tree and then average across loci. nRF is the normalized RF distance between each estimated gene tree and the reference concatenation tree, averaged across all loci. swFPR is similar but weights each branch in the gene tree by its support (rather than by 1) to downweight differences from low support branches. Standard deviation across loci is also reported.

**Species tree estimation.** Species trees were estimated with six methods: ASTRAL-IV (weighted and unweighted), TREE-QMC (weighted and unweighted), and CASTER (site and pair) using the same commands in Section 1.2.9 except that we enabled branch support in all methods. Specifically, we added `--support` for TREE-QMC (weighted and unweighted) and changed `-u 0` to `-u 1` for ASTRAL-IV (weighted and unweighted) and CASTER (site and pair).

**Comparison to reference concatenation tree.** Estimated species trees were compared to the reference concatenation tree in terms of topological differences and tree shape, after rooting estimated species trees at the outgroup. Tree shape was evaluated with three indices using `treebalance` v1.2.0 R package. CCI was computed with the command in Section S1. Sackin index was computed with command:

```
sackinI(tree)
```

Symmetry nodes index was computed with command:

```
symNodesI(tree)
```

### 2 Supplemental Results

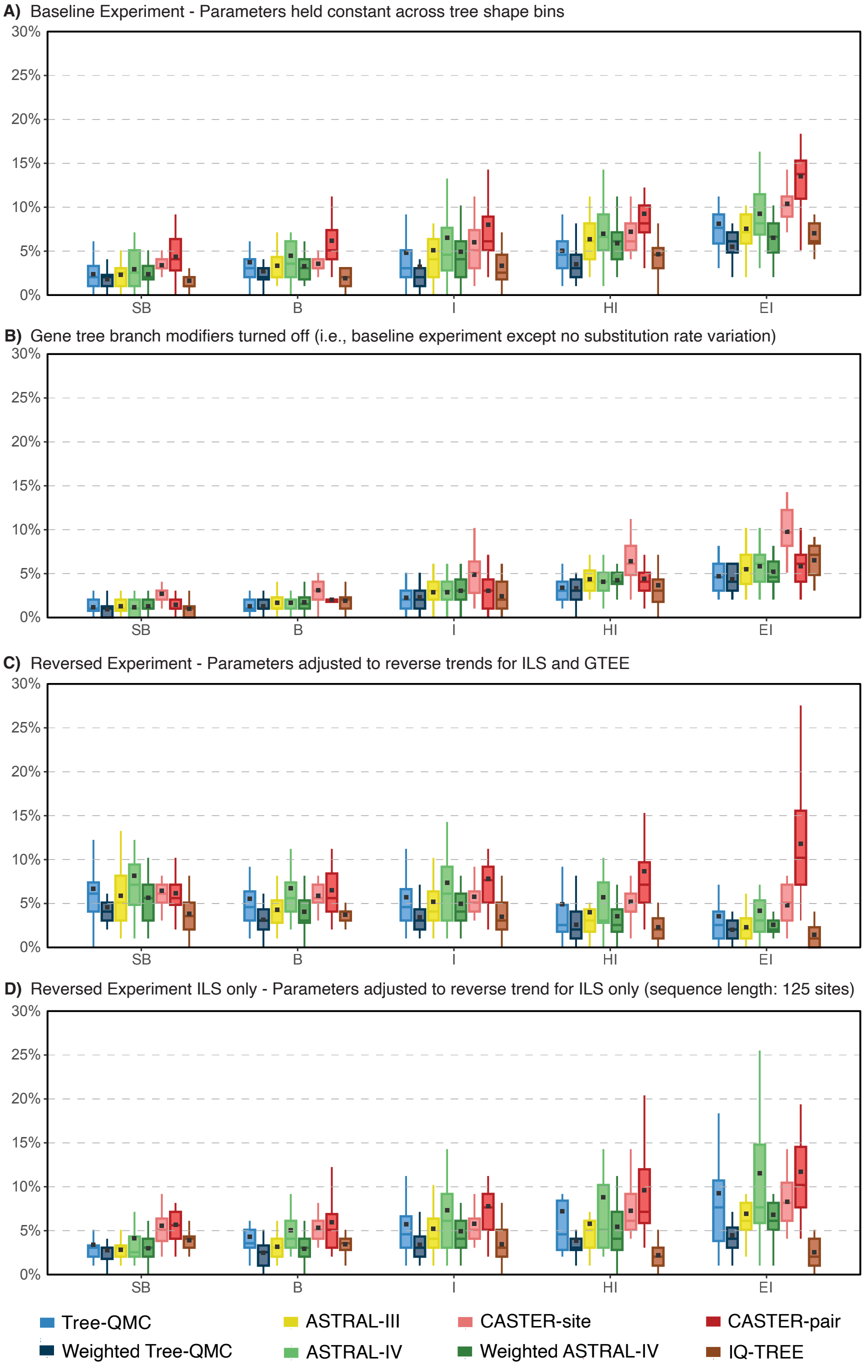

Figure S6: **Species tree error for simulated datasets.** The $y$-axis shows species tree estimation error measured as the normalized RF distance between the estimated species tree and the true species tree. Boxplots summarize the performance of each method within the five species tree shape model conditions, each with 20 replicates ($x$-axis). Each box spans the interquartile range (Q1 to Q3), the horizontal line inside the box marks the median, and the whiskers extend to the most extreme value within $1.5 \times$ IQR. Black square indicates the mean. Subfigures A, B, C, and D correspond to `base`, `base_noMod`, `base_revILS_revGTEE`, and `base_revILS`, experiments, respectively.

**Species tree branch support estimation.** We estimated branch support on fixed trees with three software packages: ASTRAL-III, CASTER-site, CASTER-pair, and IQ-TREE2 (aBayes). ASTRAL-III was run with the command:

```
java -jar -i <input gene trees> \
          -q <species tree to be rescored> \
          -t 2 \
          -o <output file path> \
          > <log file path> 2>&1
```

CASTER-site was run with the command:

```
caster-site -t <threads> \
            -r 1 -s 0 \
            -o <output tree file> \
            -c <species tree to be rescored> \
            <input FASTA file list> \
            > <log file path> 2>&1
```

CASTER-pair was run with the same command as CASTER-site. IQ-TREE2 was run with the command:

```
iqtree2 \
    -p <loci partitions nexus file which gives path to each gene sequence alignment and model to
        use> \
    -te <input species tree> \
    -abayes -keep-ident -T 16 \
    --prefix <output file prefix>
```

IQ-TREE always threw an error for all analyses of the bird dataset and thus is not reported; see this representative error message:

```
Testing tree branches by aBayes parametric test...
Alternative NNI shows better log-likelihood -1464887411.213 > -1464889884.556
Alternative NNI shows better log-likelihood -1464888803.155 > -1464889884.556
-1464928212.525 -1464928212.526
ERROR: phylosupertree.cpp:761: virtual void PhyloSuperTree::computePatternLikelihood(double*,
    double*, double*, SiteLoglType): Assertion ‘fabs(sum_logl - *cur_logl) < 0.001’ failed.
ERROR: STACK TRACE FOR DEBUGGING:
ERROR:
ERROR: *** IQ-TREE CRASHES WITH SIGNAL ABORTED
ERROR: *** For bug report please send to developers:
ERROR: ***    Log file: /fs/cbcb-lab/ekmolloy/yliu1276/final_bio/full_data/birds/estimated-
    species-trees/rescored_iqtree_abayes/reference.log
ERROR: ***    Alignment files (if possible)
```

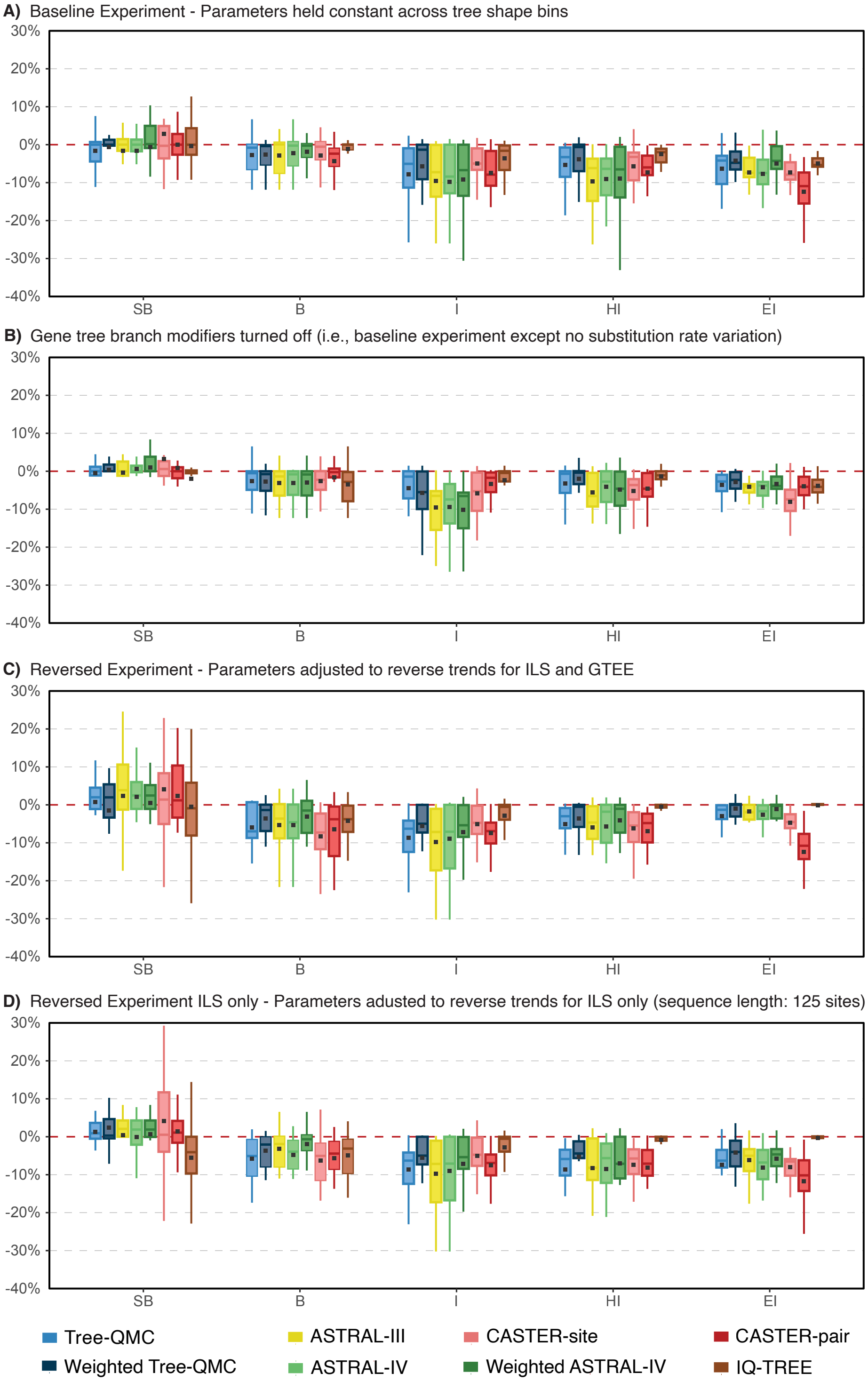

Figure S7: **Species tree shape differences for simulated datasets.** The $y$-axis shows the change in the Colless index between the estimated and true species trees computed via Equation 2. <u>Negative values</u> indicate the <u>estimated tree is more balanced</u> than the true tree, while positive values indicate the estimated tree is more imbalanced than the true tree. Subfigures A, B, C, and D correspond to `base`, `base_noMod`, `base_revILS_revGTEE`, and `base_revILS` experiments, respectively.

Table S7: **Number of high supported branches across methods for empirical datasets.** Proportions of high-support bipartitions in trees estimated by each method. Proportion of bipartitions unique i.e. found only in a single tree out of the seven total (including reference). Proportion of bipartitions found by the reference, at least one summary method, and at least one CASTER method. Normalization is by $n - 3 = 97$ internal bipartitions for $n = 100$ taxa. Raw bipartition count in parentheses.

| Method | aBayes ($> 0.9$) | local PP ($> 0.9$) | C-site ($> 90$) | C-pair ($> 90$) | Unique | All Classes |
|---|---|---|---|---|---|---|
| *Birds (63,036 genes, 63,036,000 sites) – gt het: 0.46, 0.27* | | | | | | |
| Reference | NA | 0.928 (90) | 0.918 (89) | 0.907 (88) | 0.010 (1) | **0.866 (84)** |
| TREE-QMC | NA | 0.959 (93) | 0.928 (90) | 0.918 (89) | 0.021 (2) | 0.856 (83) |
| wTREE-QMC | NA | 0.959 (93) | 0.938 (91) | 0.928 (90) | 0.021 (2) | 0.856 (83) |
| ASTRAL-IV | NA | **0.990** (96) | 0.928 (90) | 0.928 (90) | 0.021 (2) | **0.866 (84)** |
| wASTRAL | NA | 0.979 (95) | 0.928 (90) | 0.918 (89) | **0.000 (0)** | **0.866 (84)** |
| CASTER-site | NA | 0.918 (89) | **1.000 (97)** | **0.969 (94)** | 0.031 (3) | 0.856 (83) |
| CASTER-pair | NA | 0.938 (91) | 0.969 (94) | **0.969 (94)** | 0.021 (2) | **0.866 (84)** |
| *Fish (1,141 genes, 345,179 sites) – gt het: 0.73, 0.54* | | | | | | |
| Reference | **0.959 (93)** | 0.835 (81) | 0.794 (77) | 0.804 (78) | 0.031 (3) | **0.845 (82)** |
| TREE-QMC | 0.938 (91) | 0.866 (84) | 0.804 (78) | 0.825 (80) | 0.010 (1) | 0.835 (81) |
| wTREE-QMC | **0.959 (93)** | **0.876 (85)** | 0.814 (79) | 0.835 (81) | 0.010 (1) | **0.845 (82)** |
| ASTRAL-IV | **0.959 (93)** | 0.866 (84) | **0.825 (80)** | 0.835 (81) | **0.000 (0)** | **0.845 (82)** |
| wASTRAL | 0.928 (90) | 0.866 (84) | 0.814 (79) | 0.835 (81) | 0.031 (3) | 0.835 (81) |
| CASTER-site | 0.918 (89) | 0.804 (78) | 0.814 (79) | 0.856 (83) | 0.041 (4) | **0.845 (82)** |
| CASTER-pair | 0.856 (83) | 0.825 (80) | 0.794 (77) | 0.866 **(84)** | 0.052 (5) | 0.804 (78) |
| *Plants (410 genes, 311,148 sites) – gt het: 0.32, 0.20* | | | | | | |
| Reference | **0.969 (94)** | 0.928 (90) | 0.763 (74) | 0.784 (76) | 0.041 (4) | **0.804 (78)** |
| TREE-QMC | 0.948 (92) | 0.928 (90) | 0.742 (72) | 0.784 (76) | **0.000 (0)** | **0.804 (78)** |
| wTREE-QMC | 0.907 (88) | 0.928 (90) | 0.753 (73) | 0.784 (76) | **0.000 (0)** | **0.804 (78)** |
| ASTRAL-IV | 0.918 (89) | **0.938 (91)** | 0.753 (73) | 0.794 (77) | 0.031 (3) | **0.804 (78)** |
| wASTRAL | 0.938 (91) | 0.928 (90) | 0.763 (74) | 0.794 (77) | 0.010 (1) | **0.804 (78)** |
| CASTER-site | 0.835 (81) | 0.794 (77) | 0.835 (81) | 0.887 (86) | 0.062 (6) | 0.753 (73) |
| CASTER-pair | 0.876 (85) | 0.835 (81) | **0.845 (82)** | **0.897 (87)** | 0.010 (1) | **0.804 (78)** |
| *Frogs (95 genes, 88,302 sites) – gt het: 0.32, 0.18* | | | | | | |
| Reference | **0.948 (92)** | **0.825 (80)** | 0.701 (68) | 0.722 (70) | 0.052 (5) | **0.784 (76)** |
| TREE-QMC | 0.928 (90) | **0.825 (80)** | 0.722 (70) | 0.711 (69) | **0.000 (0)** | 0.773 (75) |
| wTREE-QMC | **0.948 (92)** | 0.814 (79) | **0.732 (71)** | 0.711 (69) | **0.000 (0)** | **0.784 (76)** |
| ASTRAL-IV | 0.918 (89) | **0.825 (80)** | 0.722 (70) | 0.722 (70) | 0.021 (2) | 0.773 (75) |
| wASTRAL | **0.948 (92)** | 0.804 (78) | 0.711 (69) | 0.701 (68) | 0.010 (1) | 0.773 (75) |
| CASTER-site | 0.856 (83) | 0.784 (76) | 0.691 (67) | **0.773 (75)** | 0.113 (11) | **0.784 (76)** |
| CASTER-pair | 0.804 (78) | 0.753 (73) | **0.732 (71)** | **0.773 (75)** | 0.216 (21) | 0.701 (68) |

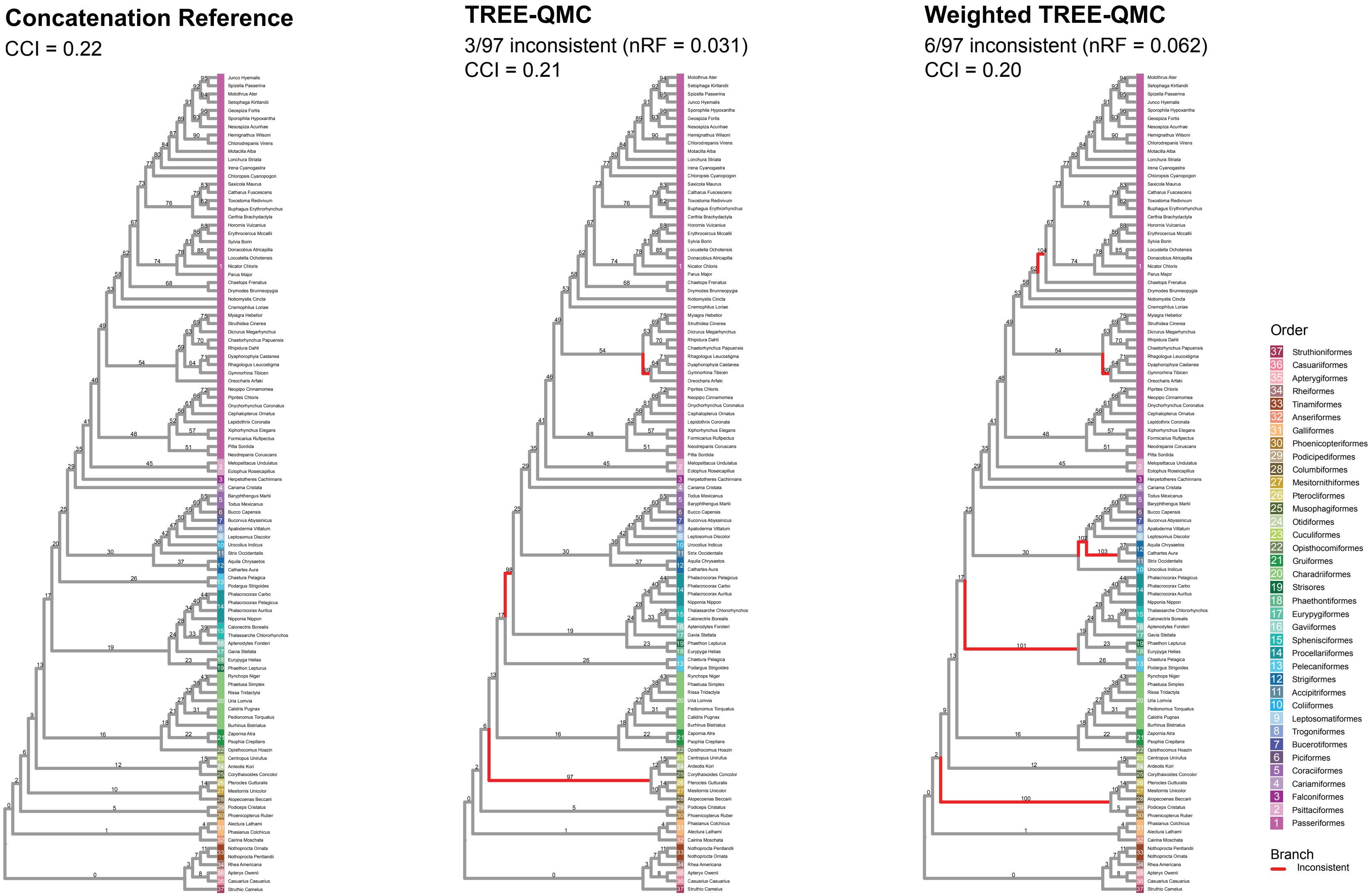

Figure S8: **Published concatenation reference tree as well as trees estimated with TREE-QMC, and weighted TREE-QMC on birds dataset.** Branches are labeled with identifiers. Branch support is given in Table S8.

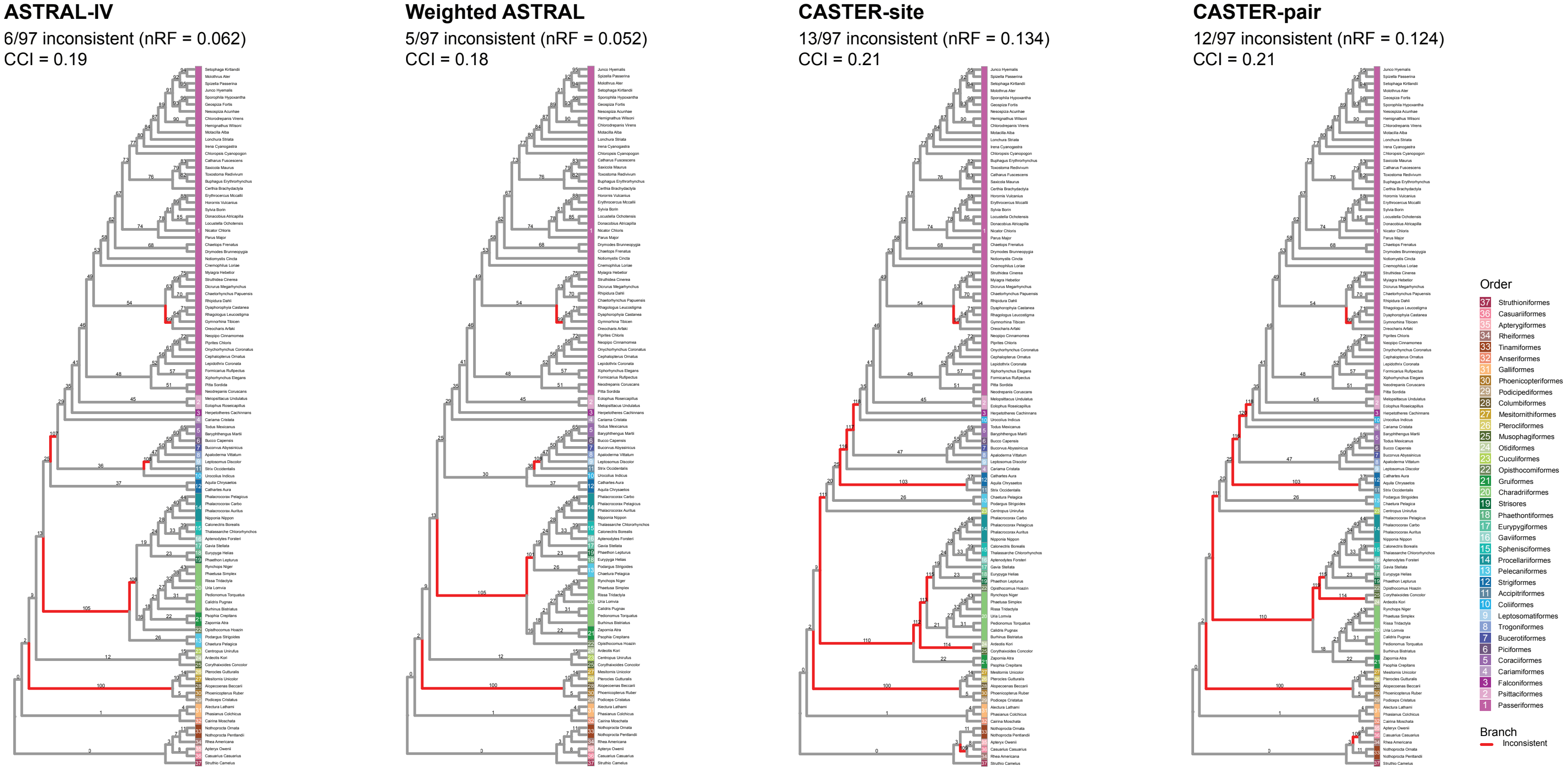

Figure S9: **Trees estimated with ASTRAL-IV, weighted ASTRAL-IV, CASTER-site, and CASTER-pair on birds dataset.** Branches are labeled with identifiers. Branch support is given in Table S8.

Table S8: **Birds branch support.** Branch support values across species tree estimation methods, excluding clades that appear in all 7 trees with unanimous support (PP $\geq 0.9$, CASTER-site $\geq 90$, CASTER-pair $\geq 90$). PP is the local posterior probability computed with with ASTRAL-III given binary gene trees (range: 0 to 1). $q1$ is the quartet support corresponding to the branch resolution in the species tree, and $q2$ and $q3$ are the alternative resolutions (range: 0 to 1).EN is the effective number of gene trees. CASTER-pair and CASTER-site are the branch support given by these respective methods (range: 0 to 100). aBayes support was computed with IQ-TREE-2 but failed.

| Clade | Method | PP | Quartets ($q_1/q_2/q_3$) | EN | CASTER-site | CASTER-pair |
|---|---|---|---|---|---|---|
| 6 | Reference | 0.00 | 0.33/0.35/0.32 | 61702 | 9 | 0 |
| | TREE-QMC | 1.00 | 0.35/0.34/0.31 | 61919 | 100 | 96 |
| 7 | Reference | 1.00 | 0.37/0.30/0.34 | 52789 | 0 | 0 |
| | TREE-QMC | 1.00 | 0.37/0.30/0.34 | 52789 | 0 | 0 |
| | wTREE-QMC | 1.00 | 0.37/0.30/0.34 | 52789 | 0 | 0 |
| | ASTRAL-IV | 1.00 | 0.37/0.30/0.34 | 52789 | 0 | 0 |
| | wASTRAL | 1.00 | 0.37/0.30/0.34 | 52789 | 0 | 0 |
| 9 | Reference | 0.00 | 0.34/0.31/0.35 | 62228 | 100 | 100 |
| | wTREE-QMC | 1.00 | 0.35/0.34/0.31 | 62442 | 100 | 100 |
| | ASTRAL-IV | 1.00 | 0.35/0.34/0.31 | 62442 | 100 | 100 |
| | wASTRAL | 1.00 | 0.35/0.31/0.34 | 62442 | 100 | 100 |
| | CASTER-site | 1.00 | 0.37/0.32/0.32 | 62619 | 100 | 100 |
| | CASTER-pair | 1.00 | 0.37/0.32/0.32 | 62619 | 100 | 100 |
| 12 | Reference | 1.00 | 0.39/0.31/0.30 | 60295 | 100 | 100 |
| | TREE-QMC | 1.00 | 0.38/0.31/0.32 | 60135 | 100 | 100 |
| | wTREE-QMC | 1.00 | 0.39/0.31/0.30 | 60295 | 100 | 100 |
| | ASTRAL-IV | 1.00 | 0.39/0.31/0.30 | 60295 | 100 | 100 |
| | wASTRAL | 1.00 | 0.39/0.31/0.30 | 60295 | 100 | 100 |
| 13 | Reference | 1.00 | 0.35/0.32/0.33 | 62483 | 99 | 100 |
| | TREE-QMC | 1.00 | 0.35/0.33/0.32 | 62632 | 100 | 100 |
| | wTREE-QMC | 1.00 | 0.35/0.33/0.32 | 62483 | 99 | 100 |
| | ASTRAL-IV | 1.00 | 0.34/0.32/0.34 | 62475 | 12 | 64 |
| | wASTRAL | 1.00 | 0.34/0.32/0.34 | 62475 | 12 | 64 |
| 15 | Reference | 1.00 | 0.35/0.33/0.33 | 53981 | 92 | 35 |
| | TREE-QMC | 1.00 | 0.35/0.33/0.33 | 53981 | 92 | 35 |
| | wTREE-QMC | 1.00 | 0.35/0.33/0.33 | 53981 | 92 | 35 |
| | ASTRAL-IV | 1.00 | 0.35/0.33/0.33 | 53981 | 92 | 35 |
| | wASTRAL | 1.00 | 0.35/0.33/0.33 | 53981 | 92 | 35 |
| 16 | Reference | 1.00 | 0.35/0.33/0.32 | 60462 | 100 | 100 |
| | TREE-QMC | 1.00 | 0.35/0.33/0.32 | 60462 | 100 | 100 |
| | wTREE-QMC | 1.00 | 0.35/0.33/0.32 | 60462 | 100 | 100 |
| | ASTRAL-IV | 0.93 | 0.34/0.33/0.33 | 60454 | 0 | 0 |
| | wASTRAL | 0.98 | 0.34/0.33/0.33 | 60458 | 54 | 5 |
| 17 | Reference | 0.00 | 0.33/0.33/0.34 | 62642 | 0 | 0 |
| | TREE-QMC | 0.34 | 0.33/0.33/0.34 | 61450 | 100 | 100 |
| | wTREE-QMC | 0.00 | 0.33/0.34/0.33 | 62640 | 0 | 0 |
| 18 | Reference | 1.00 | 0.34/0.33/0.32 | 59924 | 5 | 11 |
| | TREE-QMC | 1.00 | 0.34/0.33/0.32 | 59924 | 5 | 11 |
| | wTREE-QMC | 1.00 | 0.34/0.33/0.32 | 59924 | 5 | 11 |

Continued on next page

Table S8 – continued from previous page

| Clade | Method | PP | Quartets ($q_1/q_2/q_3$) | EN | CASTER-site | CASTER-pair |
|---|---|---|---|---|---|---|
| | ASTRAL-IV | 1.00 | 0.34/0.33/0.32 | 59924 | 5 | 11 |
| | wASTRAL | 1.00 | 0.34/0.33/0.32 | 59924 | 5 | 11 |
| | CASTER-pair | 1.00 | 0.35/0.33/0.32 | 61918 | 13 | 53 |
| 20 | Reference | 0.03 | 0.33/0.34/0.33 | 61422 | 100 | 100 |
| | CASTER-site | 0.01 | 0.34/0.32/0.34 | 56043 | 100 | 98 |
| | CASTER-pair | 0.01 | 0.34/0.34/0.32 | 56043 | 100 | 98 |
| 29 | Reference | 1.00 | 0.40/0.29/0.31 | 61210 | 100 | 100 |
| | TREE-QMC | 1.00 | 0.40/0.29/0.31 | 61210 | 100 | 100 |
| | wTREE-QMC | 1.00 | 0.40/0.29/0.31 | 61210 | 100 | 100 |
| | ASTRAL-IV | 1.00 | 0.40/0.32/0.28 | 61186 | 67 | 100 |
| | wASTRAL | 1.00 | 0.40/0.29/0.31 | 61210 | 100 | 100 |
| 30 | Reference | 0.00 | 0.35/0.30/0.35 | 62475 | 0 | 0 |
| | TREE-QMC | 0.00 | 0.35/0.30/0.35 | 62475 | 0 | 0 |
| | wTREE-QMC | 1.00 | 0.35/0.33/0.31 | 58322 | 0 | 0 |
| | wASTRAL | 0.00 | 0.35/0.30/0.35 | 62475 | 0 | 0 |
| 36 | Reference | 1.00 | 0.35/0.34/0.31 | 61753 | 0 | 0 |
| | TREE-QMC | 1.00 | 0.35/0.34/0.31 | 61753 | 0 | 0 |
| | ASTRAL-IV | 1.00 | 0.36/0.32/0.32 | 58308 | 0 | 0 |
| | wASTRAL | 1.00 | 0.35/0.31/0.34 | 58285 | 0 | 0 |
| 42 | Reference | 0.00 | 0.33/0.33/0.34 | 57816 | 0 | 0 |
| | TREE-QMC | 0.00 | 0.33/0.33/0.34 | 57816 | 0 | 0 |
| 59 | Reference | 0.00 | 0.33/0.35/0.32 | 58907 | 0 | 0 |
| 68 | Reference | 1.00 | 0.41/0.35/0.25 | 56380 | 100 | 100 |
| | TREE-QMC | 1.00 | 0.41/0.35/0.25 | 56380 | 100 | 100 |
| | ASTRAL-IV | 1.00 | 0.41/0.35/0.25 | 56380 | 100 | 100 |
| | wASTRAL | 1.00 | 0.41/0.25/0.35 | 56380 | 100 | 100 |
| | CASTER-site | 1.00 | 0.41/0.35/0.25 | 56380 | 100 | 100 |
| | CASTER-pair | 1.00 | 0.41/0.35/0.25 | 56380 | 100 | 100 |
| 97 | TREE-QMC | 1.00 | 0.35/0.34/0.31 | 62228 | 0 | 0 |
| 98 | TREE-QMC | 0.00 | 0.33/0.34/0.33 | 61422 | 0 | 0 |
| 99 | TREE-QMC | 1.00 | 0.35/0.32/0.33 | 58907 | 100 | 100 |
| | wTREE-QMC | 1.00 | 0.35/0.32/0.33 | 58907 | 100 | 100 |
| | ASTRAL-IV | 1.00 | 0.35/0.33/0.32 | 58907 | 100 | 100 |
| | wASTRAL | 1.00 | 0.35/0.32/0.33 | 58907 | 100 | 100 |
| | CASTER-site | 1.00 | 0.35/0.32/0.33 | 58907 | 100 | 100 |
| | CASTER-pair | 1.00 | 0.35/0.32/0.33 | 58907 | 100 | 100 |
| 100 | wTREE-QMC | 1.00 | 0.35/0.33/0.32 | 61702 | 91 | 100 |
| | ASTRAL-IV | 1.00 | 0.35/0.32/0.33 | 61702 | 91 | 100 |
| | wASTRAL | 1.00 | 0.35/0.33/0.32 | 61702 | 91 | 100 |
| | CASTER-site | 1.00 | 0.35/0.32/0.33 | 61702 | 91 | 100 |
| | CASTER-pair | 1.00 | 0.35/0.32/0.33 | 61702 | 91 | 100 |
| 101 | wTREE-QMC | 0.97 | 0.34/0.33/0.33 | 61422 | 0 | 0 |
| | wASTRAL | 0.01 | 0.34/0.32/0.34 | 61431 | 0 | 0 |
| 102 | wTREE-QMC | 0.00 | 0.34/0.32/0.35 | 58263 | 100 | 100 |

Continued on next page

Table S8 – continued from previous page

| Clade | Method | PP | Quartets ($q_1/q_2/q_3$) | EN | CASTER-site | CASTER-pair |
| --- | --- | --- | --- | --- | --- | --- |
| 103 | wTREE-QMC | 0.00 | 0.34/0.35/0.31 | 61700 | 100 | 100 |
| | CASTER-site | 1.00 | 0.36/0.30/0.34 | 61840 | 100 | 100 |
| | CASTER-pair | 1.00 | 0.36/0.34/0.30 | 61840 | 100 | 100 |
| 104 | wTREE-QMC | 0.00 | 0.35/0.41/0.25 | 56380 | 0 | 0 |
| 105 | ASTRAL-IV | 0.74 | 0.34/0.33/0.33 | 61441 | 0 | 0 |
| | wASTRAL | 0.99 | 0.34/0.33/0.33 | 62640 | 100 | 100 |
| 106 | ASTRAL-IV | 0.99 | 0.34/0.32/0.34 | 61431 | 100 | 100 |
| 107 | ASTRAL-IV | 1.00 | 0.35/0.30/0.35 | 62475 | 100 | 100 |
| 108 | ASTRAL-IV | 1.00 | 0.34/0.33/0.33 | 57816 | 100 | 100 |
| | wASTRAL | 1.00 | 0.34/0.33/0.33 | 57816 | 100 | 100 |
| 109 | CASTER-site | 0.00 | 0.30/0.37/0.34 | 52789 | 100 | 100 |
| | CASTER-pair | 0.00 | 0.30/0.37/0.34 | 52789 | 100 | 100 |
| 110 | CASTER-site | 1.00 | 0.35/0.32/0.33 | 62036 | 100 | 100 |
| | CASTER-pair | 1.00 | 0.34/0.33/0.33 | 62650 | 100 | 100 |
| 111 | CASTER-site | 0.00 | 0.32/0.34/0.33 | 56627 | 100 | 86 |
| | CASTER-pair | 0.00 | 0.32/0.34/0.33 | 56627 | 100 | 86 |
| 112 | CASTER-site | 0.00 | 0.32/0.34/0.34 | 61754 | 92 | 94 |
| 113 | CASTER-site | 0.60 | 0.34/0.33/0.33 | 62193 | 96 | 0 |
| 114 | CASTER-site | 1.00 | 0.39/0.31/0.30 | 58794 | 100 | 100 |
| | CASTER-pair | 1.00 | 0.39/0.31/0.30 | 58784 | 100 | 100 |
| 115 | CASTER-site | 0.34 | 0.33/0.34/0.33 | 60372 | 99 | 100 |
| | CASTER-pair | 0.95 | 0.34/0.33/0.33 | 60232 | 100 | 100 |
| 116 | CASTER-site | 1.00 | 0.40/0.30/0.30 | 61252 | 100 | 100 |
| | CASTER-pair | 0.00 | 0.34/0.36/0.30 | 62391 | 100 | 100 |
| 117 | CASTER-site | 0.00 | 0.32/0.40/0.28 | 61109 | 100 | 0 |
| 118 | CASTER-site | 0.00 | 0.32/0.32/0.36 | 58220 | 100 | 100 |
| | CASTER-pair | 0.00 | 0.32/0.29/0.40 | 57327 | 100 | 68 |
| 119 | CASTER-pair | 0.15 | 0.33/0.33/0.33 | 62296 | 43 | 100 |
| 120 | CASTER-pair | 1.00 | 0.40/0.28/0.32 | 61109 | 0 | 100 |

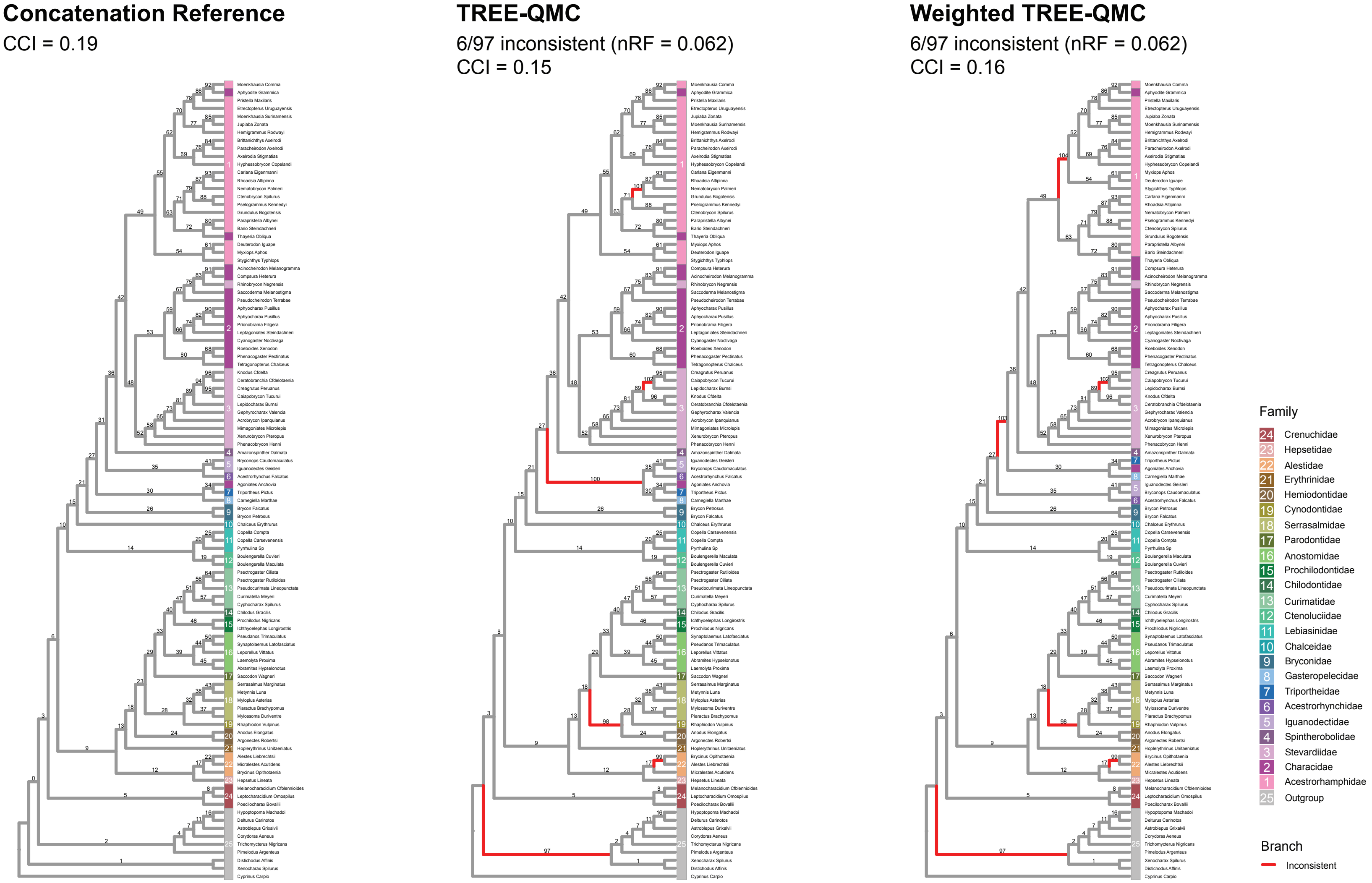

Figure S10: **Published concatenation reference tree as well as trees estimated with TREE-QMC, and weighted TREE-QMC on fish dataset.** Branches are labeled with identifiers. Branch support is given in Table S9.

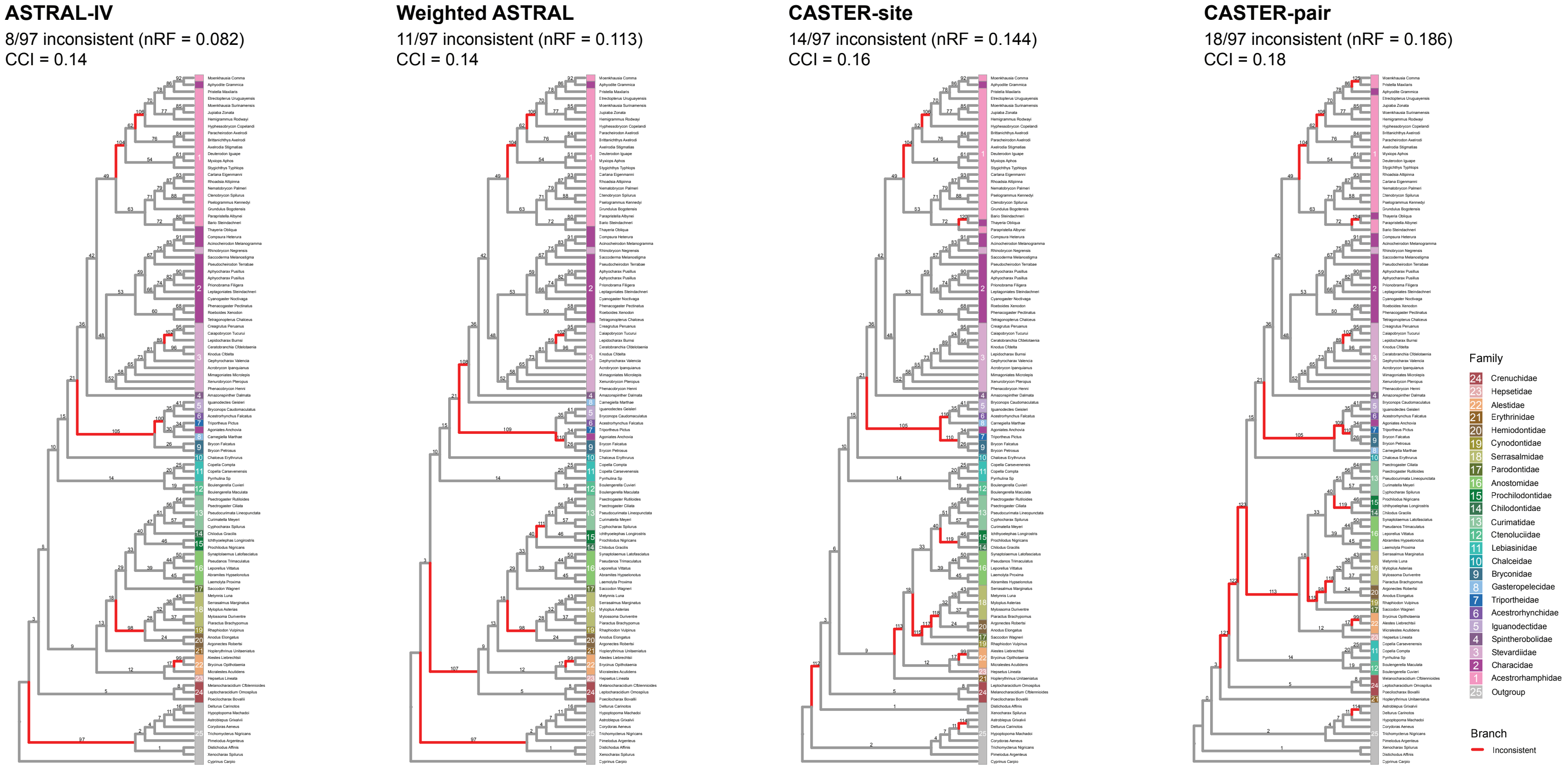

Figure S11: **Trees estimated with ASTRAL-IV, weighted ASTRAL-IV, CASTER-site, and CASTER-pair on fish dataset.** Branches are labeled with identifiers. Branch support is given in Table S9.

Table S9: **fish branch support.** Branch support values across species tree estimation methods, excluding clades that appear in all 7 trees with unanimous support (aBayes $\geq 0.9$, PP $\geq 0.9$, CASTER-site $\geq 90$, CASTER-pair $\geq 90$). aBayes support was computed with IQ-TREE-2 (range is 0.333 to 1 but can be 0 on fixed trees. PP is the local posterior probability computed with with ASTRAL-III given binary gene trees (range: 0 to 1). $q1$ is the quartet support corresponding to the branch resolution in the species tree, and $q2$ and $q3$ are the alternative resolutions (range: 0 to 1).EN is the effective number of gene trees. CASTER-pair and CASTER-site are the branch support given by these respective methods (range: 0 to 100).

| Clade | Method | aBayes | PP | Quartets ($q_1/q_2/q_3$) | EN | CASTER-site | CASTER-pair |
|---|---|---|---|---|---|---|---|
| 0 | Reference | 1.00 | 0.00 | 0.27/0.32/0.41 | 537 | 3 | 56 |
| | CASTER-pair | 1.00 | 0.00 | 0.27/0.41/0.32 | 537 | 3 | 56 |
| 6 | Reference | 1.00 | 0.28 | 0.34/0.31/0.35 | 1123 | 97 | 99 |
| | TREE-QMC | 1.00 | 0.28 | 0.34/0.35/0.31 | 1123 | 97 | 99 |
| | wTREE-QMC | 1.00 | 0.28 | 0.34/0.35/0.31 | 1123 | 97 | 99 |
| | ASTRAL-IV | 1.00 | 0.28 | 0.34/0.35/0.31 | 1123 | 97 | 99 |
| | CASTER-site | 1.00 | 0.28 | 0.34/0.35/0.31 | 1123 | 97 | 99 |
| 9 | Reference | 1.00 | 1.00 | 0.41/0.31/0.28 | 1141 | 97 | 100 |
| | TREE-QMC | 1.00 | 1.00 | 0.41/0.28/0.31 | 1141 | 97 | 100 |
| | wTREE-QMC | 1.00 | 1.00 | 0.41/0.28/0.31 | 1141 | 97 | 100 |
| | ASTRAL-IV | 1.00 | 1.00 | 0.41/0.28/0.31 | 1141 | 97 | 100 |
| | wASTRAL | 1.00 | 1.00 | 0.40/0.30/0.30 | 1124 | 99 | 100 |
| | CASTER-site | 1.00 | 1.00 | 0.42/0.30/0.28 | 1045 | 97 | 13 |
| 10 | Reference | 1.00 | 1.00 | 0.40/0.29/0.31 | 1134 | 98 | 49 |
| | TREE-QMC | 1.00 | 1.00 | 0.40/0.31/0.29 | 1134 | 98 | 49 |
| | wTREE-QMC | 1.00 | 1.00 | 0.40/0.31/0.29 | 1134 | 98 | 49 |
| | ASTRAL-IV | 1.00 | 1.00 | 0.40/0.31/0.29 | 1134 | 98 | 49 |
| | wASTRAL | 1.00 | 1.00 | 0.40/0.32/0.29 | 1133 | 95 | 26 |
| | CASTER-site | 1.00 | 1.00 | 0.40/0.31/0.29 | 1134 | 98 | 49 |
| 13 | Reference | 1.00 | 0.99 | 0.38/0.28/0.34 | 1045 | 38 | 0 |
| | TREE-QMC | 1.00 | 0.99 | 0.38/0.28/0.34 | 1045 | 38 | 0 |
| | wTREE-QMC | 1.00 | 0.99 | 0.38/0.28/0.34 | 1045 | 38 | 0 |
| | ASTRAL-IV | 1.00 | 0.99 | 0.38/0.28/0.34 | 1045 | 38 | 0 |
| | wASTRAL | 1.00 | 0.99 | 0.38/0.28/0.34 | 1045 | 38 | 0 |
| 16 | Reference | 1.00 | 0.91 | 0.38/0.27/0.35 | 468 | 42 | 9 |
| | TREE-QMC | 1.00 | 0.91 | 0.38/0.27/0.35 | 468 | 42 | 9 |
| | wTREE-QMC | 1.00 | 0.91 | 0.38/0.27/0.35 | 468 | 42 | 9 |
| | ASTRAL-IV | 1.00 | 0.91 | 0.38/0.35/0.27 | 468 | 42 | 9 |
| | wASTRAL | 1.00 | 0.91 | 0.38/0.35/0.27 | 468 | 42 | 9 |
| 22 | Reference | 0.43 | 0.00 | 0.30/0.53/0.17 | 466 | 0 | 0 |
| 23 | Reference | 0.01 | 0.06 | 0.32/0.32/0.36 | 1124 | 0 | 0 |
| 27 | Reference | 0.00 | 0.61 | 0.35/0.30/0.35 | 1113 | 1 | 0 |
| | TREE-QMC | 0.00 | 0.36 | 0.35/0.35/0.30 | 1128 | 0 | 0 |
| | wTREE-QMC | 0.00 | 0.22 | 0.34/0.35/0.30 | 1125 | 0 | 0 |
| 28 | Reference | 1.00 | 0.83 | 0.36/0.33/0.31 | 1056 | 61 | 100 |
| | TREE-QMC | 1.00 | 0.57 | 0.34/0.33/0.33 | 1040 | 3 | 4 |
| | wTREE-QMC | 1.00 | 0.57 | 0.34/0.33/0.33 | 1040 | 3 | 4 |
| | ASTRAL-IV | 1.00 | 0.57 | 0.34/0.33/0.33 | 1040 | 3 | 4 |
| | wASTRAL | 1.00 | 0.57 | 0.34/0.33/0.33 | 1040 | 3 | 4 |

Continued on next page

Table S9 – continued from previous page

| Clade | Method | aBayes | PP | Quartets ($q_1/q_2/q_3$) | EN | CASTER-site | CASTER-pair |
|---|---|---|---|---|---|---|---|
| 29 | Reference | 1.00 | 0.67 | 0.35/0.33/0.32 | 902 | 38 | 0 |
| | TREE-QMC | 1.00 | 0.59 | 0.35/0.34/0.32 | 902 | 17 | 0 |
| | wTREE-QMC | 1.00 | 0.59 | 0.35/0.34/0.32 | 902 | 17 | 0 |
| | ASTRAL-IV | 1.00 | 0.59 | 0.35/0.34/0.32 | 902 | 17 | 0 |
| | wASTRAL | 1.00 | 0.59 | 0.35/0.34/0.32 | 902 | 17 | 0 |
| 30 | Reference | 1.00 | 0.99 | 0.38/0.34/0.29 | 871 | 55 | 99 |
| | TREE-QMC | 1.00 | 0.75 | 0.35/0.32/0.32 | 870 | 2 | 81 |
| | wTREE-QMC | 1.00 | 0.99 | 0.38/0.34/0.29 | 871 | 49 | 99 |
| | ASTRAL-IV | 1.00 | 0.75 | 0.35/0.32/0.32 | 870 | 2 | 81 |
| 31 | Reference | 1.00 | 0.10 | 0.32/0.33/0.35 | 1122 | 0 | 0 |
| 44 | Reference | 1.00 | 0.98 | 0.37/0.31/0.32 | 803 | 97 | 78 |
| | TREE-QMC | 1.00 | 0.98 | 0.37/0.32/0.31 | 803 | 97 | 78 |
| | wTREE-QMC | 1.00 | 0.98 | 0.37/0.32/0.31 | 803 | 97 | 78 |
| | ASTRAL-IV | 1.00 | 0.98 | 0.37/0.32/0.31 | 803 | 97 | 78 |
| | wASTRAL | 1.00 | 0.98 | 0.37/0.32/0.31 | 803 | 97 | 78 |
| | CASTER-site | 1.00 | 0.98 | 0.37/0.32/0.31 | 803 | 97 | 78 |
| | CASTER-pair | 1.00 | 0.98 | 0.37/0.31/0.32 | 803 | 97 | 78 |
| 47 | Reference | 1.00 | 0.62 | 0.35/0.32/0.33 | 832 | 10 | 0 |
| | TREE-QMC | 1.00 | 0.62 | 0.35/0.32/0.33 | 832 | 10 | 0 |
| | wTREE-QMC | 1.00 | 0.62 | 0.35/0.32/0.33 | 832 | 10 | 0 |
| | ASTRAL-IV | 1.00 | 0.62 | 0.35/0.32/0.33 | 832 | 10 | 0 |
| 53 | Reference | 1.00 | 0.98 | 0.37/0.31/0.32 | 1137 | 72 | 99 |
| | TREE-QMC | 1.00 | 0.98 | 0.37/0.31/0.32 | 1137 | 72 | 99 |
| | wTREE-QMC | 1.00 | 0.98 | 0.37/0.31/0.32 | 1137 | 72 | 99 |
| | ASTRAL-IV | 1.00 | 0.98 | 0.37/0.31/0.32 | 1137 | 72 | 99 |
| | wASTRAL | 1.00 | 0.98 | 0.37/0.31/0.32 | 1137 | 72 | 99 |
| | CASTER-site | 1.00 | 0.98 | 0.37/0.31/0.32 | 1137 | 72 | 99 |
| | CASTER-pair | 1.00 | 0.98 | 0.37/0.31/0.32 | 1137 | 72 | 99 |
| 55 | Reference | 0.03 | 0.26 | 0.33/0.32/0.35 | 1133 | 41 | 1 |
| | TREE-QMC | 0.05 | 0.26 | 0.33/0.32/0.35 | 1133 | 41 | 1 |
| 63 | Reference | 1.00 | 0.77 | 0.35/0.33/0.32 | 1135 | 61 | 64 |
| | TREE-QMC | 1.00 | 0.77 | 0.35/0.33/0.32 | 1135 | 61 | 64 |
| | wTREE-QMC | 1.00 | 0.81 | 0.35/0.32/0.32 | 1135 | 75 | 65 |
| | ASTRAL-IV | 1.00 | 0.81 | 0.35/0.32/0.32 | 1135 | 75 | 65 |
| | wASTRAL | 1.00 | 0.81 | 0.35/0.32/0.32 | 1135 | 75 | 65 |
| | CASTER-site | 1.00 | 0.81 | 0.35/0.32/0.32 | 1135 | 75 | 65 |
| | CASTER-pair | 1.00 | 0.81 | 0.35/0.32/0.32 | 1135 | 75 | 65 |
| 69 | Reference | 1.00 | 0.20 | 0.34/0.31/0.35 | 943 | 33 | 13 |
| | TREE-QMC | 1.00 | 0.20 | 0.34/0.35/0.31 | 943 | 33 | 13 |
| | wTREE-QMC | 1.00 | 0.20 | 0.34/0.35/0.31 | 943 | 33 | 13 |
| 71 | Reference | 1.00 | 1.00 | 0.40/0.28/0.32 | 981 | 98 | 100 |
| | TREE-QMC | 1.00 | 1.00 | 0.40/0.29/0.30 | 1116 | 76 | 99 |
| | wTREE-QMC | 1.00 | 1.00 | 0.40/0.28/0.32 | 981 | 98 | 100 |
| | ASTRAL-IV | 1.00 | 1.00 | 0.40/0.28/0.32 | 981 | 98 | 100 |
| | wASTRAL | 1.00 | 1.00 | 0.40/0.28/0.32 | 981 | 98 | 100 |

Continued on next page

Table S9 – continued from previous page

| Clade | Method | aBayes | PP | Quartets ($q_1/q_2/q_3$) | EN | CASTER-site | CASTER-pair |
|---|---|---|---|---|---|---|---|
| | CASTER-site | 1.00 | 1.00 | 0.40/0.28/0.32 | 981 | 98 | 100 |
| | CASTER-pair | 1.00 | 1.00 | 0.40/0.32/0.28 | 981 | 98 | 100 |
| 79 | Reference | 1.00 | 0.49 | 0.34/0.31/0.34 | 971 | 48 | 46 |
| | wTREE-QMC | 1.00 | 0.49 | 0.34/0.31/0.34 | 971 | 48 | 46 |
| | ASTRAL-IV | 1.00 | 0.49 | 0.34/0.34/0.31 | 971 | 48 | 46 |
| | wASTRAL | 1.00 | 0.49 | 0.34/0.34/0.31 | 971 | 48 | 46 |
| | CASTER-site | 1.00 | 0.49 | 0.34/0.31/0.34 | 971 | 48 | 46 |
| | CASTER-pair | 1.00 | 0.49 | 0.34/0.31/0.34 | 971 | 48 | 46 |
| 80 | Reference | 1.00 | 0.91 | 0.37/0.30/0.33 | 664 | 3 | 35 |
| | TREE-QMC | 1.00 | 0.91 | 0.37/0.30/0.33 | 664 | 3 | 35 |
| | wTREE-QMC | 1.00 | 0.91 | 0.37/0.30/0.33 | 664 | 3 | 35 |
| | ASTRAL-IV | 1.00 | 0.91 | 0.37/0.30/0.33 | 664 | 3 | 35 |
| | wASTRAL | 1.00 | 0.91 | 0.37/0.30/0.33 | 664 | 3 | 35 |
| 81 | Reference | 1.00 | 0.95 | 0.37/0.32/0.31 | 914 | 100 | 86 |
| | TREE-QMC | 1.00 | 0.95 | 0.37/0.32/0.31 | 914 | 100 | 86 |
| | wTREE-QMC | 1.00 | 0.95 | 0.37/0.32/0.31 | 914 | 100 | 86 |
| | ASTRAL-IV | 1.00 | 0.95 | 0.37/0.32/0.31 | 914 | 100 | 86 |
| | wASTRAL | 1.00 | 0.95 | 0.37/0.32/0.31 | 914 | 100 | 86 |
| | CASTER-site | 1.00 | 0.95 | 0.37/0.32/0.31 | 914 | 100 | 86 |
| | CASTER-pair | 1.00 | 0.95 | 0.37/0.32/0.31 | 914 | 100 | 86 |
| 91 | Reference | 1.00 | 0.99 | 0.38/0.31/0.31 | 807 | 83 | 93 |
| | TREE-QMC | 1.00 | 0.99 | 0.38/0.31/0.31 | 807 | 83 | 93 |
| | wTREE-QMC | 1.00 | 0.99 | 0.38/0.31/0.31 | 807 | 83 | 93 |
| | ASTRAL-IV | 1.00 | 0.99 | 0.38/0.31/0.31 | 807 | 83 | 93 |
| | wASTRAL | 1.00 | 0.99 | 0.38/0.31/0.31 | 807 | 83 | 93 |
| | CASTER-site | 1.00 | 0.99 | 0.38/0.31/0.31 | 807 | 83 | 93 |
| | CASTER-pair | 1.00 | 0.99 | 0.38/0.31/0.31 | 807 | 83 | 93 |
| 92 | Reference | 1.00 | 1.00 | 0.38/0.33/0.28 | 817 | 85 | 29 |
| | TREE-QMC | 1.00 | 1.00 | 0.38/0.28/0.33 | 817 | 85 | 29 |
| | wTREE-QMC | 1.00 | 1.00 | 0.38/0.28/0.33 | 817 | 85 | 29 |
| | ASTRAL-IV | 1.00 | 1.00 | 0.38/0.28/0.33 | 817 | 85 | 29 |
| | wASTRAL | 1.00 | 1.00 | 0.38/0.28/0.33 | 817 | 85 | 29 |
| | CASTER-site | 1.00 | 1.00 | 0.38/0.28/0.33 | 817 | 85 | 29 |
| 94 | Reference | 1.00 | 0.04 | 0.34/0.29/0.37 | 1024 | 62 | 3 |
| | CASTER-site | 1.00 | 0.04 | 0.34/0.37/0.29 | 1024 | 62 | 3 |
| 96 | Reference | 1.00 | 0.74 | 0.38/0.25/0.37 | 626 | 100 | 100 |
| | TREE-QMC | 1.00 | 0.96 | 0.39/0.24/0.37 | 628 | 100 | 100 |
| | wTREE-QMC | 1.00 | 0.96 | 0.39/0.24/0.37 | 628 | 100 | 100 |
| | ASTRAL-IV | 1.00 | 0.96 | 0.39/0.37/0.24 | 628 | 100 | 100 |
| | wASTRAL | 1.00 | 0.96 | 0.39/0.37/0.24 | 628 | 100 | 100 |
| | CASTER-site | 1.00 | 0.74 | 0.38/0.37/0.25 | 626 | 100 | 100 |
| | CASTER-pair | 1.00 | 0.96 | 0.39/0.24/0.37 | 628 | 100 | 100 |
| 97 | TREE-QMC | 0.00 | 1.00 | 0.41/0.32/0.27 | 537 | 32 | 25 |
| | wTREE-QMC | 0.00 | 1.00 | 0.41/0.32/0.27 | 537 | 32 | 25 |
| | ASTRAL-IV | 0.00 | 1.00 | 0.41/0.27/0.32 | 537 | 32 | 25 |
| | wASTRAL | 0.01 | 1.00 | 0.41/0.27/0.32 | 537 | 32 | 25 |

Continued on next page

Table S9 – continued from previous page

| Clade | Method | aBayes | PP | Quartets ($q_1/q_2/q_3$) | EN | CASTER-site | CASTER-pair |
|---|---|---|---|---|---|---|---|
| 98 | TREE-QMC | 1.00 | 0.89 | 0.36/0.32/0.32 | 1124 | 100 | 100 |
| | wTREE-QMC | 1.00 | 0.89 | 0.36/0.32/0.32 | 1124 | 100 | 100 |
| | ASTRAL-IV | 1.00 | 0.89 | 0.36/0.32/0.32 | 1124 | 100 | 100 |
| | wASTRAL | 1.00 | 0.89 | 0.36/0.32/0.32 | 1124 | 100 | 100 |
| | CASTER-pair | 0.00 | 0.97 | 0.37/0.32/0.31 | 840 | 33 | 81 |
| 99 | TREE-QMC | 1.00 | 1.00 | 0.53/0.17/0.30 | 466 | 100 | 100 |
| | wTREE-QMC | 1.00 | 1.00 | 0.53/0.17/0.30 | 466 | 100 | 100 |
| | ASTRAL-IV | 1.00 | 1.00 | 0.53/0.30/0.17 | 466 | 100 | 100 |
| | wASTRAL | 1.00 | 1.00 | 0.53/0.30/0.17 | 466 | 100 | 100 |
| | CASTER-site | 1.00 | 1.00 | 0.53/0.30/0.17 | 466 | 100 | 100 |
| | CASTER-pair | 1.00 | 1.00 | 0.53/0.17/0.30 | 466 | 100 | 100 |
| 100 | TREE-QMC | 0.00 | 0.75 | 0.35/0.33/0.32 | 1122 | 89 | 99 |
| | ASTRAL-IV | 0.81 | 0.45 | 0.34/0.33/0.33 | 1110 | 1 | 0 |
| 101 | TREE-QMC | 0.00 | 0.40 | 0.34/0.31/0.34 | 971 | 36 | 22 |
| 102 | TREE-QMC | 0.00 | 0.96 | 0.37/0.29/0.34 | 1024 | 35 | 91 |
| | wTREE-QMC | 0.00 | 0.96 | 0.37/0.29/0.34 | 1024 | 35 | 91 |
| | ASTRAL-IV | 0.00 | 0.96 | 0.37/0.29/0.34 | 1024 | 35 | 91 |
| | wASTRAL | 0.00 | 0.96 | 0.37/0.29/0.34 | 1024 | 35 | 91 |
| | CASTER-pair | 0.00 | 0.96 | 0.37/0.34/0.29 | 1024 | 35 | 91 |
| 103 | wTREE-QMC | 0.00 | 0.15 | 0.33/0.35/0.32 | 1122 | 11 | 1 |
| 104 | wTREE-QMC | 1.00 | 0.59 | 0.35/0.32/0.33 | 1133 | 56 | 99 |
| | ASTRAL-IV | 0.95 | 0.59 | 0.35/0.32/0.33 | 1133 | 56 | 99 |
| | wASTRAL | 0.85 | 0.59 | 0.35/0.32/0.33 | 1133 | 56 | 99 |
| | CASTER-site | 0.97 | 0.59 | 0.35/0.32/0.33 | 1133 | 56 | 99 |
| | CASTER-pair | 0.95 | 0.59 | 0.35/0.33/0.32 | 1133 | 56 | 99 |
| 105 | ASTRAL-IV | 1.00 | 0.59 | 0.35/0.30/0.35 | 1128 | 100 | 100 |
| | CASTER-site | 1.00 | 0.76 | 0.35/0.34/0.31 | 1138 | 96 | 100 |
| | CASTER-pair | 0.00 | 0.36 | 0.35/0.36/0.30 | 894 | 92 | 97 |
| 106 | ASTRAL-IV | 0.00 | 0.74 | 0.35/0.34/0.31 | 943 | 54 | 87 |
| | wASTRAL | 0.00 | 0.74 | 0.35/0.31/0.34 | 943 | 54 | 87 |
| | CASTER-site | 0.00 | 0.74 | 0.35/0.34/0.31 | 943 | 54 | 87 |
| | CASTER-pair | 0.00 | 0.74 | 0.35/0.34/0.31 | 943 | 54 | 87 |
| 107 | wASTRAL | 0.00 | 0.65 | 0.35/0.31/0.34 | 1123 | 3 | 1 |
| 108 | wASTRAL | 1.00 | 0.60 | 0.36/0.35/0.30 | 894 | 6 | 0 |
| 109 | wASTRAL | 0.00 | 0.82 | 0.36/0.33/0.31 | 1137 | 96 | 100 |
| | CASTER-pair | 0.00 | 0.26 | 0.33/0.34/0.32 | 893 | 13 | 75 |
| 110 | wASTRAL | 1.00 | 0.57 | 0.34/0.33/0.33 | 1087 | 62 | 94 |
| | CASTER-site | 0.91 | 0.47 | 0.34/0.31/0.34 | 1088 | 67 | 99 |
| | CASTER-pair | 1.00 | 0.57 | 0.34/0.33/0.33 | 1087 | 62 | 94 |
| 111 | wASTRAL | 0.00 | 0.24 | 0.33/0.32/0.35 | 832 | 17 | 13 |
| 112 | CASTER-site | 0.00 | 0.00 | 0.32/0.41/0.27 | 537 | 64 | 18 |
| 113 | CASTER-site | 0.00 | 0.01 | 0.34/0.28/0.38 | 1045 | 61 | 99 |

Continued on next page

Table S9 – continued from previous page

| Clade | Method | aBayes | PP | Quartets ($q_1/q_2/q_3$) | EN | CASTER-site | CASTER-pair |
|---:|:---|:---:|:---:|:---:|:---:|:---:|:---:|
| | CASTER-pair | 1.00 | 1.00 | 0.43/0.28/0.29 | 1141 | 100 | 100 |
| 114 | CASTER-site | 0.00 | 0.08 | 0.35/0.27/0.38 | 468 | 51 | 91 |
| | CASTER-pair | 0.00 | 0.08 | 0.35/0.27/0.38 | 468 | 51 | 91 |
| 115 | CASTER-site | 0.00 | 0.78 | 0.35/0.33/0.31 | 1057 | 78 | 100 |
| | CASTER-pair | 0.00 | 0.28 | 0.34/0.35/0.32 | 902 | 83 | 100 |
| 116 | CASTER-site | 1.00 | 0.56 | 0.34/0.32/0.33 | 893 | 86 | 2 |
| 117 | CASTER-site | 0.00 | 0.01 | 0.31/0.37/0.32 | 840 | 62 | 19 |
| 118 | CASTER-site | 0.98 | 0.82 | 0.36/0.30/0.34 | 892 | 51 | 99 |
| | CASTER-pair | 0.89 | 0.19 | 0.33/0.33/0.34 | 1040 | 78 | 92 |
| 119 | CASTER-site | 0.00 | 0.13 | 0.32/0.33/0.35 | 832 | 73 | 87 |
| | CASTER-pair | 0.00 | 0.13 | 0.32/0.35/0.33 | 832 | 73 | 87 |
| 120 | CASTER-site | 0.00 | 0.07 | 0.33/0.37/0.30 | 664 | 96 | 25 |
| 121 | CASTER-pair | 0.00 | 0.01 | 0.31/0.33/0.37 | 1032 | 3 | 73 |
| 122 | CASTER-pair | 0.29 | 1.00 | 0.39/0.31/0.30 | 1118 | 100 | 100 |
| 123 | CASTER-pair | 0.00 | 0.00 | 0.29/0.31/0.41 | 1134 | 0 | 50 |
| 124 | CASTER-pair | 0.00 | 0.02 | 0.30/0.33/0.37 | 664 | 0 | 41 |
| 125 | CASTER-pair | 0.00 | 0.00 | 0.33/0.38/0.28 | 817 | 15 | 70 |

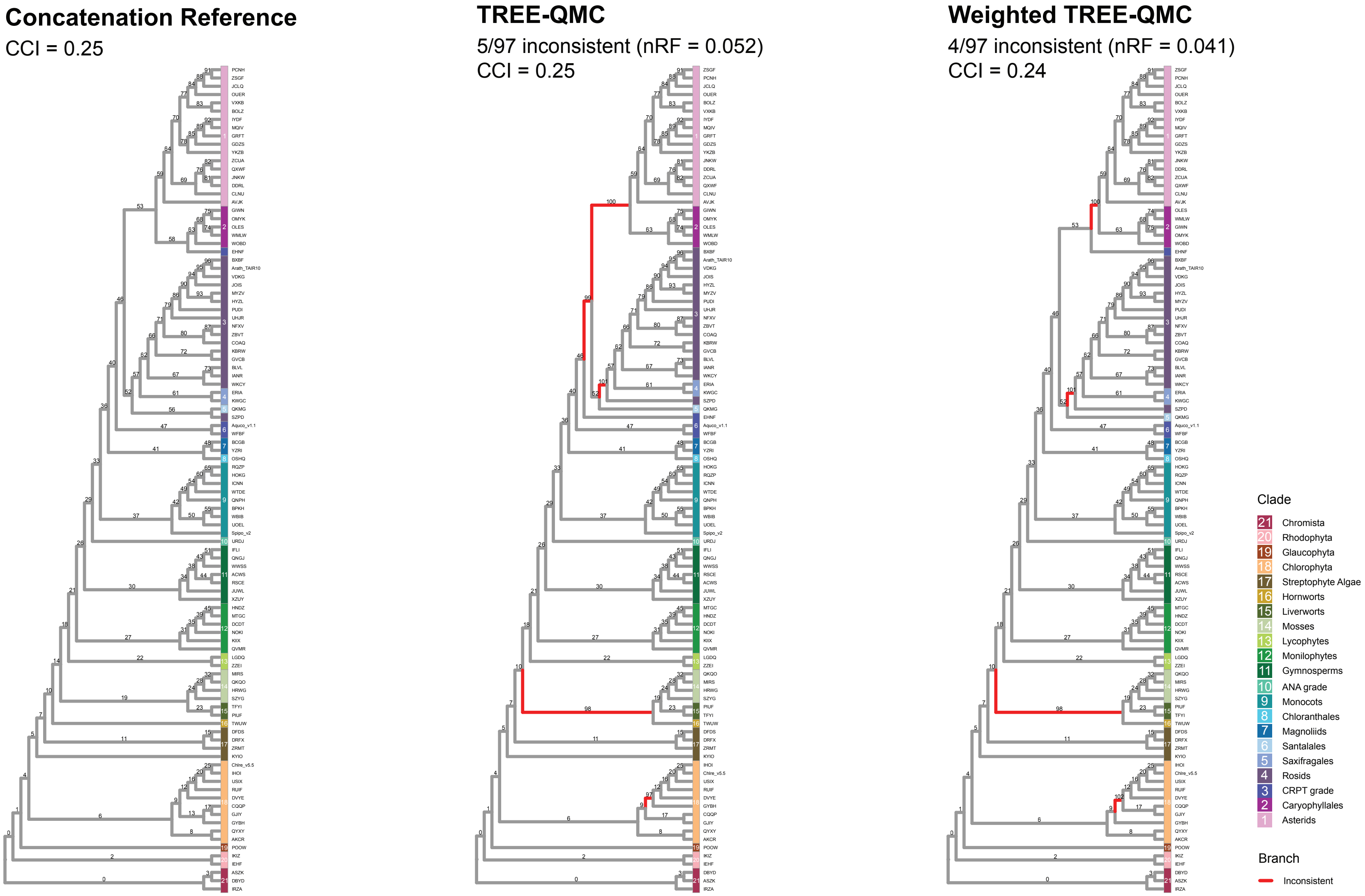

Figure S12: **Published concatenation reference tree as well as trees estimated with TREE-QMC, and weighted TREE-QMC on plants dataset.** Branches are labeled with identifiers. Branch support is given in Table S10.

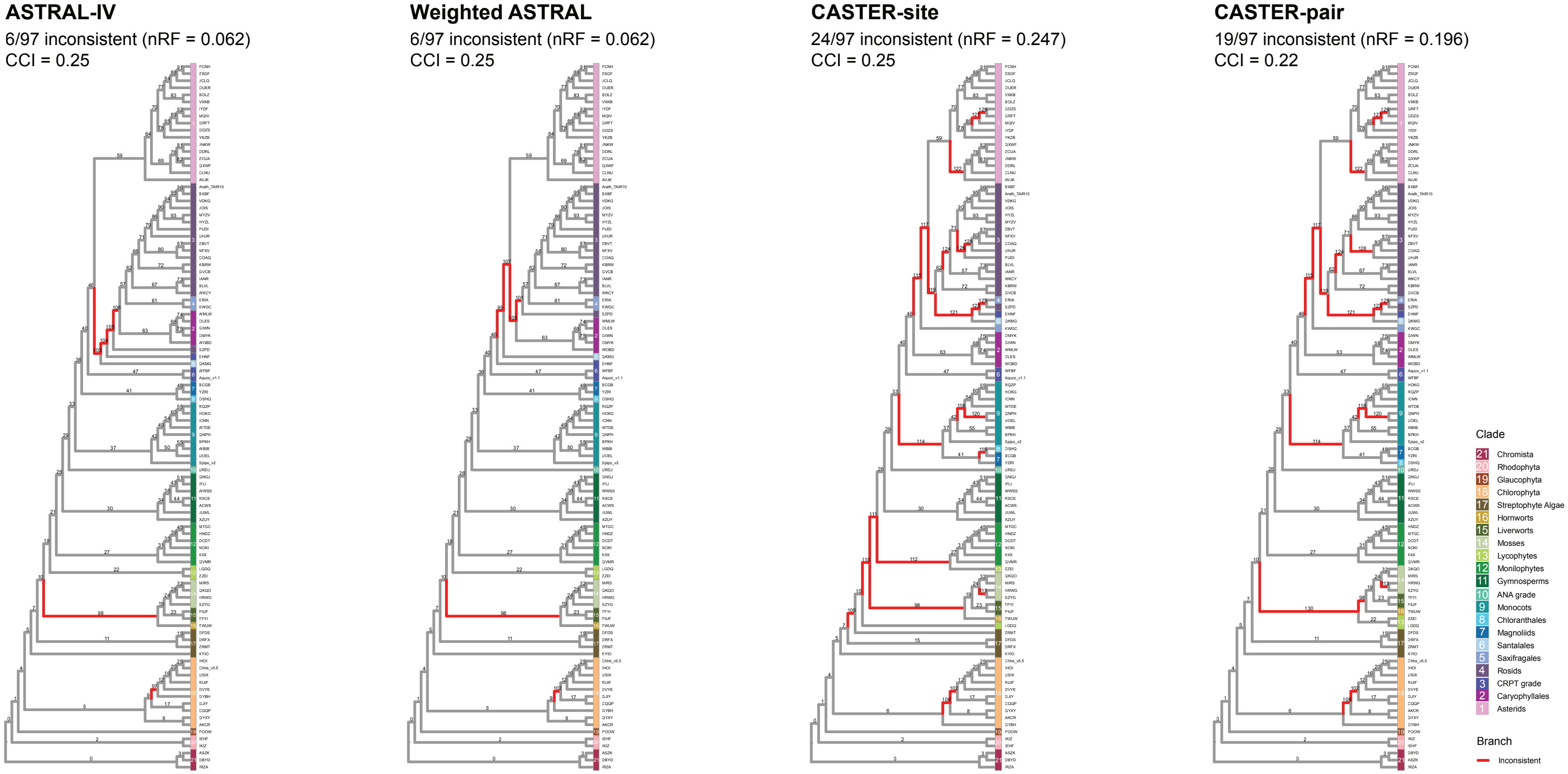

Figure S13: **Trees estimated with ASTRAL-IV, weighted ASTRAL-IV, CASTER-site, and CASTER-pair on plants dataset.** Branches are labeled with identifiers. Branch support is given in Table S10.

Table S10: **Plants branch support.** Branch support values across species tree estimation methods, excluding clades that appear in all 7 trees with unanimous support (aBayes $\geq 0.9$, PP $\geq 0.9$, CASTER-site $\geq 90$, CASTER-pair $\geq 90$). aBayes support was computed with IQ-TREE-2 (range is 0.333 to 1 but can be 0 on fixed trees. PP is the local posterior probability computed with with ASTRAL-III given binary gene trees (range: 0 to 1). $q1$ is the quartet support corresponding to the branch resolution in the species tree, and $q2$ and $q3$ are the alternative resolutions (range: 0 to 1).EN is the effective number of gene trees. CASTER-pair and CASTER-site are the branch support given by these respective methods (range: 0 to 100).

| Clade | Method | aBayes | PP | Quartets ($q_1/q_2/q_3$) | EN | CASTER-site | CASTER-pair |
|---|---|---|---|---|---|---|---|
| 0 | Reference | 1.00 | 0.52 | 0.37/0.35/0.28 | 75 | 67 | 84 |
| | TREE-QMC | 1.00 | 0.52 | 0.37/0.35/0.28 | 75 | 67 | 84 |
| | wTREE-QMC | 1.00 | 0.52 | 0.37/0.35/0.28 | 75 | 67 | 84 |
| | ASTRAL-IV | 1.00 | 0.52 | 0.37/0.35/0.28 | 75 | 67 | 84 |
| | wASTRAL | 1.00 | 0.52 | 0.37/0.35/0.28 | 75 | 67 | 84 |
| | CASTER-site | 1.00 | 0.52 | 0.37/0.35/0.28 | 75 | 67 | 84 |
| | CASTER-pair | 1.00 | 0.52 | 0.37/0.35/0.28 | 75 | 67 | 84 |
| 9 | Reference | 1.00 | 1.00 | 0.44/0.22/0.34 | 316 | 0 | 20 |
| | TREE-QMC | 1.00 | 0.99 | 0.43/0.22/0.35 | 274 | 74 | 99 |
| | wTREE-QMC | 0.00 | 1.00 | 0.43/0.27/0.30 | 261 | 0 | 0 |
| | ASTRAL-IV | 1.00 | 0.99 | 0.43/0.35/0.22 | 274 | 74 | 99 |
| | wASTRAL | 0.00 | 1.00 | 0.43/0.30/0.27 | 261 | 0 | 0 |
| 11 | Reference | 1.00 | 1.00 | 0.56/0.34/0.10 | 234 | 22 | 51 |
| | TREE-QMC | 1.00 | 1.00 | 0.56/0.34/0.10 | 234 | 22 | 51 |
| | wTREE-QMC | 1.00 | 1.00 | 0.56/0.34/0.10 | 234 | 22 | 51 |
| | ASTRAL-IV | 1.00 | 1.00 | 0.56/0.34/0.10 | 234 | 22 | 51 |
| | wASTRAL | 1.00 | 1.00 | 0.56/0.34/0.10 | 234 | 22 | 51 |
| | CASTER-pair | 1.00 | 1.00 | 0.56/0.10/0.34 | 234 | 22 | 51 |
| 13 | Reference | 1.00 | 0.04 | 0.27/0.35/0.38 | 221 | 0 | 0 |
| 14 | Reference | 1.00 | 0.28 | 0.36/0.38/0.26 | 274 | 0 | 0 |
| 18 | Reference | 1.00 | 1.00 | 0.63/0.18/0.19 | 371 | 78 | 41 |
| | TREE-QMC | 1.00 | 1.00 | 0.62/0.18/0.19 | 371 | 57 | 14 |
| | wTREE-QMC | 1.00 | 1.00 | 0.62/0.18/0.19 | 371 | 57 | 14 |
| | ASTRAL-IV | 1.00 | 1.00 | 0.62/0.18/0.19 | 371 | 57 | 14 |
| | wASTRAL | 1.00 | 1.00 | 0.62/0.18/0.19 | 371 | 57 | 14 |
| 19 | Reference | 1.00 | 1.00 | 0.53/0.24/0.23 | 367 | 100 | 100 |
| | TREE-QMC | 1.00 | 1.00 | 0.56/0.22/0.22 | 259 | 48 | 98 |
| | wTREE-QMC | 1.00 | 1.00 | 0.56/0.22/0.22 | 259 | 48 | 98 |
| | ASTRAL-IV | 1.00 | 1.00 | 0.56/0.22/0.22 | 259 | 48 | 98 |
| | wASTRAL | 1.00 | 1.00 | 0.56/0.22/0.22 | 259 | 48 | 98 |
| | CASTER-site | 1.00 | 1.00 | 0.56/0.22/0.22 | 259 | 48 | 98 |
| | CASTER-pair | 1.00 | 1.00 | 0.56/0.22/0.22 | 259 | 48 | 98 |
| 21 | Reference | 1.00 | 1.00 | 0.80/0.08/0.12 | 374 | 100 | 100 |
| | TREE-QMC | 1.00 | 1.00 | 0.80/0.08/0.12 | 374 | 100 | 100 |
| | wTREE-QMC | 1.00 | 1.00 | 0.80/0.08/0.12 | 374 | 100 | 100 |
| | ASTRAL-IV | 1.00 | 1.00 | 0.80/0.08/0.12 | 374 | 100 | 100 |
| | wASTRAL | 1.00 | 1.00 | 0.80/0.08/0.12 | 374 | 100 | 100 |
| | CASTER-pair | 1.00 | 1.00 | 0.85/0.09/0.06 | 397 | 100 | 97 |
| 22 | Reference | 1.00 | 1.00 | 0.63/0.10/0.27 | 239 | 78 | 99 |

Continued on next page

Table S10 – continued from previous page

| Clade | Method | aBayes | PP | Quartets ($q_1/q_2/q_3$) | EN | CASTER-site | CASTER-pair |
|---|---|---|---|---|---|---|---|
| | TREE-QMC | 1.00 | 1.00 | 0.63/0.10/0.27 | 239 | 78 | 99 |
| | wTREE-QMC | 1.00 | 1.00 | 0.63/0.10/0.27 | 239 | 78 | 99 |
| | ASTRAL-IV | 1.00 | 1.00 | 0.63/0.10/0.27 | 239 | 78 | 99 |
| | wASTRAL | 1.00 | 1.00 | 0.63/0.10/0.27 | 239 | 78 | 99 |
| | CASTER-pair | 1.00 | 1.00 | 0.68/0.13/0.19 | 237 | 99 | 100 |
| 28 | Reference | 1.00 | 1.00 | 0.74/0.13/0.13 | 268 | 12 | 15 |
| | TREE-QMC | 1.00 | 1.00 | 0.74/0.13/0.13 | 268 | 12 | 15 |
| | wTREE-QMC | 1.00 | 1.00 | 0.74/0.13/0.13 | 268 | 12 | 15 |
| | ASTRAL-IV | 1.00 | 1.00 | 0.74/0.13/0.13 | 268 | 12 | 15 |
| | wASTRAL | 1.00 | 1.00 | 0.74/0.13/0.13 | 268 | 12 | 15 |
| 36 | Reference | 1.00 | 1.00 | 0.43/0.31/0.26 | 400 | 0 | 0 |
| | TREE-QMC | 1.00 | 1.00 | 0.43/0.31/0.26 | 400 | 0 | 0 |
| | wTREE-QMC | 1.00 | 1.00 | 0.43/0.31/0.26 | 400 | 0 | 0 |
| | ASTRAL-IV | 1.00 | 1.00 | 0.43/0.31/0.26 | 400 | 0 | 0 |
| | wASTRAL | 1.00 | 1.00 | 0.43/0.31/0.26 | 400 | 0 | 0 |
| 40 | Reference | 1.00 | 1.00 | 0.91/0.07/0.02 | 399 | 99 | 80 |
| | TREE-QMC | 1.00 | 1.00 | 0.91/0.07/0.02 | 399 | 99 | 80 |
| | wTREE-QMC | 1.00 | 1.00 | 0.91/0.07/0.02 | 399 | 99 | 80 |
| | ASTRAL-IV | 1.00 | 1.00 | 0.91/0.07/0.02 | 399 | 99 | 80 |
| | wASTRAL | 1.00 | 1.00 | 0.91/0.07/0.02 | 399 | 99 | 80 |
| | CASTER-site | 1.00 | 1.00 | 0.90/0.07/0.03 | 404 | 100 | 100 |
| | CASTER-pair | 1.00 | 1.00 | 0.90/0.07/0.03 | 404 | 100 | 100 |
| 48 | Reference | 1.00 | 1.00 | 0.79/0.12/0.09 | 265 | 20 | 88 |
| | TREE-QMC | 1.00 | 1.00 | 0.79/0.12/0.09 | 265 | 20 | 88 |
| | wTREE-QMC | 1.00 | 1.00 | 0.79/0.12/0.09 | 265 | 20 | 88 |
| | ASTRAL-IV | 1.00 | 1.00 | 0.79/0.12/0.09 | 265 | 20 | 88 |
| | wASTRAL | 1.00 | 1.00 | 0.79/0.12/0.09 | 265 | 20 | 88 |
| | CASTER-pair | 1.00 | 1.00 | 0.79/0.12/0.09 | 265 | 20 | 88 |
| 49 | Reference | 1.00 | 1.00 | 0.42/0.26/0.32 | 328 | 100 | 100 |
| | TREE-QMC | 1.00 | 1.00 | 0.42/0.32/0.26 | 328 | 100 | 100 |
| | wTREE-QMC | 1.00 | 1.00 | 0.42/0.32/0.26 | 328 | 100 | 100 |
| | ASTRAL-IV | 1.00 | 1.00 | 0.42/0.32/0.26 | 328 | 100 | 100 |
| | wASTRAL | 1.00 | 1.00 | 0.42/0.32/0.26 | 328 | 100 | 100 |
| 50 | Reference | 1.00 | 1.00 | 0.76/0.14/0.10 | 325 | 0 | 0 |
| | TREE-QMC | 1.00 | 1.00 | 0.76/0.14/0.10 | 325 | 0 | 0 |
| | wTREE-QMC | 1.00 | 1.00 | 0.76/0.14/0.10 | 325 | 0 | 0 |
| | ASTRAL-IV | 1.00 | 1.00 | 0.76/0.14/0.10 | 325 | 0 | 0 |
| | wASTRAL | 1.00 | 1.00 | 0.76/0.14/0.10 | 325 | 0 | 0 |
| 52 | Reference | 1.00 | 0.99 | 0.40/0.32/0.28 | 395 | 100 | 100 |
| | TREE-QMC | 0.98 | 0.52 | 0.35/0.31/0.34 | 351 | 78 | 90 |
| | wTREE-QMC | 0.00 | 0.51 | 0.35/0.31/0.34 | 351 | 78 | 88 |
| 53 | Reference | 0.00 | 0.02 | 0.35/0.25/0.40 | 406 | 0 | 0 |
| | wTREE-QMC | 0.00 | 0.15 | 0.31/0.35/0.35 | 373 | 6 | 1 |
| 56 | Reference | 1.00 | 0.04 | 0.31/0.30/0.38 | 330 | 92 | 100 |
| 57 | Reference | 1.00 | 1.00 | 0.46/0.28/0.26 | 369 | 24 | 1 |

Continued on next page

Table S10 – continued from previous page

| Clade | Method | aBayes | PP | Quartets ($q_1/q_2/q_3$) | EN | CASTER-site | CASTER-pair |
|---|---|---|---|---|---|---|---|
| | TREE-QMC | 1.00 | 1.00 | 0.42/0.30/0.28 | 355 | 0 | 0 |
| | wTREE-QMC | 1.00 | 1.00 | 0.42/0.30/0.28 | 355 | 0 | 0 |
| | ASTRAL-IV | 1.00 | 1.00 | 0.42/0.37/0.21 | 374 | 100 | 100 |
| | wASTRAL | 1.00 | 1.00 | 0.42/0.30/0.28 | 355 | 0 | 0 |
| 58 | Reference | 1.00 | 0.08 | 0.34/0.38/0.28 | 372 | 0 | 0 |
| 61 | Reference | 1.00 | 1.00 | 0.56/0.16/0.28 | 247 | 90 | 100 |
| | TREE-QMC | 1.00 | 1.00 | 0.56/0.16/0.28 | 247 | 90 | 100 |
| | wTREE-QMC | 1.00 | 1.00 | 0.56/0.16/0.28 | 247 | 90 | 100 |
| | ASTRAL-IV | 1.00 | 1.00 | 0.56/0.16/0.28 | 247 | 90 | 100 |
| | wASTRAL | 1.00 | 1.00 | 0.56/0.16/0.28 | 247 | 90 | 100 |
| 64 | Reference | 1.00 | 1.00 | 0.73/0.15/0.12 | 322 | 12 | 2 |
| | TREE-QMC | 1.00 | 1.00 | 0.73/0.12/0.15 | 322 | 12 | 2 |
| | wTREE-QMC | 1.00 | 1.00 | 0.73/0.12/0.15 | 322 | 12 | 2 |
| | ASTRAL-IV | 1.00 | 1.00 | 0.73/0.12/0.15 | 322 | 12 | 2 |
| | wASTRAL | 1.00 | 1.00 | 0.73/0.12/0.15 | 322 | 12 | 2 |
| 66 | Reference | 0.00 | 1.00 | 0.42/0.27/0.31 | 374 | 1 | 0 |
| | TREE-QMC | 0.00 | 1.00 | 0.42/0.27/0.31 | 374 | 1 | 0 |
| | wTREE-QMC | 0.00 | 1.00 | 0.42/0.27/0.31 | 374 | 1 | 0 |
| | ASTRAL-IV | 0.00 | 1.00 | 0.42/0.31/0.27 | 374 | 1 | 0 |
| | wASTRAL | 0.00 | 1.00 | 0.42/0.31/0.27 | 374 | 1 | 0 |
| 69 | Reference | 1.00 | 1.00 | 0.80/0.09/0.11 | 364 | 100 | 100 |
| | TREE-QMC | 1.00 | 1.00 | 0.80/0.11/0.09 | 364 | 100 | 100 |
| | wTREE-QMC | 1.00 | 1.00 | 0.80/0.11/0.09 | 364 | 100 | 100 |
| | ASTRAL-IV | 1.00 | 1.00 | 0.80/0.11/0.09 | 364 | 100 | 100 |
| | wASTRAL | 1.00 | 1.00 | 0.80/0.11/0.09 | 364 | 100 | 100 |
| | CASTER-site | 1.00 | 1.00 | 0.88/0.05/0.07 | 298 | 84 | 74 |
| | CASTER-pair | 1.00 | 1.00 | 0.88/0.05/0.07 | 298 | 84 | 74 |
| 74 | Reference | 1.00 | 1.00 | 0.78/0.12/0.10 | 283 | 75 | 94 |
| | TREE-QMC | 1.00 | 1.00 | 0.78/0.12/0.10 | 283 | 75 | 94 |
| | wTREE-QMC | 1.00 | 1.00 | 0.78/0.12/0.10 | 283 | 75 | 94 |
| | ASTRAL-IV | 1.00 | 1.00 | 0.78/0.10/0.12 | 283 | 75 | 94 |
| | wASTRAL | 1.00 | 1.00 | 0.78/0.10/0.12 | 283 | 75 | 94 |
| | CASTER-site | 1.00 | 1.00 | 0.78/0.10/0.12 | 283 | 75 | 94 |
| | CASTER-pair | 1.00 | 1.00 | 0.78/0.12/0.10 | 283 | 75 | 94 |
| 79 | Reference | 1.00 | 0.91 | 0.40/0.34/0.26 | 198 | 0 | 0 |
| | TREE-QMC | 1.00 | 0.91 | 0.40/0.34/0.26 | 198 | 0 | 0 |
| | wTREE-QMC | 1.00 | 0.91 | 0.40/0.34/0.26 | 198 | 0 | 0 |
| | ASTRAL-IV | 1.00 | 0.91 | 0.40/0.34/0.26 | 198 | 0 | 0 |
| | wASTRAL | 1.00 | 0.91 | 0.40/0.34/0.26 | 198 | 0 | 0 |
| 84 | Reference | 1.00 | 0.96 | 0.39/0.31/0.30 | 328 | 89 | 68 |
| | TREE-QMC | 1.00 | 0.96 | 0.39/0.31/0.30 | 328 | 89 | 68 |
| | wTREE-QMC | 1.00 | 0.96 | 0.39/0.31/0.30 | 328 | 89 | 68 |
| | ASTRAL-IV | 1.00 | 0.96 | 0.39/0.31/0.30 | 328 | 89 | 68 |
| | wASTRAL | 1.00 | 0.96 | 0.39/0.31/0.30 | 328 | 89 | 68 |
| | CASTER-site | 1.00 | 0.96 | 0.39/0.31/0.30 | 328 | 89 | 68 |
| | CASTER-pair | 1.00 | 0.96 | 0.39/0.31/0.30 | 328 | 89 | 68 |

Continued on next page

Table S10 – continued from previous page

| Clade | Method | aBayes | PP | Quartets ($q_1/q_2/q_3$) | EN | CASTER-site | CASTER-pair |
|---|---|---|---|---|---|---|---|
| 86 | Reference | 1.00 | 1.00 | 0.47/0.27/0.26 | 184 | 23 | 0 |
| | TREE-QMC | 1.00 | 1.00 | 0.47/0.27/0.26 | 184 | 23 | 0 |
| | wTREE-QMC | 1.00 | 1.00 | 0.47/0.27/0.26 | 184 | 23 | 0 |
| | ASTRAL-IV | 1.00 | 1.00 | 0.47/0.27/0.26 | 184 | 23 | 0 |
| | wASTRAL | 1.00 | 1.00 | 0.47/0.27/0.26 | 184 | 23 | 0 |
| | CASTER-pair | 1.00 | 1.00 | 0.61/0.21/0.17 | 373 | 49 | 59 |
| 89 | Reference | 0.00 | 0.82 | 0.37/0.32/0.30 | 323 | 0 | 0 |
| | TREE-QMC | 0.00 | 0.82 | 0.37/0.32/0.30 | 323 | 0 | 0 |
| | wTREE-QMC | 0.00 | 0.82 | 0.37/0.32/0.30 | 323 | 0 | 0 |
| | ASTRAL-IV | 0.00 | 0.82 | 0.37/0.32/0.30 | 323 | 0 | 0 |
| | wASTRAL | 0.00 | 0.82 | 0.37/0.32/0.30 | 323 | 0 | 0 |
| 92 | Reference | 1.00 | 1.00 | 0.66/0.16/0.18 | 311 | 0 | 0 |
| | TREE-QMC | 1.00 | 1.00 | 0.66/0.16/0.18 | 311 | 0 | 0 |
| | wTREE-QMC | 1.00 | 1.00 | 0.66/0.16/0.18 | 311 | 0 | 0 |
| | ASTRAL-IV | 1.00 | 1.00 | 0.66/0.16/0.18 | 311 | 0 | 0 |
| | wASTRAL | 1.00 | 1.00 | 0.66/0.16/0.18 | 311 | 0 | 0 |
| 97 | TREE-QMC | 0.00 | 0.79 | 0.38/0.27/0.35 | 221 | 0 | 0 |
| | ASTRAL-IV | 0.00 | 0.79 | 0.38/0.35/0.27 | 221 | 0 | 0 |
| 98 | TREE-QMC | 0.00 | 0.69 | 0.38/0.26/0.36 | 274 | 100 | 100 |
| | wTREE-QMC | 0.00 | 0.69 | 0.38/0.26/0.36 | 274 | 100 | 100 |
| | ASTRAL-IV | 0.00 | 0.69 | 0.38/0.36/0.26 | 274 | 100 | 100 |
| | wASTRAL | 0.00 | 0.69 | 0.38/0.36/0.26 | 274 | 100 | 100 |
| | CASTER-site | 1.00 | 0.95 | 0.40/0.35/0.25 | 275 | 100 | 100 |
| | CASTER-pair | 1.00 | 1.00 | 0.65/0.19/0.16 | 258 | 100 | 100 |
| 99 | TREE-QMC | 1.00 | 0.43 | 0.35/0.31/0.35 | 373 | 0 | 0 |
| | wASTRAL | 1.00 | 0.20 | 0.36/0.25/0.39 | 324 | 0 | 0 |
| 100 | TREE-QMC | 1.00 | 0.01 | 0.36/0.41/0.23 | 405 | 0 | 0 |
| | wTREE-QMC | 0.00 | 0.90 | 0.38/0.34/0.28 | 372 | 0 | 0 |
| 101 | TREE-QMC | 0.00 | 0.93 | 0.38/0.31/0.30 | 330 | 8 | 0 |
| | wTREE-QMC | 0.00 | 0.93 | 0.38/0.31/0.30 | 330 | 8 | 0 |
| | wASTRAL | 1.00 | 0.76 | 0.40/0.22/0.38 | 374 | 100 | 100 |
| 102 | wTREE-QMC | 0.58 | 0.17 | 0.35/0.27/0.38 | 221 | 100 | 100 |
| | wASTRAL | 0.53 | 0.17 | 0.35/0.27/0.38 | 221 | 100 | 100 |
| | CASTER-site | 1.00 | 1.00 | 0.44/0.21/0.35 | 272 | 84 | 98 |
| | CASTER-pair | 1.00 | 1.00 | 0.44/0.35/0.21 | 272 | 84 | 98 |
| 103 | ASTRAL-IV | 0.00 | 0.57 | 0.35/0.31/0.33 | 351 | 17 | 32 |
| 104 | ASTRAL-IV | 0.00 | 0.96 | 0.40/0.24/0.36 | 324 | 1 | 0 |
| 105 | ASTRAL-IV | 0.00 | 0.97 | 0.40/0.26/0.34 | 345 | 0 | 0 |
| | wASTRAL | 0.00 | 0.99 | 0.41/0.36/0.23 | 405 | 0 | 0 |
| 106 | ASTRAL-IV | 0.00 | 0.24 | 0.38/0.22/0.40 | 374 | 0 | 0 |
| 107 | wASTRAL | 1.00 | 0.22 | 0.33/0.31/0.36 | 351 | 79 | 74 |
| 108 | CASTER-site | 1.00 | 0.00 | 0.30/0.43/0.27 | 261 | 100 | 100 |
| | CASTER-pair | 1.00 | 0.00 | 0.30/0.27/0.43 | 261 | 100 | 100 |

Continued on next page

Table S10 – continued from previous page

| Clade | Method | aBayes | PP | Quartets ($q_1/q_2/q_3$) | EN | CASTER-site | CASTER-pair |
|---|---|---|---|---|---|---|---|
| 109 | CASTER-site | 0.00 | 0.00 | 0.34/0.56/0.10 | 234 | 78 | 49 |
| 110 | CASTER-site | 1.00 | 0.00 | 0.24/0.16/0.60 | 291 | 45 | 0 |
| 111 | CASTER-site | 1.00 | 1.00 | 0.83/0.10/0.07 | 401 | 100 | 99 |
| 112 | CASTER-site | 0.00 | 0.00 | 0.09/0.76/0.15 | 317 | 71 | 74 |
| 113 | CASTER-site | 0.00 | 0.00 | 0.13/0.74/0.13 | 268 | 80 | 83 |
| | CASTER-pair | 0.00 | 0.00 | 0.13/0.74/0.13 | 268 | 80 | 83 |
| 114 | CASTER-site | 0.00 | 0.00 | 0.31/0.43/0.26 | 400 | 100 | 100 |
| | CASTER-pair | 0.00 | 0.00 | 0.31/0.26/0.43 | 400 | 100 | 100 |
| 115 | CASTER-site | 0.00 | 0.37 | 0.34/0.33/0.33 | 330 | 70 | 84 |
| | CASTER-pair | 0.00 | 0.37 | 0.34/0.33/0.33 | 330 | 70 | 84 |
| 116 | CASTER-site | 0.00 | 0.00 | 0.12/0.09/0.79 | 265 | 80 | 12 |
| 117 | CASTER-site | 0.00 | 0.00 | 0.22/0.26/0.52 | 330 | 99 | 100 |
| | CASTER-pair | 0.00 | 0.00 | 0.22/0.26/0.52 | 330 | 99 | 100 |
| 118 | CASTER-site | 0.00 | 0.00 | 0.29/0.52/0.19 | 375 | 100 | 100 |
| | CASTER-pair | 0.00 | 0.00 | 0.29/0.52/0.19 | 375 | 100 | 100 |
| 119 | CASTER-site | 1.00 | 1.00 | 0.41/0.29/0.30 | 405 | 98 | 97 |
| | CASTER-pair | 1.00 | 1.00 | 0.41/0.29/0.30 | 405 | 98 | 97 |
| 120 | CASTER-site | 0.00 | 0.18 | 0.36/0.39/0.25 | 276 | 94 | 92 |
| | CASTER-pair | 0.00 | 0.18 | 0.36/0.39/0.25 | 276 | 94 | 92 |
| 121 | CASTER-site | 1.00 | 0.00 | 0.26/0.33/0.40 | 351 | 98 | 100 |
| | CASTER-pair | 1.00 | 0.00 | 0.26/0.33/0.40 | 351 | 98 | 100 |
| 122 | CASTER-site | 0.00 | 0.00 | 0.12/0.15/0.73 | 322 | 88 | 98 |
| | CASTER-pair | 0.00 | 0.00 | 0.12/0.15/0.73 | 322 | 88 | 98 |
| 123 | CASTER-site | 0.00 | 0.01 | 0.31/0.29/0.40 | 310 | 69 | 62 |
| | CASTER-pair | 0.00 | 0.01 | 0.31/0.29/0.40 | 310 | 69 | 62 |
| 124 | CASTER-site | 0.00 | 0.00 | 0.31/0.27/0.42 | 374 | 98 | 100 |
| | CASTER-pair | 0.00 | 0.00 | 0.31/0.27/0.42 | 374 | 98 | 100 |
| 125 | CASTER-site | 0.00 | 0.99 | 0.42/0.27/0.32 | 262 | 70 | 98 |
| | CASTER-pair | 0.00 | 0.99 | 0.42/0.27/0.32 | 262 | 70 | 98 |
| 126 | CASTER-site | 0.00 | 0.00 | 0.21/0.17/0.61 | 373 | 50 | 32 |
| 127 | CASTER-site | 0.00 | 0.00 | 0.18/0.64/0.17 | 339 | 100 | 100 |
| | CASTER-pair | 0.00 | 0.00 | 0.18/0.64/0.17 | 339 | 100 | 100 |
| 128 | CASTER-site | 0.00 | 0.42 | 0.36/0.37/0.27 | 184 | 98 | 100 |
| | CASTER-pair | 1.00 | 0.07 | 0.34/0.40/0.26 | 198 | 100 | 100 |
| 129 | CASTER-site | 1.00 | 0.05 | 0.32/0.29/0.39 | 312 | 99 | 100 |
| | CASTER-pair | 1.00 | 0.05 | 0.32/0.39/0.29 | 312 | 99 | 100 |
| 130 | CASTER-pair | 0.00 | 0.00 | 0.18/0.19/0.62 | 371 | 43 | 86 |

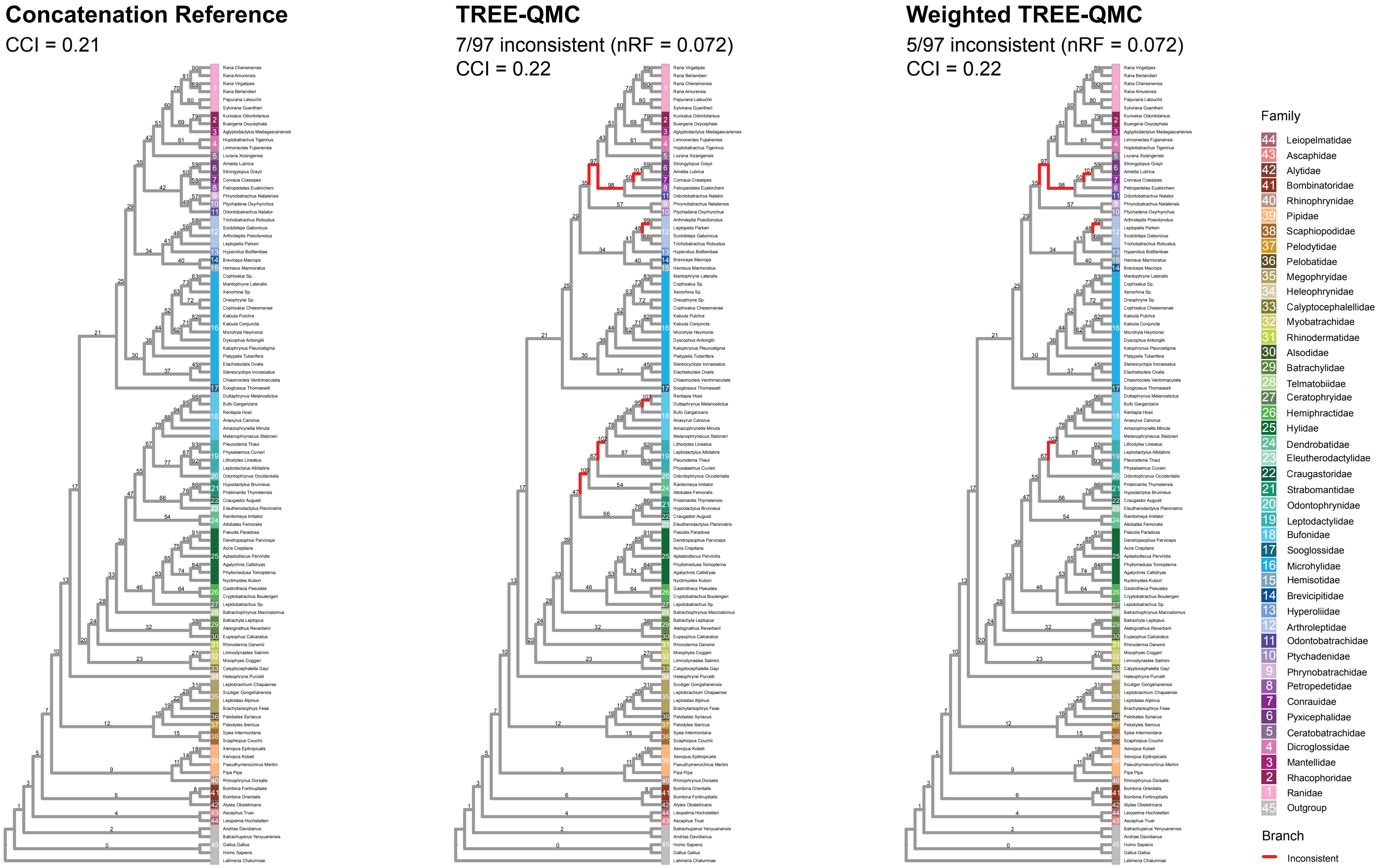

Figure S14: **Published concatenation reference tree as well as trees estimated with TREE-QMC, and weighted TREE-QMC on frogs dataset.** Branches are labeled with identifiers. Branch support is given in Table S11.

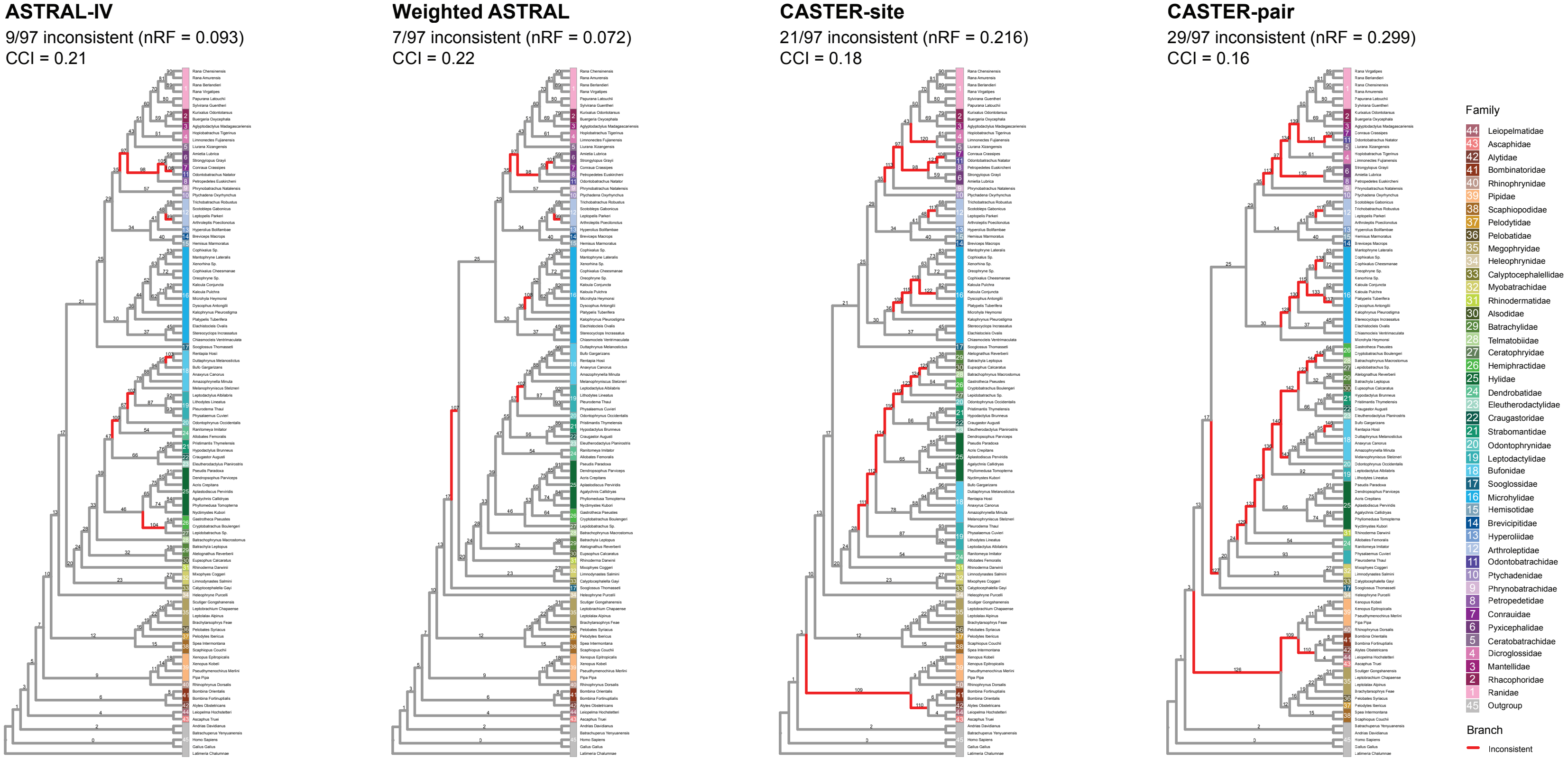

Figure S15: **Trees estimated with ASTRAL-IV, weighted ASTRAL-IV, CASTER-site, and CASTER-pair on frogs dataset.** Branches are labeled with identifiers. Branch support is given in Table S11.

Table S11: **Frogs branch support.** Branch support values across species tree estimation methods, excluding clades that appear in all 7 trees with unanimous support (aBayes $\geq 0.9$, PP $\geq 0.9$, CASTER-site $\geq 90$, CASTER-pair $\geq 90$). aBayes support was computed with IQ-TREE-2 (range is 0.333 to 1 but can be 0 on fixed trees. PP is the local posterior probability computed with with ASTRAL-III given binary gene trees (range: 0 to 1). $q1$ is the quartet support corresponding to the branch resolution in the species tree, and $q2$ and $q3$ are the alternative resolutions (range: 0 to 1).EN is the effective number of gene trees. CASTER-pair and CASTER-site are the branch support given by these respective methods (range: 0 to 100).

| Clade | Method | aBayes | PP | Quartets ($q_1/q_2/q_3$) | EN | CASTER-site | CASTER-pair |
|---|---|---|---|---|---|---|---|
| 5 | Reference | 1.00 | 1.00 | 0.68/0.09/0.24 | 92 | 9 | 0 |
| | TREE-QMC | 1.00 | 1.00 | 0.68/0.24/0.09 | 92 | 9 | 0 |
| | wTREE-QMC | 1.00 | 1.00 | 0.68/0.24/0.09 | 92 | 9 | 0 |
| | ASTRAL-IV | 1.00 | 1.00 | 0.68/0.24/0.09 | 92 | 9 | 0 |
| | wASTRAL | 1.00 | 1.00 | 0.68/0.24/0.09 | 92 | 9 | 0 |
| 7 | Reference | 1.00 | 1.00 | 0.80/0.10/0.10 | 93 | 42 | 83 |
| | TREE-QMC | 1.00 | 1.00 | 0.80/0.10/0.10 | 93 | 42 | 83 |
| | wTREE-QMC | 1.00 | 1.00 | 0.80/0.10/0.10 | 93 | 42 | 83 |
| | ASTRAL-IV | 1.00 | 1.00 | 0.80/0.10/0.10 | 93 | 42 | 83 |
| | wASTRAL | 1.00 | 1.00 | 0.80/0.10/0.10 | 93 | 42 | 83 |
| 10 | Reference | 1.00 | 1.00 | 0.61/0.23/0.16 | 95 | 98 | 99 |
| | TREE-QMC | 1.00 | 1.00 | 0.61/0.16/0.23 | 95 | 98 | 99 |
| | wTREE-QMC | 1.00 | 1.00 | 0.61/0.16/0.23 | 95 | 98 | 99 |
| | ASTRAL-IV | 1.00 | 1.00 | 0.61/0.16/0.23 | 95 | 98 | 99 |
| | wASTRAL | 1.00 | 1.00 | 0.61/0.16/0.23 | 95 | 98 | 99 |
| | CASTER-site | 1.00 | 1.00 | 0.72/0.11/0.17 | 95 | 68 | 3 |
| 14 | Reference | 1.00 | 1.00 | 0.61/0.23/0.16 | 70 | 67 | 92 |
| | TREE-QMC | 1.00 | 1.00 | 0.61/0.23/0.16 | 70 | 67 | 92 |
| | wTREE-QMC | 1.00 | 1.00 | 0.61/0.23/0.16 | 70 | 67 | 92 |
| | ASTRAL-IV | 1.00 | 1.00 | 0.61/0.23/0.16 | 70 | 67 | 92 |
| | wASTRAL | 1.00 | 1.00 | 0.61/0.23/0.16 | 70 | 67 | 92 |
| | CASTER-site | 1.00 | 1.00 | 0.61/0.16/0.23 | 70 | 67 | 92 |
| | CASTER-pair | 1.00 | 1.00 | 0.61/0.23/0.16 | 70 | 67 | 92 |
| 17 | Reference | 1.00 | 1.00 | 0.84/0.03/0.13 | 84 | 99 | 80 |
| | TREE-QMC | 1.00 | 1.00 | 0.84/0.13/0.03 | 84 | 99 | 80 |
| | wTREE-QMC | 1.00 | 1.00 | 0.84/0.13/0.03 | 84 | 99 | 80 |
| | ASTRAL-IV | 1.00 | 1.00 | 0.84/0.03/0.13 | 84 | 99 | 80 |
| | wASTRAL | 1.00 | 1.00 | 0.77/0.11/0.12 | 77 | 91 | 26 |
| | CASTER-site | 1.00 | 1.00 | 0.84/0.03/0.13 | 84 | 99 | 80 |
| | CASTER-pair | 1.00 | 1.00 | 0.84/0.03/0.13 | 84 | 99 | 78 |
| 21 | Reference | 1.00 | 0.88 | 0.43/0.36/0.21 | 86 | 87 | 26 |
| | TREE-QMC | 1.00 | 0.88 | 0.43/0.21/0.36 | 86 | 87 | 26 |
| | wTREE-QMC | 1.00 | 0.88 | 0.43/0.21/0.36 | 86 | 87 | 26 |
| | ASTRAL-IV | 1.00 | 0.88 | 0.43/0.21/0.36 | 86 | 87 | 26 |
| | CASTER-site | 1.00 | 0.88 | 0.43/0.21/0.36 | 86 | 87 | 26 |
| 27 | Reference | 1.00 | 1.00 | 0.96/0.01/0.04 | 78 | 100 | 86 |
| | TREE-QMC | 1.00 | 1.00 | 0.96/0.04/0.01 | 78 | 100 | 86 |
| | wTREE-QMC | 1.00 | 1.00 | 0.96/0.04/0.01 | 78 | 100 | 86 |
| | ASTRAL-IV | 1.00 | 1.00 | 0.96/0.04/0.01 | 78 | 100 | 86 |
| | wASTRAL | 1.00 | 1.00 | 0.96/0.04/0.01 | 78 | 100 | 86 |

Continued on next page

Table S11 – continued from previous page

| Clade | Method | aBayes | PP | Quartets ($q_1/q_2/q_3$) | EN | CASTER-site | CASTER-pair |
|---|---|---|---|---|---|---|---|
| | CASTER-site | 1.00 | 1.00 | 0.96/0.01/0.04 | 78 | 100 | 86 |
| | CASTER-pair | 1.00 | 1.00 | 0.96/0.04/0.01 | 78 | 100 | 86 |
| 28 | Reference | 1.00 | 1.00 | 0.53/0.16/0.31 | 83 | 64 | 52 |
| | TREE-QMC | 1.00 | 1.00 | 0.53/0.31/0.16 | 83 | 64 | 52 |
| | wTREE-QMC | 1.00 | 1.00 | 0.53/0.31/0.16 | 83 | 64 | 52 |
| | ASTRAL-IV | 1.00 | 1.00 | 0.53/0.31/0.16 | 83 | 64 | 52 |
| | wASTRAL | 1.00 | 1.00 | 0.53/0.31/0.16 | 83 | 64 | 52 |
| | CASTER-site | 1.00 | 1.00 | 0.66/0.22/0.11 | 81 | 90 | 15 |
| 29 | Reference | 1.00 | 0.84 | 0.41/0.27/0.32 | 95 | 100 | 100 |
| | TREE-QMC | 1.00 | 0.84 | 0.41/0.32/0.27 | 95 | 100 | 100 |
| | wTREE-QMC | 1.00 | 0.84 | 0.41/0.32/0.27 | 95 | 100 | 100 |
| | ASTRAL-IV | 1.00 | 0.84 | 0.41/0.32/0.27 | 95 | 100 | 100 |
| | wASTRAL | 1.00 | 0.84 | 0.41/0.32/0.27 | 95 | 100 | 100 |
| | CASTER-site | 1.00 | 0.84 | 0.41/0.32/0.27 | 95 | 100 | 100 |
| | CASTER-pair | 1.00 | 0.84 | 0.41/0.27/0.32 | 95 | 100 | 100 |
| 33 | Reference | 1.00 | 0.89 | 0.43/0.33/0.24 | 88 | 0 | 0 |
| | TREE-QMC | 1.00 | 0.89 | 0.43/0.33/0.24 | 88 | 0 | 0 |
| | wTREE-QMC | 1.00 | 0.89 | 0.43/0.33/0.24 | 88 | 0 | 0 |
| | ASTRAL-IV | 1.00 | 0.89 | 0.43/0.33/0.24 | 88 | 0 | 0 |
| | wASTRAL | 1.00 | 0.89 | 0.43/0.33/0.24 | 88 | 0 | 0 |
| 36 | Reference | 1.00 | 0.94 | 0.52/0.15/0.33 | 32 | 92 | 100 |
| | TREE-QMC | 1.00 | 0.94 | 0.52/0.15/0.33 | 32 | 92 | 100 |
| | wTREE-QMC | 1.00 | 0.94 | 0.52/0.15/0.33 | 32 | 92 | 100 |
| | ASTRAL-IV | 1.00 | 0.94 | 0.52/0.33/0.15 | 32 | 92 | 100 |
| | wASTRAL | 1.00 | 0.87 | 0.42/0.29/0.29 | 85 | 69 | 100 |
| | CASTER-site | 1.00 | 0.87 | 0.42/0.29/0.29 | 85 | 69 | 100 |
| 39 | Reference | 1.00 | 0.91 | 0.43/0.28/0.29 | 88 | 0 | 0 |
| | TREE-QMC | 1.00 | 0.91 | 0.43/0.29/0.28 | 88 | 0 | 0 |
| | wTREE-QMC | 1.00 | 0.91 | 0.43/0.29/0.28 | 88 | 0 | 0 |
| | ASTRAL-IV | 1.00 | 0.91 | 0.43/0.28/0.29 | 88 | 0 | 0 |
| | wASTRAL | 1.00 | 0.91 | 0.43/0.28/0.29 | 88 | 0 | 0 |
| 42 | Reference | 1.00 | 0.29 | 0.32/0.34/0.34 | 92 | 23 | 0 |
| 43 | Reference | 1.00 | 1.00 | 0.50/0.24/0.25 | 83 | 88 | 100 |
| | TREE-QMC | 1.00 | 0.99 | 0.49/0.26/0.25 | 83 | 39 | 88 |
| | wTREE-QMC | 1.00 | 0.99 | 0.49/0.26/0.25 | 83 | 39 | 88 |
| | ASTRAL-IV | 1.00 | 0.99 | 0.49/0.26/0.25 | 83 | 39 | 88 |
| | wASTRAL | 1.00 | 0.99 | 0.49/0.26/0.25 | 83 | 39 | 88 |
| | CASTER-site | 1.00 | 1.00 | 0.54/0.24/0.22 | 88 | 68 | 97 |
| 44 | Reference | 0.00 | 0.90 | 0.50/0.28/0.22 | 29 | 1 | 0 |
| | TREE-QMC | 0.00 | 0.90 | 0.50/0.22/0.28 | 29 | 1 | 0 |
| | wTREE-QMC | 0.00 | 0.90 | 0.50/0.22/0.28 | 29 | 1 | 0 |
| | ASTRAL-IV | 0.00 | 0.90 | 0.50/0.22/0.28 | 29 | 1 | 0 |
| 46 | Reference | 1.00 | 0.46 | 0.36/0.29/0.35 | 92 | 98 | 100 |
| | TREE-QMC | 1.00 | 0.46 | 0.36/0.29/0.35 | 92 | 98 | 100 |
| | wTREE-QMC | 1.00 | 0.46 | 0.36/0.29/0.35 | 92 | 98 | 100 |
| | ASTRAL-IV | 1.00 | 0.52 | 0.38/0.26/0.36 | 95 | 94 | 81 |

Continued on next page

Table S11 – continued from previous page

| Clade | Method | aBayes | PP | Quartets ($q_1/q_2/q_3$) | EN | CASTER-site | CASTER-pair |
|---|---|---|---|---|---|---|---|
| | wASTRAL | 1.00 | 0.46 | 0.36/0.35/0.29 | 92 | 98 | 100 |
| 47 | Reference | 1.00 | 0.90 | 0.43/0.26/0.32 | 90 | 4 | 0 |
| | TREE-QMC | 1.00 | 0.98 | 0.46/0.26/0.28 | 94 | 6 | 1 |
| | wTREE-QMC | 1.00 | 0.90 | 0.43/0.32/0.26 | 90 | 4 | 0 |
| | ASTRAL-IV | 1.00 | 0.98 | 0.46/0.26/0.28 | 94 | 6 | 1 |
| | wASTRAL | 1.00 | 0.90 | 0.43/0.26/0.32 | 90 | 4 | 0 |
| 49 | Reference | 1.00 | 0.23 | 0.34/0.27/0.39 | 91 | 1 | 0 |
| 50 | Reference | 1.00 | 0.91 | 0.43/0.25/0.32 | 90 | 90 | 100 |
| | TREE-QMC | 1.00 | 0.34 | 0.36/0.25/0.39 | 69 | 24 | 14 |
| | wTREE-QMC | 1.00 | 0.34 | 0.36/0.25/0.39 | 69 | 24 | 14 |
| | wASTRAL | 1.00 | 0.34 | 0.36/0.25/0.39 | 69 | 24 | 14 |
| 51 | Reference | 1.00 | 0.86 | 0.42/0.28/0.29 | 81 | 16 | 12 |
| | TREE-QMC | 1.00 | 0.86 | 0.42/0.28/0.29 | 81 | 16 | 12 |
| | wTREE-QMC | 1.00 | 0.86 | 0.42/0.28/0.29 | 81 | 16 | 12 |
| | ASTRAL-IV | 1.00 | 0.86 | 0.42/0.28/0.29 | 81 | 16 | 12 |
| | wASTRAL | 1.00 | 0.86 | 0.42/0.28/0.29 | 81 | 16 | 12 |
| 52 | Reference | 1.00 | 1.00 | 0.71/0.14/0.15 | 83 | 100 | 100 |
| | TREE-QMC | 1.00 | 1.00 | 0.71/0.15/0.14 | 83 | 100 | 100 |
| | wTREE-QMC | 1.00 | 1.00 | 0.71/0.15/0.14 | 83 | 100 | 100 |
| | ASTRAL-IV | 1.00 | 1.00 | 0.71/0.15/0.14 | 83 | 100 | 100 |
| | wASTRAL | 1.00 | 1.00 | 0.73/0.14/0.12 | 32 | 84 | 7 |
| 53 | Reference | 1.00 | 0.44 | 0.36/0.28/0.36 | 87 | 6 | 0 |
| | TREE-QMC | 1.00 | 0.44 | 0.36/0.36/0.28 | 87 | 6 | 0 |
| | wTREE-QMC | 1.00 | 0.44 | 0.36/0.36/0.28 | 87 | 6 | 0 |
| | wASTRAL | 1.00 | 0.44 | 0.36/0.36/0.28 | 87 | 6 | 0 |
| 55 | Reference | 1.00 | 0.32 | 0.34/0.36/0.30 | 90 | 96 | 100 |
| | wTREE-QMC | 1.00 | 0.32 | 0.34/0.30/0.36 | 90 | 96 | 100 |
| | wASTRAL | 1.00 | 0.32 | 0.34/0.30/0.36 | 90 | 96 | 100 |
| 56 | Reference | 0.00 | 0.07 | 0.31/0.25/0.44 | 65 | 26 | 0 |
| 57 | Reference | 1.00 | 0.86 | 0.42/0.30/0.28 | 86 | 17 | 1 |
| | TREE-QMC | 1.00 | 0.96 | 0.45/0.28/0.27 | 88 | 12 | 2 |
| | wTREE-QMC | 1.00 | 0.96 | 0.45/0.28/0.27 | 88 | 12 | 2 |
| | ASTRAL-IV | 1.00 | 0.96 | 0.45/0.27/0.28 | 88 | 12 | 2 |
| | wASTRAL | 1.00 | 0.96 | 0.45/0.27/0.28 | 88 | 12 | 2 |
| 58 | Reference | 0.00 | 0.08 | 0.33/0.44/0.23 | 68 | 43 | 34 |
| 60 | Reference | 1.00 | 0.90 | 0.43/0.33/0.24 | 86 | 45 | 94 |
| | TREE-QMC | 1.00 | 0.90 | 0.43/0.24/0.33 | 86 | 45 | 94 |
| | wTREE-QMC | 1.00 | 0.90 | 0.43/0.24/0.33 | 86 | 45 | 94 |
| | ASTRAL-IV | 1.00 | 0.90 | 0.43/0.33/0.24 | 86 | 45 | 94 |
| | wASTRAL | 1.00 | 0.90 | 0.43/0.33/0.24 | 86 | 45 | 94 |
| | CASTER-site | 1.00 | 0.94 | 0.44/0.23/0.32 | 88 | 46 | 92 |
| | CASTER-pair | 1.00 | 1.00 | 0.56/0.24/0.20 | 92 | 61 | 89 |
| 62 | Reference | 1.00 | 0.93 | 0.44/0.29/0.27 | 78 | 17 | 0 |
| | TREE-QMC | 1.00 | 0.93 | 0.44/0.27/0.29 | 78 | 17 | 0 |

Continued on next page

Table S11 – continued from previous page

| Clade | Method | aBayes | PP | Quartets ($q_1/q_2/q_3$) | EN | CASTER-site | CASTER-pair |
|---|---|---|---|---|---|---|---|
| | wTREE-QMC | 1.00 | 0.93 | 0.44/0.27/0.29 | 78 | 17 | 0 |
| | ASTRAL-IV | 1.00 | 0.93 | 0.44/0.27/0.29 | 78 | 17 | 0 |
| | wASTRAL | 1.00 | 0.93 | 0.44/0.27/0.29 | 78 | 17 | 0 |
| 65 | Reference | 1.00 | 1.00 | 0.56/0.19/0.25 | 88 | 40 | 0 |
| | TREE-QMC | 1.00 | 1.00 | 0.56/0.25/0.19 | 88 | 40 | 0 |
| | wTREE-QMC | 1.00 | 1.00 | 0.56/0.25/0.19 | 88 | 40 | 0 |
| | ASTRAL-IV | 1.00 | 1.00 | 0.58/0.24/0.18 | 92 | 50 | 0 |
| | wASTRAL | 1.00 | 1.00 | 0.56/0.25/0.19 | 88 | 40 | 0 |
| | CASTER-site | 1.00 | 1.00 | 0.61/0.20/0.19 | 92 | 78 | 12 |
| | CASTER-pair | 1.00 | 1.00 | 0.61/0.21/0.19 | 92 | 89 | 39 |
| 67 | Reference | 1.00 | 0.97 | 0.45/0.30/0.25 | 94 | 16 | 1 |
| | TREE-QMC | 0.00 | 0.80 | 0.41/0.33/0.26 | 87 | 63 | 100 |
| | wTREE-QMC | 1.00 | 0.83 | 0.41/0.27/0.32 | 89 | 58 | 59 |
| | ASTRAL-IV | 0.00 | 0.80 | 0.41/0.33/0.26 | 87 | 63 | 100 |
| | wASTRAL | 1.00 | 0.83 | 0.41/0.27/0.32 | 89 | 58 | 59 |
| 71 | Reference | 1.00 | 1.00 | 0.62/0.20/0.18 | 75 | 26 | 0 |
| | TREE-QMC | 1.00 | 1.00 | 0.62/0.18/0.20 | 75 | 26 | 0 |
| | wTREE-QMC | 1.00 | 1.00 | 0.62/0.18/0.20 | 75 | 26 | 0 |
| | ASTRAL-IV | 1.00 | 1.00 | 0.62/0.18/0.20 | 75 | 26 | 0 |
| | wASTRAL | 1.00 | 1.00 | 0.62/0.18/0.20 | 75 | 26 | 0 |
| 73 | Reference | 1.00 | 1.00 | 0.70/0.22/0.08 | 88 | 72 | 16 |
| | TREE-QMC | 1.00 | 1.00 | 0.70/0.08/0.22 | 88 | 72 | 16 |
| | wTREE-QMC | 1.00 | 1.00 | 0.70/0.08/0.22 | 88 | 72 | 16 |
| | ASTRAL-IV | 1.00 | 1.00 | 0.70/0.08/0.22 | 88 | 72 | 16 |
| | wASTRAL | 1.00 | 1.00 | 0.70/0.08/0.22 | 88 | 72 | 16 |
| | CASTER-site | 1.00 | 1.00 | 0.70/0.08/0.22 | 88 | 72 | 16 |
| 77 | Reference | 0.00 | 0.20 | 0.31/0.32/0.37 | 89 | 41 | 0 |
| 85 | Reference | 1.00 | 1.00 | 0.76/0.12/0.12 | 90 | 68 | 69 |
| | TREE-QMC | 1.00 | 1.00 | 0.76/0.12/0.12 | 90 | 68 | 69 |
| | wTREE-QMC | 1.00 | 1.00 | 0.76/0.12/0.12 | 90 | 68 | 69 |
| | ASTRAL-IV | 1.00 | 1.00 | 0.76/0.12/0.12 | 90 | 68 | 69 |
| | wASTRAL | 1.00 | 1.00 | 0.76/0.12/0.12 | 90 | 68 | 69 |
| | CASTER-site | 1.00 | 1.00 | 0.76/0.12/0.12 | 90 | 68 | 69 |
| | CASTER-pair | 1.00 | 1.00 | 0.76/0.12/0.12 | 90 | 68 | 69 |
| 86 | Reference | 1.00 | 1.00 | 0.55/0.28/0.17 | 80 | 63 | 64 |
| | TREE-QMC | 1.00 | 1.00 | 0.55/0.17/0.28 | 80 | 63 | 64 |
| | wTREE-QMC | 1.00 | 1.00 | 0.55/0.17/0.28 | 80 | 63 | 64 |
| | ASTRAL-IV | 1.00 | 1.00 | 0.55/0.17/0.28 | 80 | 63 | 64 |
| | wASTRAL | 1.00 | 1.00 | 0.55/0.17/0.28 | 80 | 63 | 64 |
| | CASTER-site | 1.00 | 1.00 | 0.55/0.17/0.28 | 80 | 63 | 64 |
| | CASTER-pair | 1.00 | 1.00 | 0.55/0.28/0.17 | 80 | 63 | 64 |
| 87 | Reference | 1.00 | 1.00 | 0.61/0.22/0.17 | 87 | 80 | 40 |
| | TREE-QMC | 1.00 | 1.00 | 0.64/0.17/0.19 | 92 | 100 | 68 |
| | wTREE-QMC | 1.00 | 1.00 | 0.64/0.17/0.19 | 92 | 100 | 68 |
| | ASTRAL-IV | 1.00 | 1.00 | 0.64/0.17/0.19 | 92 | 100 | 68 |
| | wASTRAL | 1.00 | 1.00 | 0.64/0.17/0.19 | 92 | 100 | 68 |

Continued on next page

Table S11 – continued from previous page

| Clade | Method | aBayes | PP | Quartets ($q_1/q_2/q_3$) | EN | CASTER-site | CASTER-pair |
|---|---|---|---|---|---|---|---|
| | CASTER-site | 1.00 | 1.00 | 0.70/0.16/0.15 | 92 | 100 | 6 |
| 96 | Reference | 0.84 | 0.25 | 0.32/0.36/0.33 | 73 | 70 | 7 |
| | wTREE-QMC | 0.84 | 0.25 | 0.32/0.36/0.33 | 73 | 70 | 7 |
| | wASTRAL | 0.84 | 0.25 | 0.32/0.36/0.33 | 73 | 70 | 7 |
| | CASTER-site | 0.86 | 0.25 | 0.32/0.33/0.36 | 73 | 70 | 7 |
| 97 | TREE-QMC | 1.00 | 0.61 | 0.38/0.31/0.32 | 92 | 100 | 100 |
| | wTREE-QMC | 1.00 | 0.61 | 0.38/0.31/0.32 | 92 | 100 | 100 |
| | ASTRAL-IV | 1.00 | 0.61 | 0.38/0.31/0.32 | 92 | 100 | 100 |
| | wASTRAL | 1.00 | 0.61 | 0.38/0.31/0.32 | 92 | 100 | 100 |
| | CASTER-site | 1.00 | 0.70 | 0.39/0.30/0.32 | 90 | 98 | 100 |
| | CASTER-pair | 1.00 | 0.57 | 0.38/0.25/0.36 | 90 | 96 | 100 |
| 98 | TREE-QMC | 0.67 | 0.55 | 0.38/0.35/0.27 | 91 | 95 | 48 |
| | wTREE-QMC | 0.65 | 0.55 | 0.38/0.35/0.27 | 91 | 95 | 48 |
| | ASTRAL-IV | 1.00 | 0.55 | 0.38/0.26/0.36 | 70 | 80 | 52 |
| | wASTRAL | 0.54 | 0.55 | 0.38/0.35/0.27 | 91 | 95 | 48 |
| | CASTER-site | 1.00 | 0.82 | 0.41/0.33/0.26 | 91 | 90 | 78 |
| 99 | TREE-QMC | 1.00 | 0.89 | 0.44/0.31/0.25 | 65 | 10 | 0 |
| | wTREE-QMC | 1.00 | 0.89 | 0.44/0.31/0.25 | 65 | 10 | 0 |
| | ASTRAL-IV | 1.00 | 0.89 | 0.44/0.25/0.31 | 65 | 10 | 0 |
| | wASTRAL | 1.00 | 0.89 | 0.44/0.25/0.31 | 65 | 10 | 0 |
| 100 | TREE-QMC | 0.00 | 0.50 | 0.36/0.30/0.34 | 90 | 2 | 0 |
| | ASTRAL-IV | 0.00 | 0.50 | 0.36/0.30/0.34 | 90 | 2 | 0 |
| 101 | TREE-QMC | 0.00 | 0.89 | 0.44/0.33/0.23 | 68 | 32 | 65 |
| | wTREE-QMC | 0.00 | 0.89 | 0.44/0.33/0.23 | 68 | 32 | 65 |
| | wASTRAL | 0.00 | 0.89 | 0.44/0.33/0.23 | 68 | 32 | 65 |
| 102 | TREE-QMC | 0.00 | 0.54 | 0.37/0.31/0.32 | 89 | 0 | 0 |
| | wTREE-QMC | 0.00 | 0.54 | 0.37/0.31/0.32 | 89 | 0 | 0 |
| | ASTRAL-IV | 0.00 | 0.54 | 0.37/0.31/0.32 | 89 | 0 | 0 |
| | wASTRAL | 0.00 | 0.54 | 0.37/0.31/0.32 | 89 | 0 | 0 |
| 103 | TREE-QMC | 0.15 | 0.46 | 0.36/0.33/0.32 | 73 | 27 | 0 |
| | ASTRAL-IV | 0.14 | 0.46 | 0.36/0.33/0.32 | 73 | 27 | 0 |
| 104 | ASTRAL-IV | 0.00 | 0.42 | 0.36/0.28/0.36 | 87 | 93 | 100 |
| 105 | ASTRAL-IV | 0.00 | 0.75 | 0.41/0.29/0.30 | 69 | 36 | 66 |
| 106 | ASTRAL-IV | 0.00 | 0.54 | 0.39/0.37/0.24 | 88 | 79 | 97 |
| | CASTER-site | 0.00 | 0.85 | 0.44/0.35/0.21 | 68 | 86 | 92 |
| | CASTER-pair | 1.00 | 0.65 | 0.39/0.26/0.35 | 81 | 93 | 77 |
| 107 | wASTRAL | 0.00 | 0.10 | 0.36/0.43/0.21 | 86 | 10 | 5 |
| 108 | wASTRAL | 0.99 | 0.06 | 0.28/0.50/0.22 | 29 | 53 | 83 |
| | CASTER-site | 1.00 | 1.00 | 0.69/0.15/0.16 | 76 | 55 | 0 |
| 109 | CASTER-site | 0.00 | 0.00 | 0.11/0.80/0.09 | 93 | 74 | 100 |
| | CASTER-pair | 1.00 | 1.00 | 0.59/0.20/0.21 | 93 | 100 | 100 |
| 110 | CASTER-site | 1.00 | 1.00 | 0.83/0.07/0.10 | 92 | 100 | 100 |
| | CASTER-pair | 1.00 | 1.00 | 0.83/0.10/0.07 | 92 | 100 | 100 |

Continued on next page

Table S11 – continued from previous page

| Clade | Method | aBayes | PP | Quartets ($q_1/q_2/q_3$) | EN | CASTER-site | CASTER-pair |
|---|---|---|---|---|---|---|---|
| 111 | CASTER-site | 0.00 | 0.09 | 0.29/0.40/0.31 | 90 | 56 | 100 |
| 112 | CASTER-site | 0.00 | 0.00 | 0.26/0.54/0.19 | 94 | 50 | 100 |
| 113 | CASTER-site | 0.00 | 0.02 | 0.27/0.45/0.28 | 88 | 86 | 62 |
| | CASTER-pair | 0.00 | 0.02 | 0.27/0.28/0.45 | 88 | 86 | 62 |
| 114 | CASTER-site | 1.00 | 0.10 | 0.27/0.38/0.35 | 95 | 84 | 5 |
| 115 | CASTER-site | 0.00 | 0.00 | 0.07/0.80/0.12 | 30 | 70 | 100 |
| | CASTER-pair | 1.00 | 1.00 | 0.68/0.16/0.17 | 81 | 100 | 100 |
| 116 | CASTER-site | 0.00 | 0.10 | 0.29/0.40/0.31 | 94 | 64 | 100 |
| 117 | CASTER-site | 0.00 | 0.04 | 0.25/0.44/0.31 | 65 | 64 | 100 |
| | CASTER-pair | 0.00 | 0.04 | 0.25/0.31/0.44 | 65 | 64 | 100 |
| 118 | CASTER-site | 1.00 | 1.00 | 0.71/0.14/0.15 | 32 | 79 | 41 |
| 119 | CASTER-site | 0.00 | 0.01 | 0.28/0.25/0.47 | 89 | 39 | 5 |
| 120 | CASTER-site | 0.00 | 0.07 | 0.28/0.42/0.29 | 81 | 50 | 26 |
| 121 | CASTER-site | 0.00 | 0.13 | 0.30/0.29/0.41 | 69 | 41 | 30 |
| 122 | CASTER-site | 0.53 | 0.96 | 0.45/0.26/0.28 | 77 | 83 | 82 |
| 123 | CASTER-site | 1.00 | 0.14 | 0.28/0.36/0.36 | 88 | 72 | 100 |
| | CASTER-pair | 1.00 | 0.06 | 0.28/0.31/0.41 | 93 | 91 | 100 |
| 124 | CASTER-site | 0.00 | 0.05 | 0.30/0.43/0.27 | 87 | 48 | 9 |
| 125 | CASTER-site | 1.00 | 0.13 | 0.36/0.43/0.20 | 84 | 100 | 55 |
| 126 | CASTER-pair | 0.00 | 0.00 | 0.11/0.72/0.17 | 95 | 32 | 97 |
| 127 | CASTER-pair | 0.00 | 0.02 | 0.21/0.43/0.36 | 86 | 3 | 68 |
| 128 | CASTER-pair | 0.00 | 0.00 | 0.11/0.18/0.72 | 82 | 40 | 65 |
| 129 | CASTER-pair | 0.00 | 0.12 | 0.29/0.39/0.31 | 90 | 22 | 81 |
| 130 | CASTER-pair | 0.00 | 0.86 | 0.42/0.30/0.28 | 85 | 71 | 100 |
| 131 | CASTER-pair | 1.00 | 0.00 | 0.13/0.22/0.65 | 81 | 14 | 90 |
| 132 | CASTER-pair | 0.00 | 1.00 | 0.62/0.15/0.24 | 84 | 94 | 81 |
| 133 | CASTER-pair | 0.00 | 0.53 | 0.38/0.37/0.24 | 79 | 78 | 54 |
| 134 | CASTER-pair | 1.00 | 1.00 | 0.53/0.24/0.23 | 86 | 78 | 100 |
| 135 | CASTER-pair | 1.00 | 0.60 | 0.38/0.33/0.29 | 69 | 76 | 61 |
| 136 | CASTER-pair | 0.00 | 0.65 | 0.38/0.31/0.31 | 92 | 56 | 95 |
| 137 | CASTER-pair | 0.00 | 0.00 | 0.21/0.07/0.71 | 30 | 3 | 82 |
| 138 | CASTER-pair | 0.00 | 0.00 | 0.22/0.70/0.08 | 88 | 7 | 84 |
| 139 | CASTER-pair | 0.00 | 0.00 | 0.25/0.25/0.49 | 86 | 16 | 60 |
| 140 | CASTER-pair | 0.00 | 0.00 | 0.28/0.52/0.20 | 92 | 39 | 66 |
| 141 | CASTER-pair | 0.00 | 0.01 | 0.28/0.26/0.47 | 83 | 82 | 79 |

Continued on next page

Table S11 – continued from previous page

| Clade | Method | aBayes | PP | Quartets ($q_1/q_2/q_3$) | EN | CASTER-site | CASTER-pair |
|---:|:---|:---:|:---:|:---:|:---:|:---:|:---:|
| 142 | CASTER-pair | 0.00 | 0.00 | 0.21/0.52/0.27 | 94 | 91 | 99 |
| 143 | CASTER-pair | 1.00 | 1.00 | 0.52/0.23/0.25 | 89 | 41 | 48 |
| 144 | CASTER-pair | 0.00 | 0.90 | 0.43/0.24/0.33 | 91 | 25 | 95 |
| 145 | CASTER-pair | 0.01 | 0.24 | 0.31/0.33/0.36 | 83 | 58 | 55 |
| 146 | CASTER-pair | 0.00 | 0.30 | 0.33/0.32/0.36 | 73 | 2 | 93 |

| Method | CCI | Sackin | Symmetry Nodes |
|---|---:|---:|---:|
| *Birds (63,036 genes, 63,036,000 sites) – gt het: 0.46, 0.27* | | | |
| Concatenation (Ref) | 0.2245 (7) | 1459 (7) | 66 (2) |
| TREE-QMC | 0.2072 (4) | 1383 (4) | 65 (1) |
| weighted TREE-QMC | 0.1981 (3) | 1341 (3) | 67 (7) |
| ASTRAL-IV | 0.1917 (2) | 1326 (2) | 66 (2) |
| weighted ASTRAL-IV | 0.1791 (1) | 1269 (1) | 66 (2) |
| CASTER-site | 0.2134 (6) | 1421 (6) | 66 (2) |
| CASTER-pair | 0.2082 (5) | 1400 (5) | 66 (2) |
| *Fish (1,141 genes, 345,179 sites) – gt het: 0.72, 0.54* | | | |
| Concatenation (Ref) | 0.1861 (7) | 1335 (7) | 68 (2) |
| TREE-QMC | 0.1530 (3) | 1188 (3) | 68 (2) |
| weighted TREE-QMC | 0.1622 (5) | 1227 (5) | 69 (7) |
| ASTRAL-IV | 0.1431 (2) | 1142 (2) | 68 (2) |
| weighted ASTRAL-IV | 0.1391 (1) | 1127 (1) | 68 (2) |
| CASTER-site | 0.1593 (4) | 1223 (4) | 67 (1) |
| CASTER-pair | 0.1785 (6) | 1312 (6) | 68 (2) |
| *Plants (410 genes, 311,148 sites) – gt het: 0.32, 0.20* | | | |
| Concatenation (Ref) | 0.2482 (6) | 1586 (5) | 67 (3) |
| TREE-QMC | 0.2455 (3) | 1569 (4) | 68 (4) |
| weighted TREE-QMC | 0.2418 (2) | 1551 (2) | 68 (4) |
| ASTRAL-IV | 0.2457 (4) | 1564 (3) | 68 (4) |
| weighted ASTRAL-IV | 0.2517 (7) | 1593 (7) | 68 (4) |
| CASTER-site | 0.2478 (5) | 1590 (6) | 66 (2) |
| CASTER-pair | 0.2156 (1) | 1438 (1) | 65 (1) |
| *Frogs (95 genes, 88,302 sites) – gt het: 0.32, 0.18* | | | |
| Concatenation (Ref) | 0.2109 (3) | 1453 (3) | 65 (2) |
| TREE-QMC | 0.2156 (5) | 1468 (5) | 65 (2) |
| weighted TREE-QMC | 0.2160 (6) | 1470 (6) | 65 (2) |
| ASTRAL-IV | 0.2134 (4) | 1461 (4) | 63 (1) |
| weighted ASTRAL-IV | 0.2230 (7) | 1504 (7) | 65 (2) |
| CASTER-site | 0.1777 (2) | 1296 (2) | 67 (7) |
| CASTER-pair | 0.1626 (1) | 1241 (1) | 65 (2) |

Table S12: **Tree imbalance of species trees estimated from biological datasets** All three imbalance indices were calculated after rooting the estimated species trees. CCI is the difference between the split at each vertex, summing over all vertices (and then normalizing by the raw score for the caterpillar). Sackin is the sum of the depths of the leaves of $T$. Symmetry Nodes is the number of internal nodes that are not symmetry vertices (i.e., split the leaf set perfectly in half). Numbers in parentheses indicate ranks within each dataset and imbalance index, starting from rank 1 which corresponds to the most balanced tree. Trees with identical index values receive the same rank, and subsequent ranks are skipped accordingly.

| Method | RF | CCI | Sackin | Symmetry Nodes |
| --- | --- | ---: | ---: | ---: |
| *Birds (63,036 genes, 63,036,000 sites) – gt het: 0.46, 0.27* | | | | |
| Concatenation (Ref) | – | 0.2245 | 1459 | 66 |
| TREE-QMC | 0.03 (3) | -7.71% | -5.21% | -1.52% |
| weighted TREE-QMC | 0.06 (6) | -11.76% | -8.09% | +1.52% |
| ASTRAL-IV | 0.06 (6) | -14.61% | -9.12% | – |
| weighted ASTRAL-IV | 0.05 (5) | -20.22% | -13.02% | – |
| CASTER-site | 0.13 (13) | -4.94% | -2.60% | – |
| CASTER-pair | 0.12 (12) | -7.26% | -4.04% | – |
| *Fish (1,141 genes, 345,179 sites) – gt het: 0.73, 0.54* | | | | |
| Concatenation (Ref) | – | 0.1861 | 1335 | 68 |
| TREE-QMC | 0.06 (6) | -17.79% | -11.01% | – |
| weighted TREE-QMC | 0.06 (6) | -12.84% | -8.09% | +1.47% |
| ASTRAL-IV | 0.08 (8) | -23.11% | -14.46% | – |
| weighted ASTRAL-IV | 0.11 (11) | -25.26% | -15.58% | – |
| CASTER-site | 0.14 (14) | -14.40% | -8.39% | -1.47% |
| CASTER-pair | 0.19 (18) | -4.08% | -1.72% | – |
| *Plants (410 genes, 311,148 sites) – gt het: 0.32, 0.20* | | | | |
| Concatenation (Ref) | – | 0.2482 | 1586 | 67 |
| TREE-QMC | 0.05 (5) | -1.09% | -1.07% | +1.49% |
| weighted TREE-QMC | 0.04 (4) | -2.58% | -2.21% | +1.49% |
| ASTRAL-IV | 0.06 (6) | -1.01% | -1.39% | +1.49% |
| weighted ASTRAL-IV | 0.06 (6) | +1.41% | +0.44% | +1.49% |
| CASTER-site | 0.25 (24) | -0.16% | +0.25% | -1.49% |
| CASTER-pair | 0.20 (19) | -13.13% | -9.33% | -2.99% |
| *Frogs (95 genes, 88,302 sites) – gt het: 0.32, 0.18* | | | | |
| Concatenation (Ref) | – | 0.2109 | 1453 | 65 |
| TREE-QMC | 0.07 (7) | +2.23% | +1.03% | – |
| weighted TREE-QMC | 0.05 (5) | +2.42% | +1.17% | – |
| ASTRAL-IV | 0.09 (9) | +1.19% | +0.55% | -3.08% |
| weighted ASTRAL-IV | 0.07 (7) | +5.74% | +3.51% | – |
| CASTER-site | 0.22 (21) | -15.74% | -10.81% | +3.08% |
| CASTER-pair | 0.30 (29) | -22.90% | -14.59% | – |

Table S13: **Comparison of species trees estimated from biological datasets to concatenation reference.** The first line of each dataset gives the imbalance indices for the concatenation reference tree. The next lines give the difference between estimated species trees and the concatenation tree. The second column is the normalized RF distance; the value in parentheses is the number of branches in the estimated tree missing from the concatenation reference tree. The remaining columns are the percent difference in each of the three shape indices between the estimated tree relative to the concatenation tree. Positive values indicate the estimated tree is more imbalanced than the concatenation reference trees; negative values indicate the estimated tree is more balanced.

### References

[1] Maria Anisimova, Manuel Gil, Jean-François Dufayard, Christophe Dessimoz, and Olivier Gascuel. Survey of Branch Support Methods Demonstrates Accuracy, Power, and Robustness of Fast Likelihood-based Approximation Schemes. *Systematic Biology*, 60(5):685–699, 05 2011.

[2] D. Colless. Review of phylogenetics: the theory and practice of phylogenetic systematics. *Systematic Zoology*, 31:100–104, 1982.

[3] Yan-Jie Feng, David C. Blackburn, Dan Liang, David M. Hillis, David B. Wake, David C. Cannatella, and Peng Zhang. Phylogenomics reveals rapid, simultaneous diversification of three major clades of Gondwanan frogs at the Cretaceous–Paleogene boundary. *Proceedings of the National Academy of Sciences*, 114(29):E5864–E5870, July 2017. Publisher: Proceedings of the National Academy of Sciences.

[4] Mareike Fischer, Lina Herbst, Sophie Kersting, Luise Kühn, and Kristina Wicke. *Tree balance indices - a comprehensive survey*. Springer, Berlin, 2023.

[5] William Fletcher and Ziheng Yang. Indelible: A flexible simulator of biological sequence evolution. *Molecular Biology and Evolution*, 26(8):1879–1888, 05 2009.

[6] Daniel J. Ford. Probabilities on cladograms: introduction to the alpha model, 2005.

[7] Yunheng Han and Erin K. Molloy. Improving quartet graph construction for scalable and accurate species tree estimation from gene trees. *Genome Research*, 33(7):1042–1052, 2023.

[8] Yunheng Han and Erin K Molloy. Improved robustness to gene tree incompleteness, estimation errors, and systematic homology errors with weighted tree-qmc. *Systematic Biology*, page syaf009, 2025.

[9] Sebastian Höhna, Michael J. Landis, Tracy A. Heath, Bastien Boussau, Nicolas Lartillot, Brian R. Moore, John P. Huelsenbeck, and Fredrik Ronquist. Revbayes: Bayesian phylogenetic inference using graphical models and an interactive model-specification language. *Systematic Biology*, 65(4):726–736, 05 2016.

[10] Akito Y. Kawahara, David Plotkin, Marianne Espeland, Karen Meusemann, Emmanuel F. A. Toussaint, Alexander Donath, France Gimnich, Paul B. Frandsen, Andreas Zwick, Mario dos Reis, Jesse R. Barber, Ralph S. Peters, Shanlin Liu, Xin Zhou, Christoph Mayer, Lars Podsiadlowski, Caroline Storer, Jayne E. Yack, Bernhard Misof, and Jesse W. Breinholt. Phylogenomics reveals the evolutionary timing and pattern of butterflies and moths. *Proceedings of the National Academy of Sciences*, 116(45):22657–22663, November 2019. Publisher: Proceedings of the National Academy of Sciences.

[11] Sophie J Kersting, Kristina Wicke, and Mareike Fischer. Tree balance in phylogenetic models. *Philosophical Transactions of the Royal Society B: Biological Sciences*, 380(1919), 2025.

[12] Sophie J. Kersting, Kristina Wicke, and Mareike Fischer. Tree balance in phylogenetic models. *Philosophical Transactions of the Royal Society B: Biological Sciences*, 380(1919):20230303, 2025.

[13] James H. Leebens-Mack, Michael S. Barker, Eric J. Carpenter, Michael K. Deyholos, Matthew A. Gitzendanner, Sean W. Graham, Ivo Grosse, Zheng Li, Michael Melkonian, Siavash Mirarab, Martin Porsch, Marcel Quint, Stefan A. Rensing, Douglas E. Soltis, Pamela S. Soltis, Dennis W. Stevenson, Kristian K. Ullrich, Norman J. Wickett, Lisa DeGironimo, Patrick P. Edger, Ingrid E. Jordon-Thaden, Steve Joya, Tao Liu, Barbara Melkonian, Nicholas W. Miles, Lisa Pokorny, Charlotte Quigley, Philip Thomas, Juan Carlos Villarreal, Megan M. Augustin, Matthew D. Barrett, Regina S. Baucom, David J. Beerling, Ruben Maximilian Benstein, Ed Biffin, Samuel F. Brockington, Dylan O. Burge, Jason N. Burris, Kellie P. Burris, Valérie Burtet-Sarramegna, Ana L. Caicedo, Steven B. Cannon, Zehra Çebi, Ying Chang, Caspar Chater, John M. Cheeseman, Tao Chen, Neil D. Clarke, Harmony Clayton, Sarah Covshoff, Barbara J. Crandall-Stotler, Hugh Cross, Claude W. dePamphilis, Joshua P. Der, Ron Determann, Rowan C. Dickson, Verónica S. Di Stilio, Shona Ellis, Eva Fast, Nicole Feja, Katie J. Field, Dmitry A. Filatov, Patrick M. Finnegan, Sandra K. Floyd, Bruno Fogliani, Nicolás García, Gildas Gâteblé, Grant T.

Godden, Falicia (Qi Yun) Goh, Stephan Greiner, Alex Harkess, James Mike Heaney, Katherine E. Helliwell, Karolina Heyduk, Julian M. Hibberd, Richard G. J. Hodel, Peter M. Hollingsworth, Marc T. J. Johnson, Ricarda Jost, Blake Joyce, Maxim V. Kapralov, Elena Kazamia, Elizabeth A. Kellogg, Marcus A. Koch, Matt Von Konrat, Kálmán Könyves, Toni M. Kutchan, Vivienne Lam, Anders Larsson, Andrew R. Leitch, Roswitha Lentz, Fay-Wei Li, Andrew J. Lowe, Martha Ludwig, Paul S. Manos, Evgeny Mavrodiev, Melissa K. McCormick, Michael McKain, Tracy McLellan, Joel R. McNeal, Richard E. Miller, Matthew N. Nelson, Yanhui Peng, Paula Ralph, Daniel Real, Chance W. Riggins, Markus Ruhsam, Rowan F. Sage, Ann K. Sakai, Moira Scascitella, Edward E. Schilling, Eva-Marie Schlösser, Heike Sederoff, Stein Servick, Emily B. Sessa, A. Jonathan Shaw, Shane W. Shaw, Erin M. Sigel, Cynthia Skema, Alison G. Smith, Ann Smithson, C. Neal Stewart, John R. Stinchcombe, Peter Szövényi, Jennifer A. Tate, Helga Tiebel, Dorset Trapnell, Matthieu Villegente, Chun-Neng Wang, Stephen G. Weller, Michael Wenzel, Stina Weststrand, James H. Westwood, Dennis F. Whigham, Shuangxiu Wu, Adrien S. Wulff, Yu Yang, Dan Zhu, Cuili Zhuang, Jennifer Zuidof, Mark W. Chase, J. Chris Pires, Carl J. Rothfels, Jun Yu, Cui Chen, Li Chen, Shifeng Cheng, Juanjuan Li, Ran Li, Xia Li, Haorong Lu, Yanxiang Ou, Xiao Sun, Xuemei Tan, Jingbo Tang, Zhijian Tian, Feng Wang, Jun Wang, Xiaofeng Wei, Xun Xu, Zhixiang Yan, Fan Yang, Xiaoni Zhong, Feiyu Zhou, Ying Zhu, Yong Zhang, Saravanaraj Ayyampalayam, Todd J. Barkman, Nam-phuong Nguyen, Naim Matasci, David R. Nelson, Erfan Sayyari, Eric K. Wafula, Ramona L. Walls, Tandy Warnow, Hong An, Nils Arrigo, Anthony E. Baniaga, Sally Galuska, Stacy A. Jorgensen, Thomas I. Kidder, Hanghui Kong, Patricia Lu-Irving, Hannah E. Marx, Xinshuai Qi, Chris R. Reardon, Brittany L. Sutherland, George P. Tiley, Shana R. Welles, Rongpei Yu, Shing Zhan, Lydia Gramzow, Günter Theißen, Gane Ka-Shu Wong, and One Thousand Plant Transcriptomes Initiative. One thousand plant transcriptomes and the phylogenomics of green plants. *Nature*, 574(7780):679–685, October 2019. Publisher: Nature Publishing Group.

[14] Diego Mallo, Leonardo De Oliveira Martins, and David Posada. SimPhy: Phylogenomic simulation of gene, locus, and species trees. *Systematic Biology*, 65(2):334–344, 2015.

[15] Bruno F Melo, Brian L Sidlauskas, Thomas J Near, Fabio F Roxo, Ava Ghezelayagh, Luz E Ochoa, Melanie L J Stiassny, Jairo Arroyave, Jonathan Chang, Brant C Faircloth, Daniel J MacGuigan, Richard C Harrington, Ricardo C Benine, Michael D Burns, Kendra Hoekzema, Natalia C Sanches, Javier A Maldonado-Ocampo, Ricardo M C Castro, Fausto Foresti, Michael E Alfaro, and Claudio Oliveira. Accelerated Diversification Explains the Exceptional Species Richness of Tropical Characoid Fishes. *Systematic Biology*, 71(1):78–92, January 2022.

[16] Bui Quang Minh, Heiko A Schmidt, Olga Chernomor, Dominik Schrempf, Michael D Woodhams, Arndt von Haeseler, and Robert Lanfear. IQ-TREE 2: New Models and Efficient Methods for Phylogenetic Inference in the Genomic Era. *Molecular Biology and Evolution*, 37(5):1530–1534, 2020.

[17] Siavash Mirarab and Tandy Warnow. Astral-ii: coalescent-based species tree estimation with many hundreds of taxa and thousands of genes. *Bioinformatics*, 31(12):i44–i52, 2015.

[18] Niema Moshiri. TreeSwift: a massively scalable python tree package. *SoftwareX*, 11:100436, 2020.

[19] Emmanuel Paradis and Klaus Schliep. ape 5.0: an environment for modern phylogenetics and evolutionary analyses in R. *Bioinformatics*, 35:526–528, 2019.

[20] Swati Patel, Rebecca T. Kimball, and Edward L. Braun. Error in phylogenetic estimation for bushes in the tree of life. *Journal of Phylogenetics and Evolutionary Biology*, 1:2:1–2:10, 2013.

[21] D.F. Robinson and L.R. Foulds. Comparison of phylogenetic trees. *Mathematical Biosciences*, 53(1):131–147, 1981.

[22] Klaus Schliep. phangorn: phylogenetic analysis in r. *Bioinformatics*, 27(4):592–593, 2011.

[23] Mark P. Simmons and John Gatesy. Collapsing dubiously resolved gene-tree branches in phylogenomic coalescent analyses. *Molecular Phylogenetics and Evolution*, 158:107092, 2021.

[24] Tanja Stadler, James H. Degnan, and Noah A. Rosenberg. Does gene tree discordance explain the mismatch between macroevolutionary models and empirical patterns of tree shape and branching times? *Systematic Biology*, 65(4):628–639, 07 2016.

[25] Josefin Stiller, Shaohong Feng, Al-Aabid Chowdhury, Iker Rivas-González, David A. Duchêne, Qi Fang, Yuan Deng, Alexey Kozlov, Alexandros Stamatakis, Santiago Claramunt, Jacqueline M. T. Nguyen, Simon Y. W. Ho, Brant C. Faircloth, Julia Haag, Peter Houde, Joel Cracraft, Metin Balaban, Uyen Mai, Guangji Chen, Rongsheng Gao, Chengran Zhou, Yulong Xie, Zijian Huang, Zhen Cao, Zhi Yan, Huw A. Ogilvie, Luay Nakhleh, Bent Lindow, Benoit Morel, Jon Fjeldså, Peter A. Hosner, Rute R. da Fonseca, Bent Petersen, Joseph A. Tobias, Tamás Székely, Jonathan David Kennedy, Andrew Hart Reeve, Andras Liker, Martin Stervander, Agostinho Antunes, Dieter Thomas Tietze, Mads F. Bertelsen, Fumin Lei, Carsten Rahbek, Gary R. Graves, Mikkel H. Schierup, Tandy Warnow, Edward L. Braun, M. Thomas P. Gilbert, Erich D. Jarvis, Siavash Mirarab, and Guojie Zhang. Complexity of avian evolution revealed by family-level genomes. *Nature*, 629(8013):851–860, May 2024. Publisher: Nature Publishing Group.

[26] Chao Zhang and Siavash Mirarab. Weighting by gene tree uncertainty improves accuracy of quartet-based species trees. *Molecular Biology and Evolution*, 39(12):msac215, 10 2022.

[27] Chao Zhang, Rasmus Nielsen, and Siavash Mirarab. Caster: Direct species tree inference from whole-genome alignments. *Science*, 387(6737):eadk9688, 2025.

[28] Chao Zhang, Maryam Rabiee, Erfan Sayyari, and Siavash Mirarab. ASTRAL-III: polynomial time species tree reconstruction from partially resolved gene trees. *BMC Bioinformatics*, 19(6):153, May 2018.
